# Underwater sheet resistance of the polymer/passivation interface: a design metric for silicone-encapsulated neural implants

**DOI:** 10.64898/2026.12.18.775267

**Authors:** Ahmad Shah Idil, Anne Vanhoestenberghe, Nicholas de Neufville Donaldson

## Abstract

**Objective:** Silicone rubber protects implanted electronics despite being permeable to water vapour, an effect attributed to adhesion at the encapsulant–substrate interface, yet this interface has not been measured directly. We characterised its electrical behaviour during prolonged saline exposure.

**Approach:** Aluminium interdigitated comb electrodes were patterned on plasma-deposited silicon oxide, oxynitride or nitride, in direct contact with the encapsulant. Thirteen devices per passivation were air-plasma treated, encapsulated in medical-grade silicone (NuSil MED-6015) and aged without bias in phosphate-buffered saline at 67 °C for one year, with periodic impedance spectroscopy.

**Main results:** No device showed insulation failure (n = 41). The impedance at 10 mHz did not change monotonically: it fell from 9.8 × 10^10^ Ω dry to a minimum of 3.2 × 10^9^ Ω, then rose gradually to 9.9 × 10^9^ Ω after one year. The passivations differed mainly in kinetics: the minimum came earliest on nitride (16 ± 16 days) and latest on oxynitride (95 ± 58 days), but end-of-test impedance did not differ significantly. Equivalent-circuit fits gave an interfacial sheet resistance of about 10^14^ Ω/□ on all three, comparable to a bare oxide or nitride surface in air at 50–60% relative humidity.

**Significance:** Because sheet resistance is independent of geometry, it gives the leakage for any conductor layout; for typical bond pads it predicts sub-picoampere leakage at 5 V, supporting operation of integrated circuits under silicone without a hermetic enclosure. The fall and recovery imply at least two processes, most likely slow changes at the silicone–passivation interface. We hypothesise that the silicone behaves as a multi-anchored membrane, covalently tethered to plasma-activated sites on the passivation, possibly through the excess silicon hydride found by nuclear magnetic resonance. A non-monotonic change cannot be described by a single Arrhenius equation, which complicates accelerated life testing of encapsulation.

## 1. Introduction

Most active implantable devices protect their electronics inside hermetically sealed titanium or ceramic enclosures. As neural interfaces move towards smaller, higher-channel-count and wirelessly powered devices placed close to their target tissue, the size of such enclosures, their attenuation of wireless links and the difficulty of making many-channel feedthroughs through them become limiting. Conformal polymer encapsulation of the integrated circuit (IC) itself is an attractive alternative [1, 2], and silicone rubber has the longest clinical record: the Finetech–Brindley sacral anterior root stimulator, whose receiver electronics were protected only by silicone, reported a mean time to failure of about 19.6 years across its first 500 implants [3]. More recently, the wireless floating microelectrode arrays (WFMAs) of the intracortical visual prosthesis (ICVP), whose stimulator ASICs are protected by silicone containing a silane adhesion promoter rather than by a hermetic package [4–6], have been implanted in the visual cortex of blind volunteers since 2022, with the first participant now followed for more than three years [7, 8]. Silicone-encapsulated electronics have also been used in a temporary, wireless, battery-free stimulator for selective vagus nerve stimulation, tested in pigs and in a human participant [9].

Silicones are highly permeable to water vapour, so their success cannot be explained by a moisture barrier hypothesis. White [10] and later Donaldson [11] argued that silicone protects electronics by adhesion, by bonding to hydrophilic sites on the substrate. This prevents liquid water from condensing at the interface and forming conductive films between conductors. Ko and colleagues made a similar case for PDMS coatings, emphasising cleanliness and the absence of voids [12]. More recent work has proposed that water crosses PDMS as isolated molecules or in the vapour phase rather than as liquid [13] and that a clean interface beneath a semi-permeable silicone may even be dried by osmosis [14]. These ideas are widely cited but have rarely been tested by measuring the interface directly.

Predicting the lifetime of encapsulated ICs requires the dominant failure mechanism to be identified and accelerated faithfully [15]. Our group has used an accelerated life-testing apparatus (ALTA) to age silicone-encapsulated test structures in hot saline while recording their impedance spectra [16]. In-house IDCs buried under SiO_x_ or SiO_x_N_y_ passivation remained stable for more than 1.5 years except where SiO_x_ hydrated [17]; foundry CMOS chips coated with PDMS remained functional for one year in vitro and in vivo [18]; and silicone-encapsulated CMOS test chips showed no insulation failures in up to 4.3 years at temperatures up to 87 °C [19]. Elsewhere, interdigitated electrodes encapsulated with amorphous silicon carbide have been tested by electrical accelerated ageing in PBS at 37 °C, in which stepped voltages caused failure within about 25–100 min [20], and CMOS chips sealed with polymers have been soaked in saline at 57 °C, where silicones protected them for the whole 960 h test whereas epoxies failed within about 40 h [21]; impedance spectroscopy of encapsulated comb-type test circuits also has a long history in electronics reliability [22]; and silicone-encapsulated copper interdigitated electrodes on printed circuit boards, with the copper in direct contact with the silicone, have been aged in saline as a quick way to protect pre-clinical prototypes [23]. In our own studies, however, the monitored conductors sat beneath the passivation. Their impedance therefore reports mainly on the passivation, and the spectra changed very little on immersion, which makes them insensitive to whatever happens at the silicone–passivation interface.

Here we invert the structure: aluminium comb electrodes are patterned on top of the passivation so that the conductors sit directly at the silicone–passivation interface (figure 1). Any conductive pathway that forms along the interface between the combs should then appear in the low-frequency impedance. Using this "interfacial IDC" we asked three questions. First, does the interface stay electrically insulating during one year of accelerated ageing in saline? Second, does its behaviour depend on the passivation (SiO_x_, SiO_x_N_y_ or SiN_x_)? Third, can the measured impedance be expressed as an interfacial property, such as a sheet resistance, that designers could use? A companion Note reports a cross-section of the aged interface [24].

**Figure 1.**
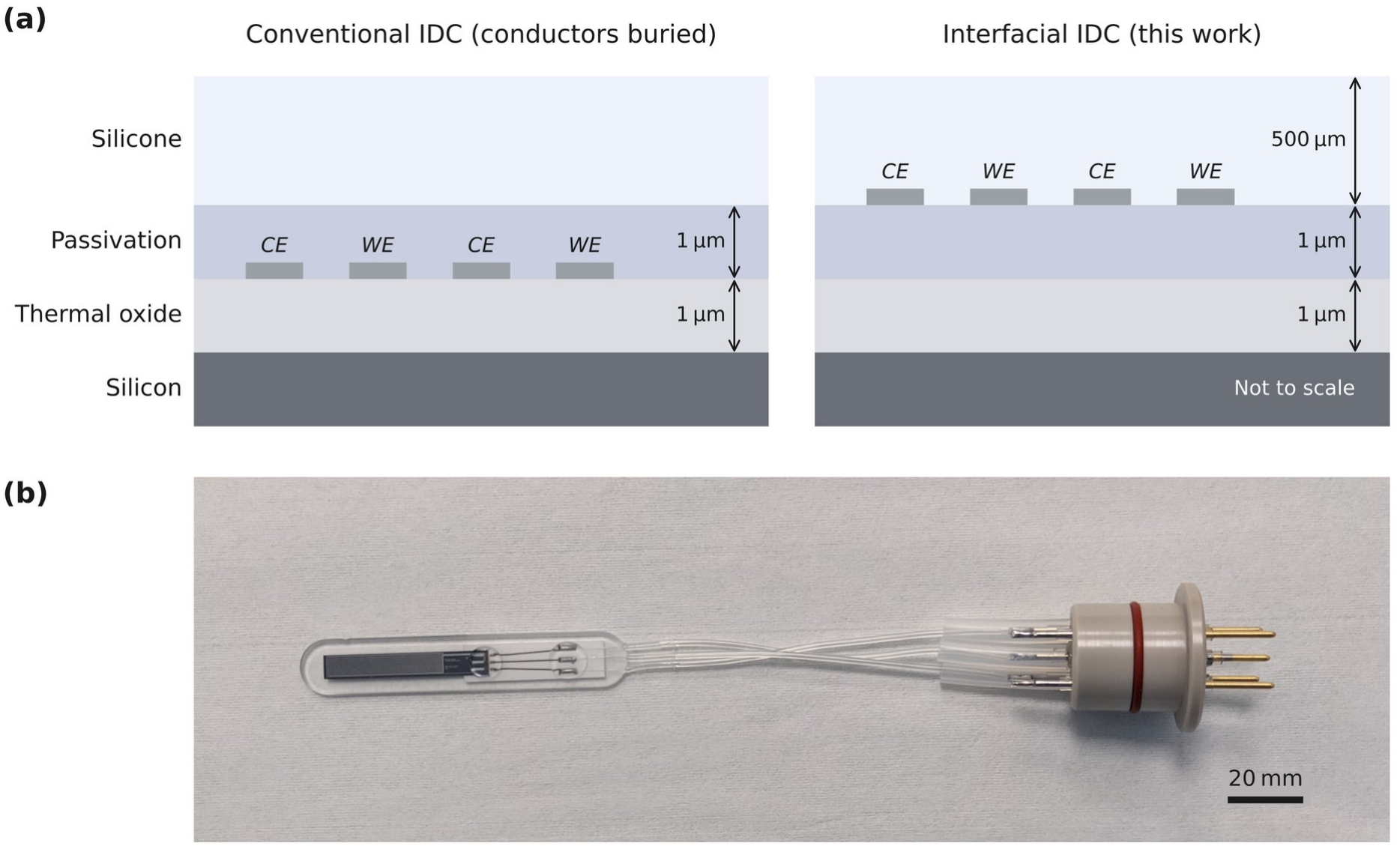
(a) Cross-sections (not to scale) of a conventional IDC with conductors buried beneath the passivation (left), as used in [17], and the interfacial IDC used here (right), in which the aluminium combs sit directly at the silicone–passivation interface. (b) An encapsulated device connected to its PEEK feedthrough bung.

## 2. Methods

### 2.1. Test structures

IDCs were fabricated on 100 mm p-type <100> silicon wafers carrying 1 µm of wet thermal oxide. A 1 µm passivation layer of SiO_x_ (wafers W1–W2), SiO_x_N_y_ (W3–W4) or SiN_x_ (W5–W6) was deposited over the whole wafer by low-frequency (380 kHz) PECVD (STS Multiplex) using the standard recipes of the London Centre for Nanotechnology (table 1). Aluminium combs (nominal thickness 200 nm) were then sputtered (Lesker PVD 75) and patterned by lift-off using an LOR10B/S1818 bilayer. Each 35 × 5 mm die carried two interdigitated combs of 25 fingers (finger width 20 µm, gap 60 µm, overlap length 24.8 mm) and a surrounding guard track. Unlike our previous structures [17], no dielectric was deposited over the metal (figure 1(a)). All aged devices came from one wafer per passivation (W1, W3 and W5); the second wafer of each pair was used for wafer-level characterisation only (Supplementary section S2). Further details of fabrication, assembly and testing are given in [25].

**Table 1.** Passivation deposition and wafer characterisation. Gas flows are for low-frequency (380 kHz) PECVD; SiH_4_ was supplied as 5% in N_2_ (full parameters in tables S1 and S2). Values separated by "/" are for the two wafers of each type. Capacitance is the comb-to-comb value at 10 kHz (mean ± SD, defective dice excluded). Film stress was derived from the wafer bow, measured by stylus profilometry (DektakXT) along a wafer diameter and compared with an uncoated reference wafer from the same batch.

| **Passivation** | **Wafers** | **SiH<sub>4</sub> / N<sub>2</sub>O / NH<sub>3</sub> (sccm)** | **Passivation (nm)** | **Al (nm)** | **Stress (GPa)** | **C (pF)** |
|---|---|---|---|---|---|---|
| SiO<sub>x</sub> (FA) | W1 / W2 | 12 / 1420 / 0 | 1069 / 1060 | 206 / 218 | −0.40 / −0.43 | 150.6 ± 2.7 |
| SiO<sub>x</sub>N<sub>y</sub> (FB) | W3 / W4 | 40 / 300 / 20 | 1075 / 1021 | 223 / 217 | −0.37 / −0.35 | 163.6 ± 4.0 |
| SiN<sub>x</sub> (FC) | W5 / W6 | 40 / 0 / 40 | 1044 / 1043 | 210 / 209 | −0.84 / −0.82 | 188.4 ± 4.0 |

Profilometry gave wafer-mean aluminium thicknesses of 206–223 nm and passivation thicknesses of 1021–1075 nm. All passivation films were compressive, with stresses of −0.40 to −0.43 GPa (SiO_x_), −0.35 to −0.37 GPa (SiO_x_N_y_) and −0.82 to −0.84 GPa (SiN_x_). Comb-to-comb capacitance at 10 kHz was 150.6 ± 2.7 pF (SiO_x_), 163.6 ± 4.0 pF (SiO_x_N_y_) and 188.4 ± 4.0 pF (SiN_x_); dice below 140 pF, which formed a clearly separated low-capacitance tail attributable to patterning defects, were rejected.

### 2.2. Device assembly and encapsulation

Each IDC was bonded with a drop of MED-6015 to a 96% alumina adaptor carrying screen-printed Pt/Au tracks, each forming two bonding pads with the connecting track overglazed with glass. Each IDC pad was connected to the adaptor by two 30 µm gold ball–wedge bonds, with a stitch bond over each wedge for redundancy (Supplementary figure S2). PFA-insulated stainless-steel leads in silicone tubing were stripped, activated with phosphoric acid, and soldered to the adaptor and terminated in a five-pin PEEK feedthrough bung [16], which sealed each test tube so that the PBS ageing environment was maintained while allowing electrical connection to the device. Control devices were assembled identically, including a dummy gold bond on the alumina adaptor, but without an IDC. Photographs of each assembly and encapsulation step, and of the ageing apparatus, are given in Supplementary section S1.

Before encapsulation, assemblies were cleaned ultrasonically in acetone, isopropanol and deionised water (5 min each), rinsed for 15 min in flowing deionised water until the effluent conductivity had fallen to that of the supply, then dipped in isopropanol, blown dry and baked at 150 °C for 10 min. They were then treated in air plasma (Diener Zepto; 40 kHz, 100 W, 1.0 mbar, 10 min) and encapsulated immediately. NuSil MED-6015 (lot 88132; 10:1 by mass) was injected into a PTFE mould giving a nominal 500 µm silicone layer over the IDC, degassed in a vacuum centrifuge (≈70 × g at 50 mbar, three 1 min cycles) [26] and cured at 150 °C for 30 min (figure 1(b); Supplementary figure S3). MED-6015 was chosen for continuity with our earlier ageing studies [17, 19] and because the optogenetic implant that motivated this work required an optically clear encapsulant [27]; the same silicone, applied after air-plasma activation, was specified for that implant’s CMOS brain unit [28]. The supplier classifies it as a restricted grade, for implants of 29 days or less [29]. Its long-term counterpart, MED-6215, has the same listed cure system, mix ratio, cure schedule, viscosity and mechanical properties [30], and the supplier has confirmed that “MED-6015 and MED-6215 share the same formulary components but differ in the testing conducted and regulatory support available for each material” (NuSil Regulatory Affairs, private communication, 2026). We therefore expect the interfacial behaviour reported here to carry over to MED-6215, but we have not tested it.

### 2.3. Accelerated ageing and impedance measurement

Each batch comprised 13 IDCs on one type of passivation (FA, SiO_x_; FB, SiO_x_N_y_; FC, SiN_x_) and one control. Before immersion, every device was checked dry by electrochemical impedance spectroscopy (EIS), and devices that were not purely capacitive were replaced. Devices were then placed in individual borosilicate tubes containing 50 g of phosphate-buffered saline (PBS), which was referenced to ground through 10 kΩ, and aged at 67 °C in the ALTA [16] (Supplementary figure S4). No bias was applied, so that changes could be attributed to the interface rather than to field-driven corrosion. 67 °C was chosen for continuity with our previous studies [17–19] and because it has reproduced in vivo failure modes of other polymer encapsulants [31]. We planned to maintain PBS concentration with top ups of deionised water by mass, but the bungs were so tight there was no need to do so.

Two-electrode EIS between the combs was recorded from 10 mHz to 100 kHz with a Solartron ModuLab fitted with a femtoammeter [16], using a 50 mV excitation. Measurements were made daily for the first week, weekly for the first month and approximately monthly thereafter, giving 18–20 time points per batch over 365–366 days and 812 spectra in total.

### 2.4. Failure criteria and exclusions

Interconnection failure was identified from the high-frequency response, where a working device shows |Z| ≈ 10^6^ Ω at 10 kHz and an open circuit approaches the control. A device was classed as failed if |Z| at 1 Hz–10 kHz exceeded the mean of all non-failed measurements by more than 3.89 standard deviations. Spectra from failed devices, from days on which a row of FB devices showed the same external interference, and from one day on which one FC device (ID226) briefly lost connection, were excluded (table S5). The final data set contained 37 IDCs (FA 13, FB 11, FC 13).

### 2.5. Analysis of the 10 mHz impedance

Because the lowest frequency is the most sensitive to leakage between the combs, the analysis concentrated on |Z| and phase θ at 10 mHz, using all measurements up to day 366. For each IDC we extracted values on day 0 (the first measurement after immersion), at mid-test (day 183–185) and at the end (day 365–366); the global minimum |Z|_min_, the global maximum and the maximum after the minimum (|Z|_post-min max_); the changes between these points; and the days on which events occurred, giving 25 metrics (table S10). Data were excluded as listed in table S5; the three devices without a valid day-0 measurement (one per batch) were omitted from the day-0 metrics only. Because |Z| varied by more than two orders of magnitude between devices and its spread differed between batches, |Z| was analysed as log_10_|Z| and changes in |Z| as differences in log_10_|Z| (that is, as ratios), summarised as geometric means with a multiplicative (×/÷) geometric standard deviation. Phases and times were analysed on linear scales and are given as mean ± SD. Batches were compared by Welch’s one-way ANOVA, which does not assume equal variances, with Games–Howell post hoc comparisons, and by the Kruskal–Wallis test as a distribution-free check. Because 25 related metrics were compared, p values from each test were adjusted by the Benjamini–Hochberg false-discovery-rate procedure (q) [32]. We call a difference robust when q < 0.05 by both tests, and exploratory when only one test reaches q < 0.05. Analyses used Python with SciPy.

For the period after the minimum, a log-linear model log_10_|Z| = β_0_ + β_1_t was fitted to each device from the minimum to day 366, and the slope tested against zero. Slopes are reported as the mean across devices in each batch, together with the equivalent change per 100 days.

### 2.6. Equivalent-circuit model and interfacial sheet resistance

End-of-test spectra were fitted to the circuit in figure 6(c), adapted from Liu et al. [33]. An access resistance R_A_ (6.7 × 10^5^ Ω, set by the ALTA current-limiting resistors [16]) is in series with the device capacitance C_IDC_, fixed for each batch at its dry value (141.1, 158.8 and 168.6 pF for FA, FB and FC; mean of all dry-tested devices, which differs by less than 1% from the mean over the aged devices). In parallel with C_IDC_ is an interfacial conduction path R_channel_ in series with the electrode interface, represented by a constant-phase element (CPE) in parallel with a polarisation resistance R_p_. Figure 6(a, b) shows where these elements sit in the device, and figure 6(d) the spectra the model predicts as R_channel_ falls. The CPE parameters (α = 0.822, b = 2.5 × 10^5^ Ω cm^2^ s^−α^) were measured separately in a cell with two 1 cm^2^ aluminium-foil electrodes 1 cm apart in deionised water (Supplementary section S5), and lie between published values for aluminium [34, 35].

Fitting used complex non-linear least squares with a robust (soft-L1) loss and approximately equal weight per frequency decade (SciPy). R_channel_ was parameterised as ρL/A with ρ fixed at the resistivity of pure water at 67 °C (3.13 MΩ cm) [36], but because the fitted L and A were not physically meaningful (section 3.5), we report only R_channel_ and R_p_. As a check that does not depend on the CPE parameters, R_channel_ was also bounded directly from the 10 mHz impedance. After R_A_ and C_IDC_ are removed, the branch impedance is Z_b_ = R_channel_ + Z_e_; for any capacitive electrode impedance Z_e_, R_channel_ = Re Z_b_ − |Im Z_b_|/tan|θ_e_| lies between 0 and Re Z_b_ (Supplementary section S6).

To express R_channel_ as a geometry-independent interfacial property, we treated the region between the combs as a thin conducting sheet. The 50 inter-finger gaps, each 60 µm long in the direction of current and 24.8 mm wide, act in parallel, so R_sheet_ = R_channel_ × W/L ≈ R_channel_ × 2.07 × 10^4^.

### 2.7. Bulk resistivity of the silicone

To test whether water uptake changes the bulk resistivity of the silicone, five 5 mm thick discs of MED-6015 (cured 150 °C, 15 min) were measured between guarded aluminium electrodes following the geometry of ASTM D257 (effective area 13.2 cm^2^) [37], by EIS from 10 mHz to 100 kHz, first dry and then after 24 h immersion in deionised water at room temperature.

### 2.8. Early hydration at room temperature

The ageing schedule sampled the first days after immersion only daily. To resolve the first hours, two further oxide devices from the same wafer (W1_1.2 and W1_1.3), encapsulated in the same way, were immersed at room temperature, one in deionised water and one in PBS, and measured in a Faraday cage with the same potentiostat in a three-electrode configuration, from 100 kHz to 10 mHz, every 40 min during the first days and intermittently thereafter, for about 3000 h in total. The 10 mHz impedance was fitted with a single exponential, |Z| = *a* exp(−*t*/*τ*) + *c*.

### 2.9. Composition of the silicone

Uncured Part A and Part B of MED-6015 from four deliveries (two of lot 94478, one of lot 98151 and one unrecorded) were dissolved in CDCl_3_ (10 mg in 1 ml) and measured by ^1^H NMR at 700 MHz (Bruker Avance NEO; 30° pulse, 5 s repetition, 8 scans, 298 K). Integrals were converted to molar quantities using 6 H per (CH_3_)_2_SiO unit, 3 H per vinyl group, and 1 H (Si–H) plus 3 H (CH_3_) per CH_3_HSiO unit. The Si–H to vinyl ratio r of the mixed silicone was calculated for the 10:1 mass ratio. With a 30° pulse and 5 s repetition, signals with longitudinal relaxation times up to 5 s are within about 7% of full recovery. A sample of Part A from lot 88132, the lot used for the aged devices, contained Si–H with the same chemical shift and ^29^Si satellites as Part B (the pair of small side peaks from Si–H groups on the 4.7% of silicon atoms that are the ²⁹Si isotope, split by Si–H coupling), indicating cross-contamination during sample preparation, and was not used.

## 3. Results

### 3.1. Failures and controls

Four of the 41 IDCs that entered the bath failed (table S3). Two (one FA, one FC) were open circuit on day 0, after immersion but despite passing the dry check, and were replaced. Two FB devices on the same row showed a step increase in high-frequency impedance to the control level on day 23 that persisted for the rest of the test, consistent with partial loss of a wire-bond connection. In all four, |Z| at 1 Hz–10 kHz exceeded the non-failed mean by at least 6.8 standard deviations (table S4, figure S6). No failure involved a fall in impedance, which is what insulation breakdown at the interface would produce. In the two day-23 failures, the low-frequency impedance continued to evolve in the same way as in working devices.

Control devices had capacitances of 5.2–6.6 pF, close to the apparatus background [16]. Their 10 Hz impedance showed no trend over the year (p = 0.99). At 10 mHz, a pooled regression gave a small but significant upward trend (slope 1.09 × 10^−3^ decades/day, p = 0.04) at an impedance of about 10^12^ Ω, two orders of magnitude above the IDCs.

### 3.2. Overall impedance behaviour

Before immersion, the dry IDCs were almost purely capacitive: |Z|_10 mHz_ was 9.8 × 10^10^ Ω (geometric mean, ×/÷ 1.11; n = 36) and θ_10 mHz_ was −85.9 ± 3.9°. The batch means were 1.07 × 10^11^, 1.00 × 10^11^ and 8.9 × 10^10^ Ω for FA, FB and FC (comb capacitances were respectively: 142, 158 and 169 pF). For the median device, dry |Z| was within 3% of 1/(2πfC), the impedance of the dry comb capacitance C alone. After immersion, the spectra above about 1 Hz were unchanged and remained capacitive throughout the year (figure 2). Below 1 Hz the phase rose towards −25° to −50°, indicating a resistive or constant-phase pathway in parallel with the comb capacitance.

**Figure 2.**
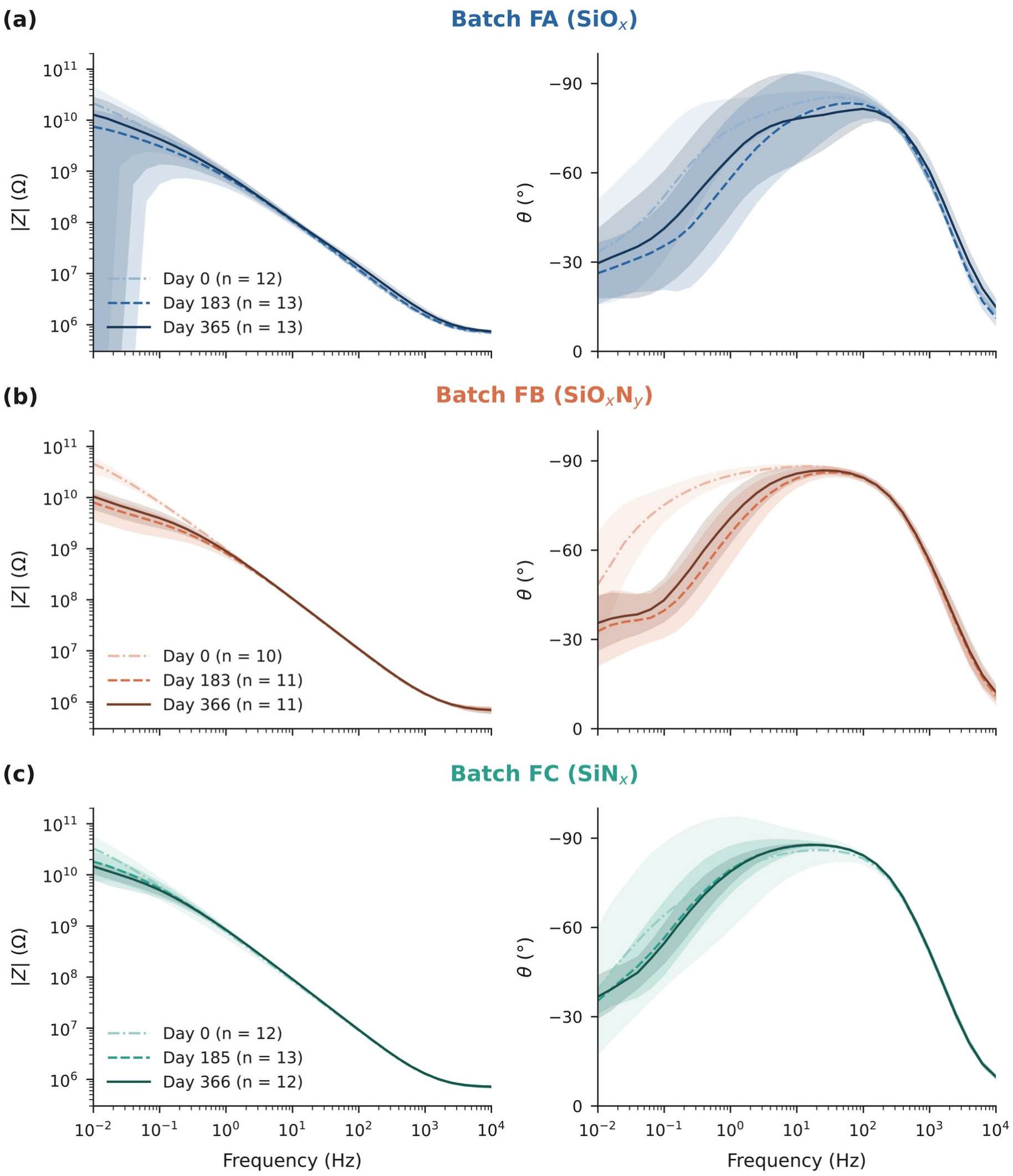
Mean impedance magnitude (left) and phase (right) for (a) FA, (b) FB and (c) FC at the beginning, middle and end of the test, distinguished by line style and by shade (light to dark); n is the number of devices. Shading shows ±1 SD across devices. Above about 1 Hz the spectra are capacitive and unchanged; changes are confined to low frequencies.

At 10 mHz, every device followed the same qualitative trajectory (figure 3): a fall in the 10 mHz impedance over the first days to weeks to a single minimum, followed in most devices by a slow rise. Pooled across the 37 devices, the geometric-mean |Z|_10 mHz_ was 1.9 × 10^10^ Ω (×/÷ 4.0; n = 34) on day 0, 3.2 × 10^9^ Ω (×/÷ 3.1) at the minimum and 9.9 × 10^9^ Ω (×/÷ 2.3) at one year. Every device ended above its minimum, on average by a factor of 3.1. Relative to each device’s own dry value, |Z|_10 mHz_ had fallen by a factor of about 5 on day 0 (ratio 0.18, ×/÷ 4.1; n = 33) and about 30 at the minimum (0.033, ×/÷ 3.2). After one year it was still about a factor of 10 below (0.10, ×/÷ 2.4), and no device recovered to more than 54% of its dry value. For most devices the overall maximum occurred at or near day 0. Devices with a higher day-0 impedance tended to reach their minimum later (Pearson r = 0.46 on log_10_|Z|, Spearman ρ = 0.62; p < 0.01; n = 34).

**Figure 3.**
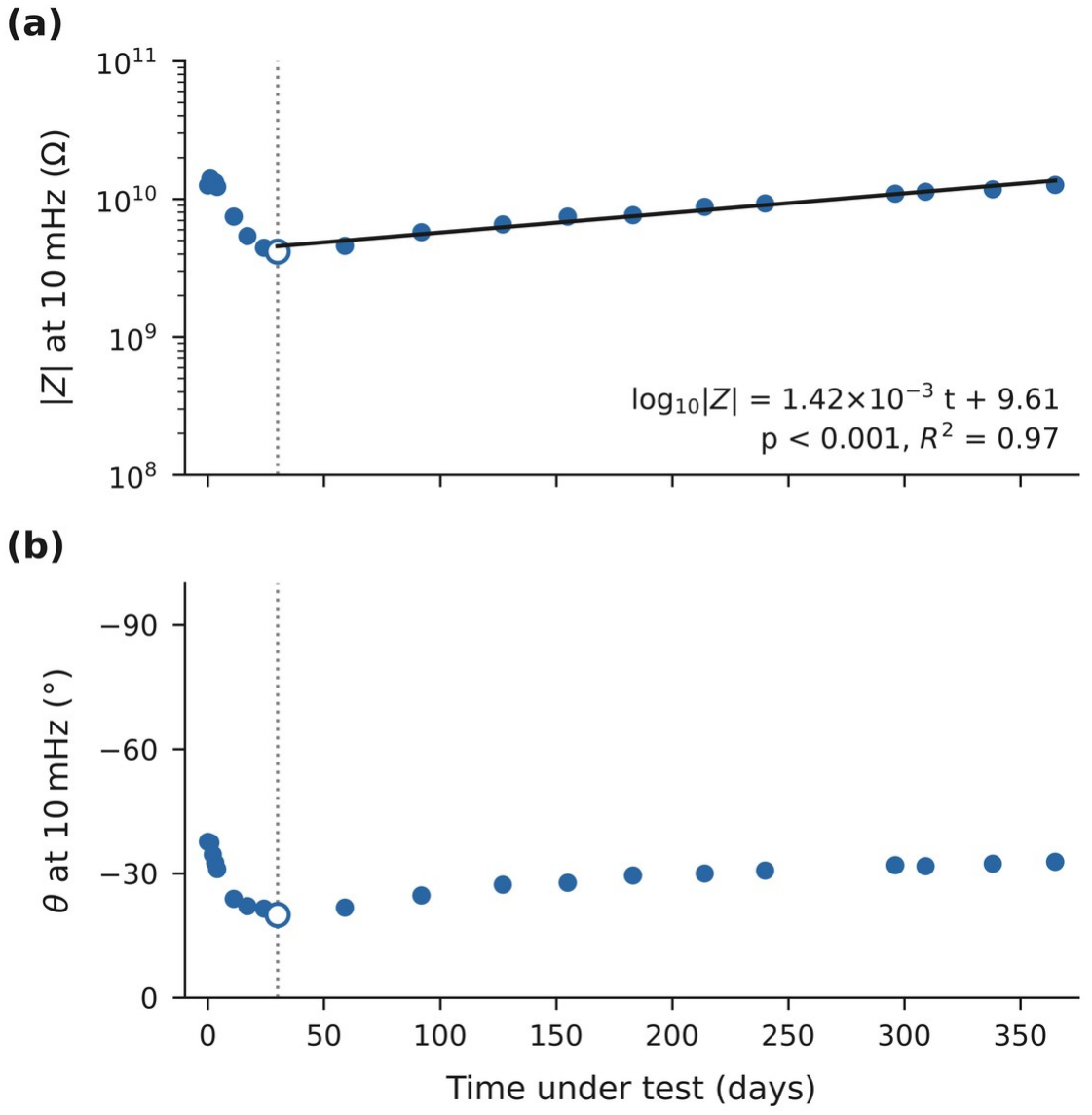
A representative device (ID207, SiO_x_) at 10 mHz. (a) |Z| falls to a minimum on day 30 (open circle; dotted line) and then rises approximately log-linearly (black line) for the rest of the year; (b) phase.

### 3.3. Comparison between passivations

Table 2 and figure 4 summarise the between-batch comparisons; all 25 are listed in table S10. The impedance of the three batches changed in different ways during the year, and the clearest differences were in kinetics. Oxynitride devices reached their minimum latest (FB 95 ± 58 days, compared with 41 ± 33 days for FA and 16 ± 16 days for FC), and nitride devices reached their post-minimum maximum earliest (FC 266 ± 96 days, compared with 365 ± 0 and 361 ± 18 days). For FA and FB the post-minimum maximum fell at or near the last measurement, meaning that |Z| was still rising when the test ended. Over the year as a whole, oxynitride devices lost the most impedance (ratio of end to day-0 |Z| 0.22, against 0.72 for FA and 0.91 for FC). The post-minimum maximum was higher on nitride (2.1 × 10^10^ Ω) than on oxide or oxynitride (7.0 × 10^9^ and 9.6 × 10^9^ Ω), as was the mid-test |Z| (1.5 × 10^10^ Ω, against 4.2 × 10^9^ and 6.8 × 10^9^ Ω). All of these differences were robust in the sense defined in section 2.5 (q ≤ 0.037 by both tests).

**Figure 4.**
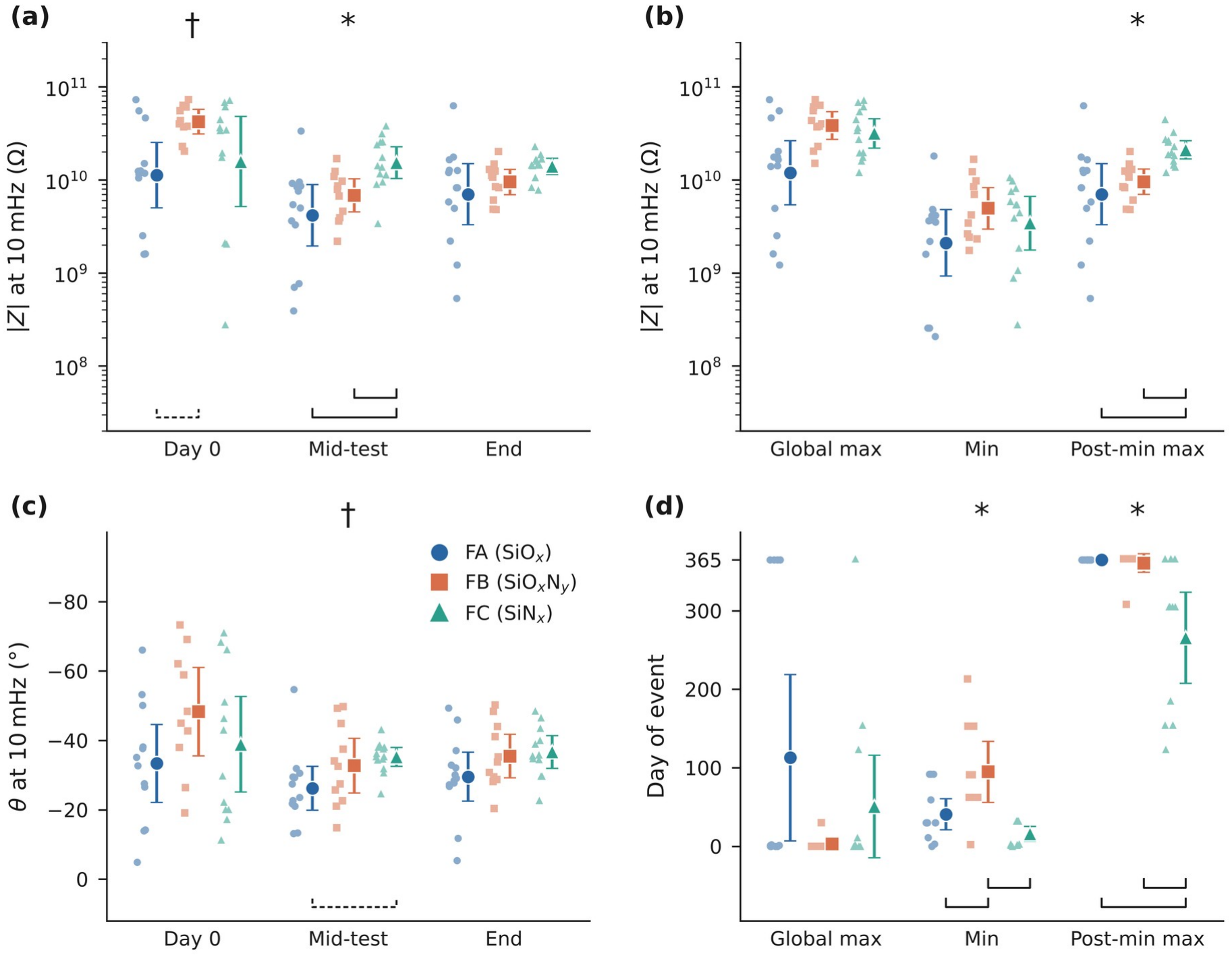
Batch comparisons at 10 mHz. (a) |Z| on day 0, at mid-test and at the end of the test; (b) |Z| at the global maximum, the minimum and the post-minimum maximum; (c) phase on day 0, at mid-test and at the end; (d) day on which each event occurred. Large symbols: geometric mean (a, b) or mean (c, d) with 95% confidence interval; small symbols: individual devices (FA n = 13, FB n = 11, FC n = 13; day 0 n = 12, 10, 12; end of test FC n = 12). * robust difference among the three batches, tested together (q < 0.05 by Welch ANOVA and by Kruskal–Wallis; for the day of the post-minimum maximum, where all FA devices fell on the last day and Welch’s test is undefined, by Kruskal–Wallis alone); † q < 0.05 by one test only. Brackets just above the x-axis mark the pairs of batches that differ (Games–Howell, p < 0.05; solid where both tests gave q < 0.05, dashed where only one did; table 2).

**Table 2.** Between-batch comparison of selected 10 mHz metrics (all 25 in table S10). |Z| values and ratios are geometric means with the geometric SD factor; days and phases are mean ± SD. FA n = 13, FB n = 11, FC n = 13; † day 0, n = 12, 10, 12. q values are Benjamini–Hochberg adjusted across all 25 metrics, separately for Welch’s ANOVA (on log_10_|Z| for |Z| metrics) and the Kruskal–Wallis test. Post hoc: Games–Howell, p < 0.05; in brackets where only one test gave q < 0.05. ‡ Significant by only one test when the four low-impedance oxide devices (ID197–199, ID203) are excluded (table S11). § Welch’s test is undefined because all FA devices peaked on the last day; this metric is censored at the end of the test.

| **Metric** | **FA (SiO<sub>x</sub>)** | **FB (SiO<sub>x</sub>N<sub>y</sub>)** | **FC (SiN<sub>x</sub>)** | **q (Welch)** | **q (K–W)** | **Post hoc** |
|---|---|---|---|---|---|---|
| \|Z\| day 0 (Ω)† | 1.1 × 10<sup>10</sup> (×/÷ 3.6) | 4.2 × 10<sup>10</sup> (×/÷ 1.5) | 1.6 × 10<sup>10</sup> (×/÷ 5.8) | 0.023 | 0.086 | (FB > FA) |
| \|Z\| mid-test (Ω) | 4.2 × 10<sup>9</sup> (×/÷ 3.5) | 6.8 × 10<sup>9</sup> (×/÷ 1.9) | 1.5 × 10<sup>10</sup> (×/÷ 1.9) | 0.013 | 0.008 | FC > FA, FB‡ |
| \|Z\| end (Ω) | 7.0 × 10<sup>9</sup> (×/÷ 3.5) | 9.5 × 10<sup>9</sup> (×/÷ 1.6) | 1.4 × 10<sup>10</sup> (×/÷ 1.4) | 0.057 | 0.081 | — |
| \|Z\|<sub>min</sub> (Ω) | 2.1 × 10<sup>9</sup> (×/÷ 3.9) | 5.0 × 10<sup>9</sup> (×/÷ 2.2) | 3.4 × 10<sup>9</sup> (×/÷ 3.0) | 0.25 | 0.27 | — |
| \|Z\|<sub>post-min max</sub> (Ω) | 7.0 × 10<sup>9</sup> (×/÷ 3.5) | 9.6 × 10<sup>9</sup> (×/÷ 1.6) | 2.1 × 10<sup>10</sup> (×/÷ 1.5) | 0.004 | 0.007 | FC > FA, FB |
| Recovery, \|Z\|<sub>end</sub>/\|Z\|<sub>min</sub> | 3.3 (×/÷ 1.5) | 1.9 (×/÷ 1.5) | 4.2 (×/÷ 3.0) | 0.023 | 0.070 | (FA > FB) |
| Net change, \|Z\|<sub>end</sub>/\|Z\|<sub>day 0</sub>† | 0.72 (×/÷ 2.4) | 0.22 (×/÷ 1.6) | 0.91 (×/÷ 5.9) | 0.006 | 0.037 | FA, FC > FB‡ |
| Day of \|Z\|<sub>min</sub> | 41 ± 33 | 95 ± 58 | 16 ± 16 | 0.004 | 0.007 | FB > FA, FC |
| Day of \|Z\|<sub>post-min max</sub> | 365 ± 0 | 361 ± 18 | 266 ± 96 | —§ | 0.007 | FC < FA, FB |
| Days from minimum to post-min max | 324 ± 33 | 266 ± 71 | 250 ± 98 | 0.032 | 0.15 | (none at p < 0.05) |
| θ at mid-test (°) | −26 ± 10 | −33 ± 12 | −35 ± 4 | 0.069 | 0.028 | (FA > FC) |
| θ at any other time point or event | — | — | — | ≥ 0.086 | ≥ 0.17 | — |

The oxide batch was the most heterogeneous (geometric SD ×3.5 at one year, against ×1.6 for FB and ×1.4 for FC). This came mainly from four devices (ID197–199 and ID203) whose 10 mHz |Z| was about an order of magnitude below that of the other nine oxide devices throughout the test (1.6 × 10^9^ against 1.3 × 10^10^ Ω at one year). Unlike all other devices, they lost their capacitive phase at 10 Hz within a day of immersion (−65° to −75°, against −85° to −89°), indicating a more conductive leakage path from the start. Their cleaning records came from two runs, with two devices each, but we could not identify a specific cause. The remaining nine oxide devices were similar to FB and FC at one year. With the four devices excluded as a sensitivity check, the differences in the timing of the minimum and of the post-minimum maximum, and the higher post-minimum maximum on nitride than on oxynitride, remained robust, but the mid-test and net-change differences were significant by only one test (Supplementary section S7), so they should be regarded as tentative.

Four other comparisons reached q < 0.05 by only one of the two tests and are treated as exploratory: a higher day-0 |Z| on oxynitride than on oxide, a smaller rise after the minimum on oxynitride (×1.9, against ×3.3 for FA and ×4.2 for FC), a longer interval from minimum to post-minimum maximum on oxide, and a less negative mid-test phase on oxide than on nitride. |Z| at one year was nominally highest on nitride (geometric means 7.0 × 10^9^, 9.5 × 10^9^ and 1.4 × 10^10^ Ω for FA, FB and FC; Welch p = 0.025, Kruskal–Wallis p = 0.035), but not after correction (q = 0.06 and 0.08). No difference was detected in the minimum or global maximum |Z|, or in phase at the end of the test or at any event. With 11–13 devices per batch, this does not show that the passivations are equivalent at one year, only that any difference was not resolved against the device-to-device variation.

### 3.4. Impedance rise after the minimum

After the minimum, |Z|_10 mHz_ rose approximately linearly on a logarithmic scale (table 3, figure 5). The rise was significant in all 13 FA devices (mean slope equivalent to about +43% per 100 days) and in 10 of 11 FB devices (about +24% per 100 days). In FC the picture was mixed: 6 of 13 devices had a significant slope, and several of the others appeared to reach a plateau above 10^10^ Ω early in the test (Supplementary section S7), giving low R^2^ values despite high absolute impedance.

**Figure 5.**
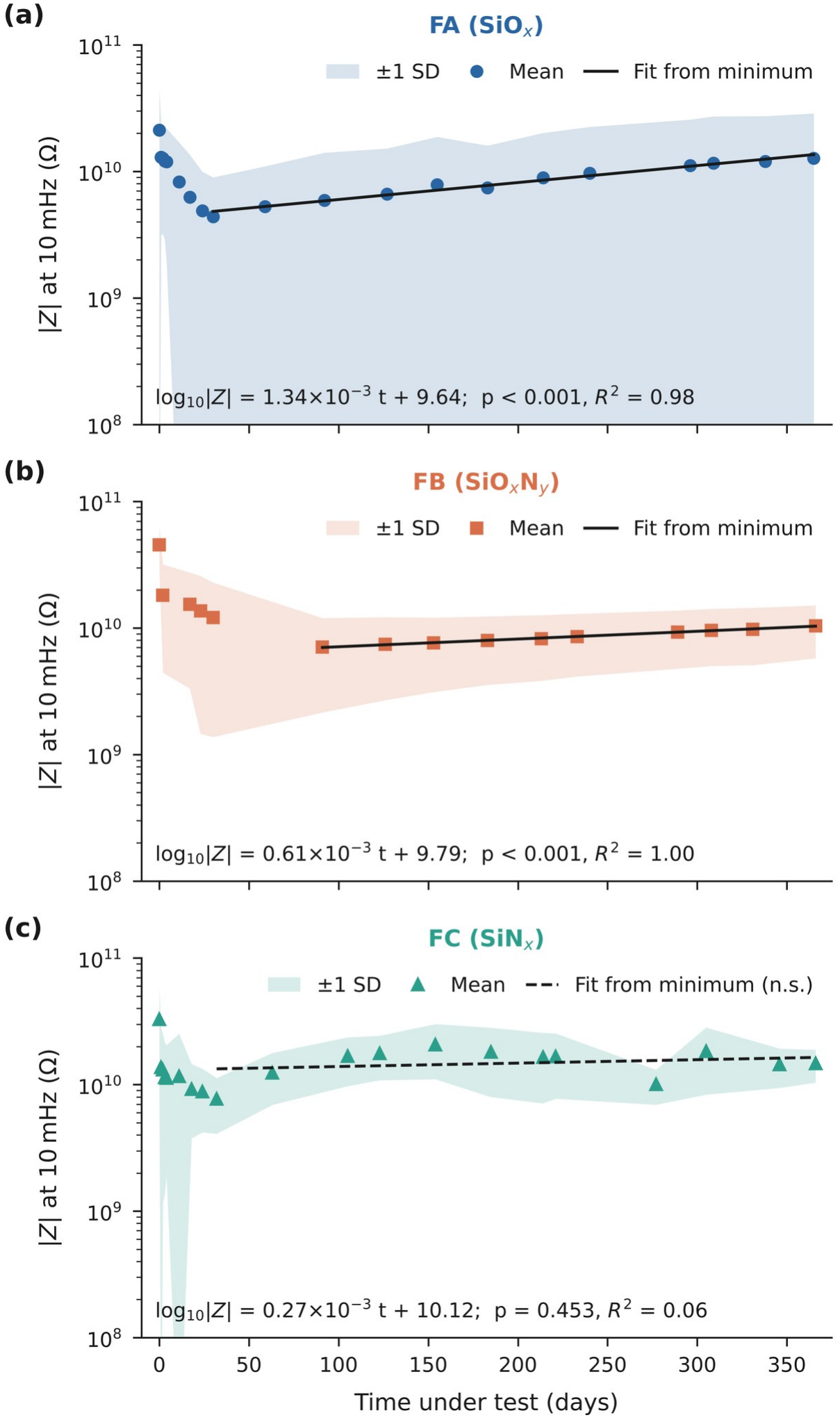
Arithmetic batch-mean |Z| at 10 mHz (points) with ±1 SD (shading; where the mean minus one SD falls below the axis the lower edge of the band is cut off) and a log-linear fit from the minimum of the batch mean onwards (solid where the slope is significant, dashed where it is not). Means use the days on which at least 80% of the batch was measured. The slope is significant for FA and FB but not for the FC batch mean, which plateaus early.

**Table 3.** Log-linear fits of |Z|_10 mHz_ after the minimum, per device (mean ± SD of slopes). Change per 100 days and doubling time are derived from the mean slope; for FC they are shown in brackets because fewer than half of the slopes were significant. Fits run from the minimum to day 366; the two FB devices with interconnect failures are excluded.

| **Batch** | **Slope (decades/day)** | **Significant (p < 0.05)** | **Change per 100 days** | **Doubling time (days)** | **Mean R<sup>2</sup>** |
|---|---|---|---|---|---|
| FA (SiO<sub>x</sub>) | (1.54 ± 0.50) × 10<sup>−3</sup> | 13 / 13 | +43% | ≈ 195 | 0.95 |
| FB (SiO<sub>x</sub>N<sub>y</sub>) | (0.92 ± 0.50) × 10<sup>−3</sup> | 10 / 11 | +24% | ≈ 330 | 0.91 |
| FC (SiN<sub>x</sub>) | (1.09 ± 0.95) × 10<sup>−3</sup> | 6 / 13 | (+28%) | (≈ 280) | 0.30 |

### 3.5. Equivalent-circuit fits and sheet resistance

The model in figure 6(c) described the end-of-test spectra well: the median complex-plane R^2^ was 0.993 (28 of 37 devices ≥ 0.99), with median R^2^ of 0.998 for |Z| and 0.989 for phase (figure 6(e)). The fitted R_channel_ was 14 ± 35 GΩ (FA), 5.4 ± 3.3 GΩ (FB) and 6.4 ± 3.2 GΩ (FC), and R_p_ had a median of 20 GΩ (one fit, ID232, at its upper bound of 10^12^ Ω; Supplementary section S6).

**Figure 6.**
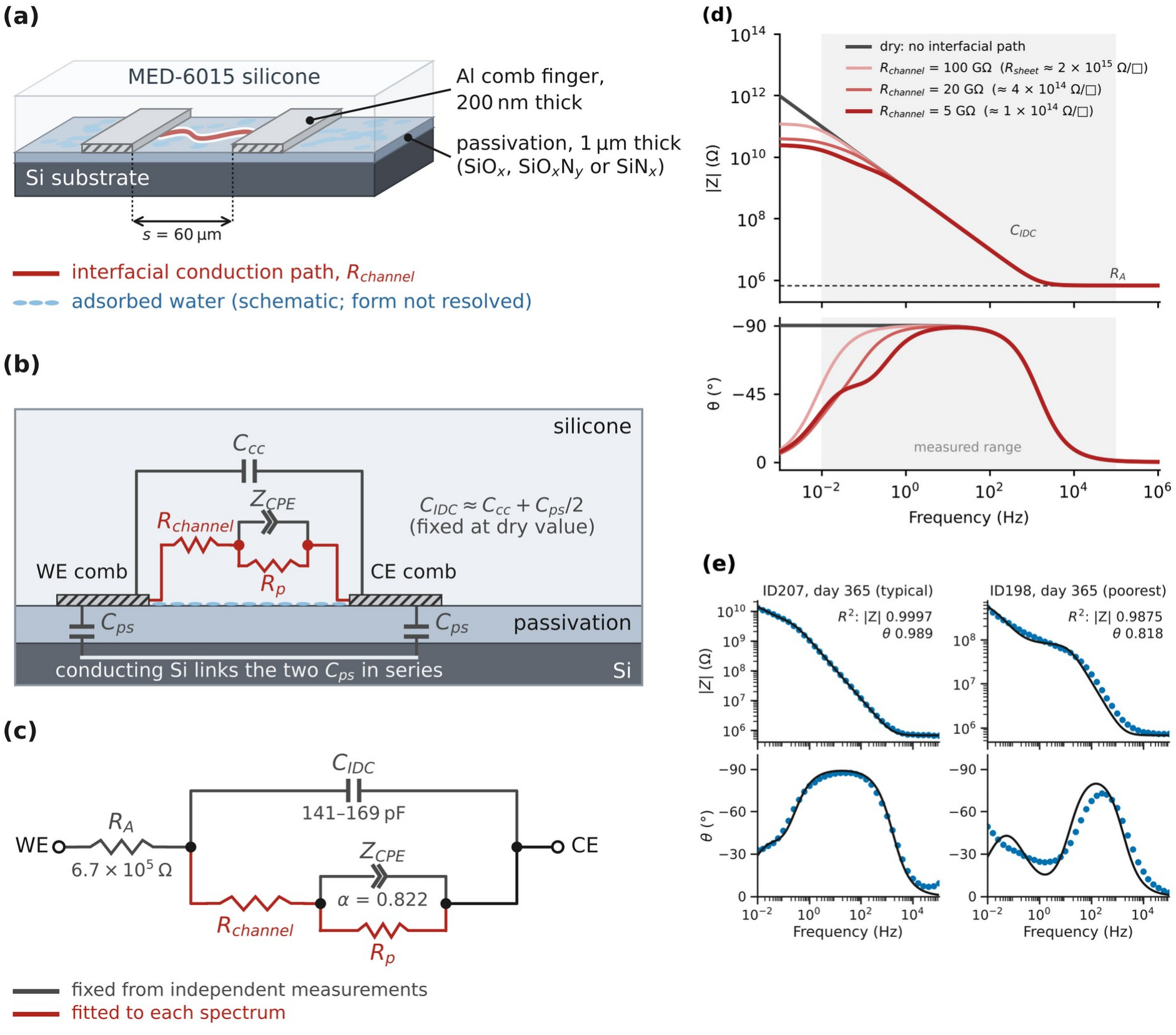
(a) Schematic of the interfacial IDC, showing an interfacial conduction path (R_channel_) between adjacent aluminium fingers at the silicone–passivation interface; the form of the interfacial water is not resolved by these measurements. (b) Cross-section showing where each element of the equivalent circuit sits: comb–comb (C_cc_) and comb–substrate (C_ps_) capacitances, combined as C_IDC_ and fixed at the dry value, and the interfacial path R_channel_ in series with the electrode interface (Z_CPE_ ∥ R_p_). (c) Equivalent circuit (grey, fixed from independent measurements; red, fitted to each spectrum). (d) Spectra calculated from (c) for the dry state and for decreasing R_channel_ (R_A_ = 6.7 × 10^5^ Ω, C_IDC_ = 160 pF, α = 0.822, R_p_ = 20 GΩ), with the corresponding sheet resistance; shading marks the measured range. (e) Measured (points) and fitted (black line) final-day spectra for a typical fit (ID207, oxide; median complex-plane R² of all 37 devices) and for the poorest fit (ID198, one of the four low-impedance oxide devices); R² is given for log|Z| and for phase. The eight poorest fits are shown in figure S14 and the eight best in figure S15. Panels (a) and (d) are adapted from figure 2 of [16], published under a CC BY 3.0 licence.

The geometric parameters behind R_channel_ were not physically meaningful. The fitted path length (median 1.5 mm) was about 25 times the 60 µm comb gap, and the fitted area was about 6% of the total comb sidewall area. A single channel of uniform cross-section is therefore not a realistic description of the conduction path, which is more likely to be tortuous, discontinuous or distributed. We therefore use R_channel_ only as an empirical resistance.

Converted to a sheet resistance (section 2.6), the end-of-test channel resistances were (3.0 ± 7.2) × 10^14^ Ω/□ for FA (median 8.4 × 10^13^), (1.1 ± 0.7) × 10^14^ Ω/□ for FB (median 8.7 × 10^13^) and (1.3 ± 0.7) × 10^14^ Ω/□ for FC (median 1.2 × 10^14^; geometric mean 1.2 × 10^14^, range 5.1 × 10^13^ to 2.8 × 10^14^), with no detectable difference between batches (Welch ANOVA on log_10_R_sheet_, p = 0.52; Kruskal–Wallis, p = 0.53; figure 7). Pooled, the geometric mean was 9.8 × 10^13^ Ω/□ (×/÷ 2.9; range 1.9 × 10^12^ to 2.7 × 10^15^ Ω/□). The circuit-fit R_channel_ was below the model-independent upper bound Re Z_b_ in 33 of 37 devices (median 0.47 of it; the four exceptions are discussed in Supplementary section S6) and about half of the estimate obtained with the electrode phase fixed at its independently measured value of −74° (median ratio 0.57; Supplementary section S6). The upper bound on R_sheet_ had a geometric mean of 1.9 × 10^14^ Ω/□. The circuit-fit values used below are therefore conservative for leakage estimates.

**Figure 7.**
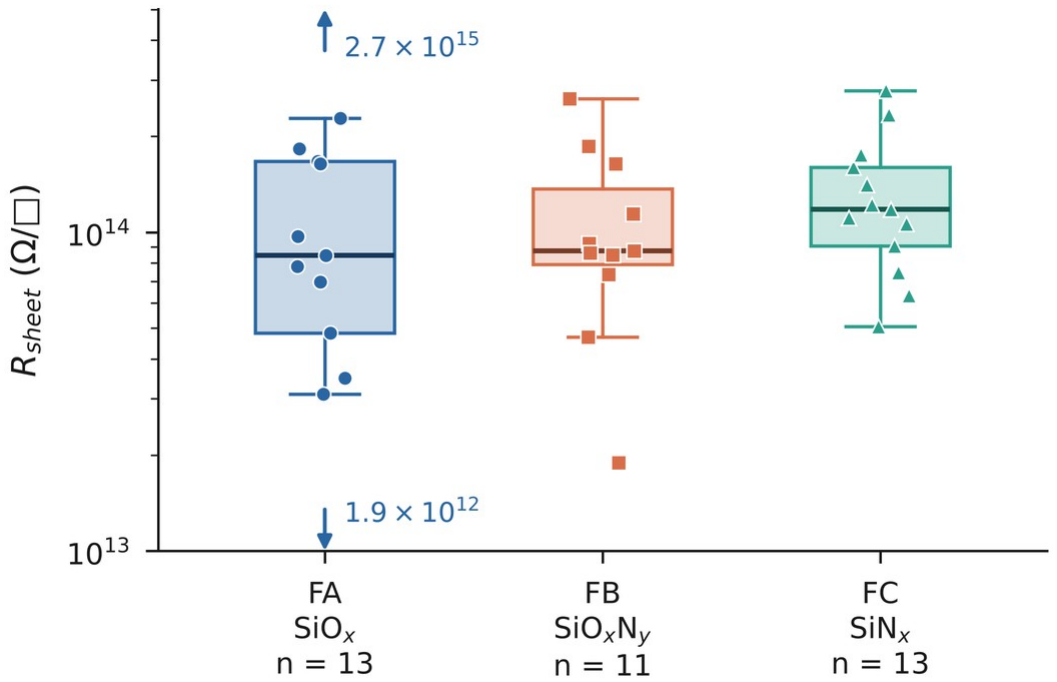
Interfacial sheet resistance at the end of the test, by batch (FA n = 13, FB n = 11, FC n = 13), from the circuit fits in table S9. Boxes show the interquartile range and median, whiskers extend to the most extreme value within 1.5 × IQR, and points are individual devices. Two FA devices lie off the scale and are marked by arrows with their values.

### 3.6. Bulk silicone resistivity

Hydration did not detectably change the bulk impedance of MED-6015. At 10 mHz the guarded disc impedance was (6.7 ± 6.4) × 10^11^ Ω dry and (8.3 ± 3.5) × 10^11^ Ω after 24 h in water (n = 5; p = 0.74, paired t-test; Supplementary section S9). Approximate extrapolation to DC gave volume resistivities of the order of 10^13^ Ω cm in both states, below the supplier’s value of 2.4 × 10^14^ Ω cm, so these numbers should be treated as lower bounds.

### 3.7. Early hydration at room temperature

In both room-temperature devices, |Z|_10 mHz_ fell smoothly from immersion and was well described by a single exponential (R^2^ = 0.998 in deionised water and 0.991 in PBS), with time constants of about 85 h and 145 h and plateaus of 1.3 × 10^10^ Ω and 2.6 × 10^10^ Ω respectively (Supplementary section S8). The plateau was higher in PBS than in deionised water, so the difference between the two devices is more likely to be device-to-device variation than an effect of the medium.

### 3.8. Silicone composition

Part A contained vinyl-functional polydimethylsiloxane, with 2.3–2.5 vinyl groups per 100 siloxane units and no detectable Si–H. Part B contained the crosslinker: 28–31% of its siloxane units carried Si–H (δ 4.68–4.70 ppm; ^29^Si satellites, ^1^J ≈ 240 Hz), with about 0.2 vinyl groups per 100 units (table S15, figure S60). For the 10:1 mixture, r was 1.31 ± 0.03 across the four deliveries (range 1.28–1.34), so the formulation contains about 30% more Si–H than vinyl, within the range typical of hard addition-cure elastomers [38]. In Part A, about a fifth of the vinyl signal came from sharp resonances of a mobile, low-molecular-weight vinylsilane that was also present in Part B, and the rest from broadened resonances of less mobile species (Supplementary section S11).

## 4. Discussion

### 4.1. What the interfacial IDC measures

Placing the conductors on top of the passivation turns the IDC from a life test into a sensor for the interface. Previous structures with buried conductors showed almost no change on immersion [17, 19]. Here, by contrast, every device showed a reproducible fall in low-frequency impedance within days and a slower evolution over months, while the capacitive part of the spectrum stayed unchanged. The bulk silicone impedance did not change on hydration (section 3.6), the controls were two orders of magnitude more resistive than the IDCs, and the interconnect failures had a quite different signature. Together these observations indicate that the low-frequency changes arise at or near the silicone–passivation interface between the combs.

The central finding is that this interface remained highly resistive. After one year in 67 °C saline with metal directly at the interface and only 60 µm between conductors, |Z|_10 mHz_ was still of the order of 10^10^ Ω and no device showed the progressive fall that a growing conductive water film would cause. This agrees with the long-term stability of buried-conductor structures under the same silicone [17–19] and extends it to the more demanding case of unpassivated metal at the interface.

### 4.2. Interpreting the sheet resistance

An interfacial sheet resistance of about 10^14^ Ω/□ is very high. If the conduction path were a continuous film of pure water (3.13 MΩ cm at 67 °C), the equivalent film thickness would be about 0.2 nm, less than the diameter of one water molecule (≈ 0.25 nm). A continuous layer of saline would give a far lower sheet resistance. Elastomers are not perfect ion barriers: in saline, ions slowly enter dielectric elastomers and raise their bulk conductivity [39], so the interface need not be entirely free of ions, but any ionic contribution must be very small. The result is therefore inconsistent with a continuous film of liquid water or saline at the interface. It is consistent with a small amount of adsorbed water in patchy or sub-monolayer form, whose conductivity is known to be well below that of bulk water [40, 41], or with a conduction path that occupies only a small fraction of the interface. The electrical data alone cannot distinguish between these possibilities, and the 0.2 nm figure depends on assuming a uniform film of pure water, so it should not be taken as a physical thickness.

For comparison, unencapsulated aluminium combs on oxidised or nitride surfaces measured by DC methods showed sheet resistances of about 10^14^–10^15^ Ω/□ at 50–60% relative humidity, falling below 10^12^–10^13^ Ω/□ above 80–95% RH [42–44]. The encapsulated interface here, immersed in 67 °C saline for a year, therefore behaved comparably to a bare surface in moderately humid air (50–60% RH). This is remarkable given that the devices were submerged in hot saline. A silicone-coated nitride surface has been reported at about 10^17^ Ω/□ at 80% RH [44], so higher values may be achievable, for example with other silicone formulations or with other surface treatments: different plasma conditions or durations, or plasmas of gases other than the air plasma used here. Differences in measurement method (DC versus low-frequency AC), temperature and humidity, and in the passivation films themselves, including their deposition and surface finish, limit how closely these figures can be compared.

These observations are consistent with the long-standing proposal that silicone protects electronics through substrate adhesion, thus preventing liquid water from condensing at the surface, forming conductive channels, or corroding the substrate itself [10, 11]. They do not show what the bonding is. Plasma-activated oxide and nitride surfaces carry silanol groups that could bond by condensation reactions with the silicone, by analogy with silane coupling agents [45]. The composition of MED-6015 is consistent with this: with about 30% more Si–H than vinyl (section 3.8), Si–H groups should remain after cure, and residual Si–H is one route by which addition-cure silicones bond to hydroxylated surfaces [46]. We did not detect such bonds directly. Hydrogen bonding between the oxygens of the siloxane backbone and surface silanols probably also contributes to adhesion; on silica, PDMS hydrogen-bonds to isolated silanols but not to silanols already hydrogen-bonded to water [47]. Water therefore competes for the same sites and would be expected to displace chains held only by hydrogen bonds [45], so these alone are unlikely to explain an interface that remained highly resistive for a year in saline at 67 °C. We use the term "multi-anchored membrane" as a working description of this picture: a semi-permeable silicone layer tethered to the surface at many points, which admits water molecules but limits the space in which they can accumulate. Testing it would require surface-chemical measurements before and after ageing, and experiments that vary the density of anchoring sites (section 4.8).

### 4.3. Differences between passivations

Our main interest was in the nitride, because silicon nitride, usually over an oxide, is the typical top passivation in CMOS processes [18], so the FC devices are the closest of the three to the surface of a foundry chip under silicone. Oxide and oxynitride were included for comparison with our earlier buried-conductor structures [17]. The passivations differed mainly in kinetics, not detectably in end state. Nitride devices reached their minimum soonest and stabilised early at a high impedance; oxynitride devices reached their minimum latest and lost the most impedance over the year; and oxide devices, the most variable batch, were still rising at one year. Possible contributors include differences in surface hydroxylation after plasma treatment, hydrogen content and film stress (the nitride films were the most compressive) and the tendency of oxide-rich films to hydrate [17, 48]. Because the films were made with laboratory low-frequency recipes rather than foundry processes, and their surface chemistry was not measured, we do not attempt to assign a mechanism.

### 4.4. Why does the impedance rise after the minimum?

The minimum in the low-frequency impedance was a very surprising result of this experiment. Three possible mechanisms were considered for the subsequent rise.

- **Osmotic drying.** If liquid at the interface had a lower osmolality than the PBS, water would diffuse out through the semi-permeable silicone. This was originally proposed by Donaldson and Sayer [14], and Donaldson later measured the osmotic flow of water through a silicone (Dow Corning 3140) [49]. He found a mass-flow coefficient of 1.81 × 10^−10^ g cm (osmol cm^2^ s)^−1^. Taking the osmolality of the solution as 285 mOsm and the membrane thickness as 500 µm, the mass flow of water would be 1.03 × 10^−9^ g cm^−2^ s^−1^, and the time taken to remove a monolayer of water (0.25 nm) would be 24 s. This is at least five orders of magnitude faster than the time to the impedance minima (table 2), so this mechanism seems unlikely.
- **Growth of aluminium oxide.** The combs were unpassivated aluminium, whose oxide thickens in water, adding a resistive layer that would raise the low-frequency impedance. However, the aluminium was the same for all the batches, while the passivation layers were different. As the change in impedance with time was batch-dependent (section 3.3), aluminium oxidation alone cannot explain the behaviour: it may contribute a component common to all three batches, but the differences between them must arise from the passivation and its interface with the silicone.
- **Slow changes at the interface.** Continued bond formation or rearrangement of the silicone at the interface, including hydrolysis and re-condensation of the interfacial siloxane bonds [45, 50], could gradually reduce the area of the interface available for conduction. With osmotic drying excluded, and aluminium oxidation unable to account for the differences between passivations, we consider this the most likely explanation of the rise.

These observations fit the multi-anchored membrane picture introduced in section 4.2, in which the silicone is covalently tethered to the passivation through interfacial siloxane bonds, and which we offer as a proposal rather than a conclusion [25]. In that picture, the fall in impedance reflects water, having crossed the silicone as vapour, occupying the interfacial space between anchoring sites, and the rise reflects that space shrinking as anchoring continues or re-forms; a surface that anchors more densely would reach its minimum sooner and stabilise earlier, as the nitride devices did. section 4.8 sets out how the picture could be tested.

### 4.5. Implications for accelerated life testing

Before seeing these results, we expected that encapsulated devices would inevitably deteriorate with time, and that this would limit the useful life of medical implants that rely on encapsulation to protect their electrical and electronic parts. One reason for this expectation was an experiment by Donaldson [51], in which lap-shear joints between various silicones and various implant materials were stored in water at temperatures from 50 to 100 °C and stressed periodically at a lap-shear stress of about 600 kPa until they failed. For some combinations the time to failure followed Arrhenius’s law, implying that an underlying reaction was occurring that eventually led to failure; an activation energy derived from these data has since been used to extrapolate the life of silicone joints from tests at 100 °C [52]. If the loss of lap-shear strength could be accelerated by higher temperatures, we expected that the performance of the encapsulant as an insulator would also inevitably deteriorate. However, although these results show an immediate deterioration, there is then a recovery, due, presumably, to another reaction. This is valuable because it implies that devices will survive for longer. It is important because it means that accelerated life testing of the encapsulation is more difficult, because two reactions are involved. If the recovery is itself thermally activated, a test at elevated temperature could also overstate it, so that the interface would appear better at 67 °C than it would be at 37 °C. Measuring insulation and adhesion strength on the same encapsulant–substrate pairs, at several temperatures, would show whether adhesion tests can stand in for insulation tests.

### 4.6. Implications for powered ICs under silicone

Being able to power ICs under silicone, or under other polymers, would also enable architectures intermediate between a hermetic can and a fully polymer-encapsulated implant. In an “active lead”, CMOS circuitry can be integrated into the polymer substrate of a lead, or next to the electrodes, while the main electronics stay in a hermetic can. Amplifiers could then sit close to the electrodes, much as Neuropixels probes integrate circuitry along the shank [53]. Other CMOS chiplets integrated into polymer leads could perform functions such as multiplexing, which would also reduce the number of conductors, and hence of feedthroughs, needed through the can, further reducing implant size. Emerging chip-scale methods for joining such chiplets, such as quilt packaging with electroplated copper nodules [54], would place additional unpassivated metal at the encapsulant interface, so the leakage estimate below would apply to them too.

In a silicone-encapsulated chip, most, if not all, of the unpassivated aluminium is at the bond pads, where the passivation is opened and neighbouring pads may sit at different potentials, for example supply and ground. The interfacial sheet resistance gives a first-order estimate of the leakage between such pads: R ≈ R_sheet_ × s/W, where s is the gap between pads and W is the length of their facing edges. Because silicon nitride is the usual CMOS top passivation, the design estimates below use the nitride value, 1.2 × 10^14^ Ω/□ (geometric mean; range 5 × 10^13^ to 2.8 × 10^14^ Ω/□).

For 80 µm pads at 100 µm pitch (s = 20 µm, W = 80 µm, s/W = 0.25), the nitride R_sheet_ gives R ≈ 3 × 10^13^ Ω, so 5 V between the pads would drive a leakage current of about 0.2 pA (0.4 pA for the lowest nitride device). On the weakest interface measured, an oxide device at 1.9 × 10^12^ Ω/□, it would be about 10 pA. Currents of this size are negligible for the power budget and for digital or stimulation circuitry. At the inputs of neural recording amplifiers the concern is less the leakage current, because neighbouring recording pads sit at similar potentials, than the impedance that the interface adds in parallel with the electrodes. Such inputs are often biased through resistances of 10^11^ Ω or more [55], so an interfacial path of order 10^13^ Ω is still about two orders of magnitude above the bias resistance.

Under DC bias the size of the leakage current is not the only concern, because any part of it that is faradaic acts on the positive pad. On aluminium at near-neutral pH, anodic current is more likely to grow oxide than to dissolve the metal. As an upper bound, if all of the 0.2 pA estimated above were anodic, it would consume about 0.5 ng (≈ 30 nm) of aluminium per year over an 80 × 80 µm pad and grow roughly 40 nm of oxide per year. Over several years this is enough oxide to produce visible interference colours, while consuming only a small fraction of a typical ≈ 1 µm pad metallisation. For the lowest nitride device the bound is about 70 nm per year. Not all leakage is faradaic and the reaction need not be uniform, so these figures are illustrative only, but they show why stability under bias, and not only the magnitude of leakage, has to be demonstrated.

The devices in this study were unbiased, so they do not by themselves show that powered operation under silicone is safe. That evidence comes from biased life tests: PDMS-coated foundry ICs operated for one year at 5 V DC [18], and silicone-encapsulated CMOS test chips showed no insulation failures over up to 4.3 years at 5 V DC or ±5 V biphasic and up to 87 °C, with fields of about 10 kV/mm across their comb gaps, although some aluminium bond pads and solder joints showed visible corrosion without any change in insulation impedance [19]. In those chips the three aluminium bond pads (WE, SH and CE) were about 140 µm square at about 0.55 mm pitch, with edge-to-edge gaps of about 0.4 mm. During ageing the floating SH pad sat roughly midway in potential between CE and WE, so each gap between adjacent pads saw about 2.5 V. Because these gaps are wider than the pads, the parallel-edge estimate above does not apply. Treating the pads as electrodes on a resistive sheet (Supplementary figure S61) gives R ≈ (R_sheet_/π) arcosh(D/2r) ≈ 0.6 R_sheet_, where D is the centre-to-centre distance and r the equivalent pad radius; this is about 7 × 10^13^ Ω for the nitride value (3 × 10^13^ Ω for the lowest nitride device). That is about 0.03 pA per gap at 2.5 V (0.08 pA), at a field of about 6 V/mm, within an order of magnitude of the ≈ 0.8 V/mm applied by the 50 mV EIS excitation in this study. Such a path could not have been detected in those chips: their 10 mHz impedance was about 10^11^ Ω, a 10% fall would have required a parallel resistance below about 2 × 10^11^ Ω, and their guarded measurement, with SH at the WE potential, diverts most of the current between pads away from the measured path. The absence of insulation failures over 4.3 years is therefore consistent with the sheet resistance reported here, but does not test it. The estimate also bears on the pad corrosion discussed below: if all of the 0.03 pA were anodic, it would consume only about 2 nm of aluminium per year from a 140 µm pad (about 5 nm per year for the lowest nitride device). Those studies show that biased chips survive; the present study measures the interface on which they depend. The natural next step is to age interfacial IDCs under continuous bias, which would test directly whether the interfacial sheet resistance holds under an applied field and would give pad-spacing rules for powered ICs.

The pad corrosion in the 4.3-year test chips gives a partial test of this reasoning. Corrosion of the aluminium pads increased with temperature, from 47 °C to 87 °C [19]. If anodic leakage between pads were the main cause, the positive pad should corrode preferentially. In the 67 °C DC batch the positive (counter-electrode) pads were indeed the most affected, but the pattern was not consistent: pads also corroded under charge-balanced biphasic bias, the floating shield pad was frequently affected, and at 47 °C the negative pad was slightly more corroded than the positive one [19]. That study attributed the corrosion mainly to galvanic coupling between the gold ball bonds and the aluminium pads, where silicone adheres poorly to gold and a water film can bridge the Au–Al junction [19]; biased aluminium metallisation is known to corrode rapidly once such an electrolyte film forms [15, 56]. Our estimate suggests that anodic leakage across an intact interface could contribute visible oxide on a positive pad over several years, but the pattern in [19] indicates that it was not the dominant mechanism. For powered ICs under silicone, this makes the bond metallurgy, for example gold-bumped pads giving Au–Au bonds as used in the ICVP wireless floating microelectrode arrays [6], a higher priority than pad spacing.

All of these estimates depend on the conditions under which R_sheet_ was measured: one silicone, one surface treatment, 67 °C and no bias. Real bond pads also differ from the test combs, with wire bonds, recessed pad openings and different topography.

The interfacial IDC may also be useful as a process-monitoring structure, since it responds within days of immersion and directly reflects the state of the interface. The four low-impedance oxide devices (section 3.3) were distinguishable from the first day of immersion, which suggests that the structure is sensitive to differences in preparation. Whether its early behaviour predicts long-term performance remains to be shown.

Two further observations are relevant to design. First, all four failures in this study were in the interconnects rather than the encapsulated interface, which agrees with our earlier long-term studies [17, 19]; wire bonds and their protection remain the more immediate reliability risk. Second, at room temperature the initial impedance fall had time constants of about 85–145 h (section 3.7). This is far slower than the time expected for water to diffuse through 0.5 mm of silicone (well under an hour for D ≈ 10^−6^ cm^2^ s^−1^ [57]), which suggests that the early fall is limited by a process at the interface rather than by transport through the bulk. With only two devices this is preliminary, but it is important, because it indicates that the rate of the initial fall reflects the interface itself.

### 4.7. Limitations

- A single silicone was tested (MED-6015, a restricted grade; its long-term counterpart MED-6215 has the same listed properties but was not tested), with a single surface treatment and a single cure schedule.
- Ageing was at one temperature (67 °C) without bias, in PBS only, for one year. Proteins, lipids, reactive oxygen species [58] and mechanical loading were absent.
- Passivation films were deposited with laboratory recipes, not foundry processes, and their surface chemistry before and after ageing was not measured.
- The combs were unpassivated aluminium, so the electrodes themselves may have changed during the test.
- The equivalent-circuit model is not uniquely identifiable: different topologies can fit similar spectra, the CPE parameters were fixed from a separate experiment on aluminium foil and not allowed to vary with time, so the fits cannot show whether oxidation changed the electrode impedance, and the sheet resistance assumes uniform conduction across the inter-comb area.
- Group sizes were 11–13 devices.
- Only one aged device was sectioned [24].

### 4.8. Future work

If the multi-anchored membrane model is correct, the insulation of the interface depends on the density of anchoring sites on the surface and on how much of the silicone remains free to bond to them, and both can be changed in processing. This suggests ways to improve silicone encapsulation, each of which would also test the model.

#### Surface activation

Stronger or longer plasma activation, or denser, more stoichiometric passivation films, should increase the density of surface silanols and hence of anchors. The model predicts an earlier impedance minimum and an earlier plateau, as the nitride devices showed, and a higher sheet resistance.

#### Formulation

A silicone with more Si–H than vinyl, as MED-6015 has (section 3.8), keeps reactive groups available to bond to the surface after the bulk has cured. A larger excess of crosslinker, or an adhesion promoter mixed into the silicone, as in the ICVP arrays [4–6], should increase anchoring further.

#### Cure and post-cure

If the recovery reflects anchoring that continues after immersion, a longer cure or post-cure (for example 5 h rather than 30 min at 150 °C) should complete more of it before implantation, reducing or removing the fall in impedance. If an extended cure has no effect, slow bonding can be discounted as the cause of the recovery, because the alternative mechanisms all require water.

#### Measurement

Surface-chemical measurements before and after ageing could distinguish covalent from hydrogen-bonded anchoring. Ageing interfacial IDCs under bias, and at several temperatures, would show whether the sheet resistance holds under an applied field and how it should be extrapolated to body temperature.

## 5. Conclusions

The silicone–passivation interface remains highly insulating under water. Interfacial IDCs, with aluminium combs in direct contact with MED-6015, showed no insulation failure during one year in saline at 67 °C on SiO_x_, SiO_x_N_y_ and SiN_x_ (n = 41). |Z| at 10 mHz stayed above 10^8^ Ω in every device and ended at about 10^10^ Ω. The interface is described by a single, geometry-independent quantity: its underwater sheet resistance reached about 10^14^ Ω/□. This is comparable to a bare oxide or nitride surface in air at 50–60% relative humidity, inconsistent with a continuous film of liquid water, and predicts sub-picoampere leakage at 5 V for typical bond-pad layouts. Sheet resistance is therefore a direct design metric for ICs encapsulated in silicone. The passivation sets the kinetics, not the end state. Nitride devices reached their impedance minimum earliest and oxide devices latest, and oxynitride devices lost the most impedance over the year. After one year, however, neither impedance nor sheet resistance differed detectably between them. The interface changes through at least two processes. The impedance fell to a minimum within weeks, too slowly to be explained by water transport through the bulk silicone, and then rose for months. That rise is best explained by slow changes at the silicone–passivation interface; neither osmotic drying nor oxidation of the aluminium alone accounts for it. Accelerated life testing of encapsulation must therefore account for non-monotonic behaviour, which no single Arrhenius equation can describe. If the recovery is itself thermally activated, testing at elevated temperature may overstate how well the interface performs at body temperature. Interfacial IDCs provide a direct, quantitative way to measure, compare and optimise encapsulant–substrate interfaces for chip-scale neural implants. Testing them under bias is the next step towards design rules for powered ICs under silicone.

## Data availability statement

The data supporting this study are openly available in the Imperial College London research data repository at https://doi.org/10.82186/ssaph-3v123: the impedance spectra of the aged devices and their dry spectra before immersion, the room-temperature hydration spectra, the aluminium-electrode and bulk-resistivity spectra, the ^1^H NMR spectra and integrals, and the analysis code that reproduces the equivalent-circuit fits and data figures.

## Acknowledgements

A.S.I.’s PhD, from which this work came, was funded by the General Sir John Monash Foundation. This work was also supported in part by the CANDO project (Wellcome Trust 102037/Z/13/Z; EPSRC NS/A000026/1). We thank Dr Callum Lamont, Dr Henry Lancashire, Timea Grego and Tim Perkins for their help over the years, and Dr Abil Aliev (Department of Chemistry, University College London) for help with the NMR measurements.

## Supplementary material

- S1. Fabrication and the ageing apparatus (tables S1–S2, figures S1–S4).
- S2. Devices (table S3, figure S5).
- S3. Failures and exclusions (tables S4–S5, figure S6).
- S4. Control devices (table S6, figures S7–S8).
- S5. Aluminium electrode CPE parameters (table S7, figures S9–S10).
- S6. Equivalent-circuit fits, model-independent bound on R_channel_ and sheet resistance for every device (tables S8–S9, figure S11).
- S7. All 25 batch comparisons, sensitivity to four low-impedance oxide devices, impedance events, per-device post-minimum regressions and worst- and best-fitting spectra (tables S10–S12, figures S12–S15).
- S8. Deep-sampled hydration time-course (table S13, figures S16–S18).
- S9. Bulk resistivity of MED-6015, dry and after immersion (table S14, figures S19–S20).
- S10. Impedance spectra and 10 mHz trajectories of every device (figures S21–S59).
- S11. ^1^H NMR composition of MED-6015 (table S15, figure S60).
- S12. Resistive paths between bond pads (figure S61).

## References

[1] Mariello M, Kim K, Wu K, Lacour S P and Leterrier Y 2022 Recent advances in encapsulation of flexible bioelectronic implants: materials, technologies, and characterization methods Adv. Mater. 34 2201129

[2] Chong H, Majerus S J A, Bogie K M and Zorman C A 2020 Non-hermetic packaging of biomedical microsystems from a materials perspective: a review Med. Devices Sens. 3 e10082

[3] Brindley G S 1995 The first 500 sacral anterior root stimulators: implant failures and their repair Paraplegia 33 5–9

[4] Suh S, Troyk P R and Hu Z 2014 Accelerated-stress reliability evaluation for an encapsulated wireless cortical stimulator Proc. 36th Annu. Int. Conf. IEEE Engineering in Medicine and Biology Society (EMBC) (Chicago, IL) pp 442–5

[5] Troyk P 2014 Preparation for the implantation of an intracortical visual prosthesis in a human: annual report (FY 2014) Tech. Rep. ADA622258 (U.S. Army Medical Research and Materiel Command; Defense Technical Information Center)

[6] Frederick R A, Shih E, Towle V L, Joshi-Imre A, Troyk P R and Cogan S F 2022 Chronic stability of activated iridium oxide film voltage transients from wireless floating microelectrode arrays *Front*. Neurosci. 16 876032

[7] Barry M P et al 2023 Preliminary visual function for the first human with the intracortical visual prosthesis (ICVP) Invest. Ophthalmol. Vis. Sci. 64 2842 (abstract)

[8] Stephan K, Collins J C, Jiang A, Pons C, Troyk P R and Towle V 2026 Assessing the long-term stability of chronic wireless floating microelectrodes in the visual cortex of human participants American Academy of Neurology Annual Meeting (abstract)

[9] Rutkovskis E et al 2026 An implantable wireless battery-free spatially selective vagus nerve stimulator J. Neural Eng. 23 056045

[10] White M L 1969 Encapsulation of integrated circuits Proc. IEEE 57 1610–15

[11] Donaldson P E K 1996 The essential role played by adhesion in the technology of neurological prostheses Int. J. Adhes. Adhes. 16 105–7

[12] Ko W, Wang P and Lachhman S 2015 System integration and packaging Implantable Biomedical Microsystems: Design Principles and Applications ed S Bhunia, S Majerus and M Sawan (Elsevier) pp 113–36

[13] Bian P, Wang Y and McCarthy T J 2021 Rediscovering silicones: the anomalous water permeability of "hydrophobic" PDMS suggests nanostructure and applications in water purification and anti-icing Macromol. Rapid Commun. 42 2000682

[14] Donaldson P E K and Sayer E 1981 Osmotic pumping of non-hermetic neuroprosthetic implants Med. Biol. Eng. Comput. 19 483–5

[15] Vanhoestenberghe A and Donaldson N 2013 Corrosion of silicon integrated circuits and lifetime predictions in implantable electronic devices J. Neural Eng. 10 031002

[16] Donaldson N, Lamont C, Shah Idil A, Mentink M and Perkins T 2018 Apparatus to investigate the insulation impedance and accelerated life-testing of neural interfaces J. Neural Eng. 15 066034

[17] Lamont C et al 2021 Silicone encapsulation of thin-film SiO_x_, SiO_x_N_y_ and SiC for modern electronic medical implants: a comparative long-term ageing study J. Neural Eng. 18 055003

[18] Nanbakhsh K et al 2025 On the longevity and inherent hermeticity of silicon-ICs: evaluation of bare-die and PDMS-coated ICs after accelerated aging and implantation studies Nat. Commun. 16 12

[19] Shah Idil A, Lamont C, Nanbakhsh K, Mazza F, Giagka V, Constandinou T G, Vanhoestenberghe A and Donaldson N de N 2026 On the stability of CMOS ICs with plasma-enhanced silicone encapsulation for active implantable neurotechnology: 4.3 years of accelerated life testing Front. Electron. 7 1788559

[20] Nguyen C K, Geramifard N, Wu Y, Bhatt M, Joshi-Imre A, Negi S and Cogan S F 2025 Electrical characterization and accelerated aging of amorphous silicon carbide implantable encapsulation J. Neural Eng. 22 066040

[21] Dobroliubov O, Kakati A, Stokke B T, Häfliger P and Johannessen E A 2025 CMOS microsensor packaging for use in aqueous media J. Micromech. Microeng. 35 075003

[22] Madani M, Kodnani R and Granata R 1997 Electrochemical impedance spectroscopic study of encapsulated triple tracks test (TTT) circuits IEEE Trans. Reliab. 46 45–51

[23] Ali I, Xue F, Perez Henriquez C, Niederhoffer T, Shah Idil A, Jiang D and Lancashire H T 2024 Initial life test of silicone encapsulated FR4 printed circuit boards for pre-clinical active implants IMAPSource Proc. 2023 (EMPC) 224–7

[24] Shah Idil A et al Interfacial structure of silicone-encapsulated CMOS ICs for implantable neurotechnology (companion Note, submitted to J. Neural Eng.)

[25] Shah Idil A 2025 Multi-anchored membranes: a theory of silicone encapsulation of ICs for implantable neuroprostheses PhD Thesis University College London

[26] Donaldson P E K and Sayer E 1975 A vacuum centrifuge for void-free potting of implantable hybrid microcircuits in silicone Med. Biol. Eng. 13 595–6

[27] Zaaimi B et al 2023 Closed-loop optogenetic control of the dynamics of neural activity in non-human primates Nat. Biomed. Eng. 7 559–75

[28] Martínez N, Ozbek B, Liu Y, Haci D, Feng P, Shah Idil A, Ghoreishizadeh S, Donaldson N, Degenaar P, Jackson A and Constandinou T G 2025 A SoC for an active implantable microsystem for closed-loop optogenetic neuromodulation Proc. 2025 IEEE Int. Symp. on Circuits and Systems (ISCAS) pp 1–5

[29] NuSil Technology 2013 Restricted Healthcare Materials Selection Guide (Carpinteria, CA: NuSil Technology)

[30] NuSil Technology 2013 Unrestricted Healthcare Materials Selection Guide (Carpinteria, CA: NuSil Technology)

[31] Caldwell R, Street M G, Sharma R, Takmakov P, Baker B and Rieth L 2020 Characterization of Parylene-C degradation mechanisms: in vitro reactive accelerated aging model compared to multiyear in vivo implantation Biomaterials 232 119731

[32] Benjamini Y and Hochberg Y 1995 Controlling the false discovery rate: a practical and powerful approach to multiple testing J. R. Stat. Soc. B 57 289–300

[33] Liu X, Demosthenous A and Donaldson N 2008 Platinum electrode noise in the ENG spectrum Med. Biol. Eng. Comput. 46 997–1003

[34] Jorcin J-B, Orazem M E, Pébère N and Tribollet B 2006 CPE analysis by local electrochemical impedance spectroscopy Electrochim. Acta 51 1473–9

[35] Evertsson J et al 2015 The thickness of native oxides on aluminum alloys and single crystals Appl. Surf. Sci. 349 826–32

[36] ASTM D1125-95(1999) Standard test methods for electrical conductivity and resistivity of water (ASTM International)

[37] ASTM D257-14 Standard test methods for DC resistance or conductance of insulating materials (ASTM International)

[38] Mazurek P, Vudayagiri S and Skov A L 2019 How to tailor flexible silicone elastomers with mechanical integrity: a tutorial review Chem. Soc. Rev. 48 1448–64

[39] Le Floch P, Molinari N, Nan K, Zhang S, Kozinsky B, Suo Z and Liu J 2020 Fundamental limits to the electrochemical impedance stability of dielectric elastomers in bioelectronics Nano Lett. 20 224–33

[40] Yan B, Meilink S, Warren G and Wynblatt P 1987 Water adsorption and surface conductivity measurements on alpha-alumina substrates IEEE Trans. Compon. Hybrids Manuf. Technol. 10 247–51

[41] Anderson J and Parks G 1968 Electrical conductivity of silica gel in the presence of adsorbed water J. Phys. Chem. 72 3662–8

[42] Koelmans H 1974 Metallization corrosion in silicon devices by moisture-induced electrolysis 12th Int. Reliability Physics Symp. (IEEE) pp 168–71

[43] Comizzoli R et al 1980 Corrosion of aluminum IC metallization with defective surface passivation layer 18th Int. Reliability Physics Symp. (IEEE) pp 282–92

[44] Sbar N and Kozakiewicz R 1978 New acceleration factors for temperature, humidity, bias testing 16th Int. Reliability Physics Symp. (IEEE) pp 161–78

[45] Plueddemann E P 1991 Nature of adhesion through silane coupling agents Silane Coupling Agents (Boston, MA: Springer) pp 115–52

[46] Suzuki T and Kasuya A 1989 Adhesion of addition-reaction type silicone elastomers J. Adhes. Sci. Technol. 3 463–73

[47] Tada H, Hirata M, Saito Y, Hyodo M and Kawahara H 1991 A study on the interaction of poly(dimethyl siloxane) with the surface of SiO_2_ by photoacoustic Fourier transform infrared spectroscopy J. Jpn. Soc. Colour Mater. 64 74–5

[48] Osenbach J and Knolle W 1992 Behavior of a-SiN:H and a-SiON:H films in condensed water J. Electrochem. Soc. 139 3346

[49] Donaldson P E K 1991 Aspects of silicone rubber as encapsulant for neurological prostheses. Part 1: osmosis Med. Biol. Eng. Comput. 29 34–9

[50] Gent A and Vondráček P 1982 Spontaneous adhesion of silicone rubber J. Appl. Polym. Sci. 27 4357–64

[51] Donaldson P E K 1982 The underwater life of joints between some adherend and adhesive materials useful in neurological prosthesis-making Proc. Int. Conf. on Biomedical Polymers (Durham, July 1982) (Biological Engineering Society/Plastics and Rubber Institute) pp 142–50

[52] Lonys L, Vanhoestenberghe A, Julémont N, Godet S, Delplancke M-P, Mathys P and Nonclercq A 2015 Silicone rubber encapsulation for an endoscopically implantable gastrostimulator Med. Biol. Eng. Comput. 53 319–29

[53] Jun J J et al 2017 Fully integrated silicon probes for high-density recording of neural activity Nature 551 232–6

[54] Bernardoni C, Shah Idil A, Keeble L and Constandinou T G 2025 Chip-scale 3D quilt packaging for modular neural implants Proc. 25th European Microelectronics and Packaging Conf. (EMPC) pp 1–8

[55] Harrison R R and Charles C 2003 A low-power low-noise CMOS amplifier for neural recording applications IEEE J. Solid-State Circuits 38 958–65

[56] Iannuzzi M 1983 Bias humidity performance and failure mechanisms of nonhermetic aluminum SIC’s in an environment contaminated with Cl_2_ IEEE Trans. Compon. Hybrids Manuf. Technol. 6 191–201

[57] Riggs P, Parker S, Braden M and Kalachandra S 1997 Influence of additives on the water uptake of hydrosilanized silicone rubbers Biomaterials 18 721–6

[58] Takmakov P, Ruda K, Phillips K S, Isayeva I S, Krauthamer V and Welle C G 2015 Rapid evaluation of the durability of cortical neural implants using accelerated aging with reactive oxygen species J. Neural Eng. 12 026003

