## Supplementary Data for "Underwater sheet resistance of the polymer/passivation interface: a design metric for silicone-encapsulated neural implants"

Several figures are reproduced from the first author’s doctoral thesis (Shah Idil 2025); their captions say so. Wafer numbers follow the main text (W1–W6), and section, figure and table numbers without an S refer to the main text.

#### Contents


S1. Fabrication and the ageing apparatus
S2. Devices
S3. Failures and exclusions
S4. Control devices
S5. Aluminium electrode CPE parameters
S6. Equivalent-circuit fits, model-independent bound and sheet resistance
S7. Statistics and per-device trajectories
S8. Deep-sampled hydration time-course
S9. Bulk resistivity of MED-6015, dry and after immersion
S10. Impedance spectra and 10 mHz trajectories of every device
S11. $^1H$ NMR composition of MED-6015
S12. Resistive paths between bond pads
References

### S1. Fabrication and the ageing apparatus

#### S1.1. Fabrication parameters

**Table S1.** PECVD deposition parameters (STS Multiplex, London Centre for Nanotechnology recipes). † Nominally zero; the logged flow (17.8 sccm) was within the controller's allowable error.

| Parameter | W1 | W2 | W3 | W4 | W5 | W6 |
| --- | --- | --- | --- | --- | --- | --- |
| Date | 24/11/20 | 24/11/20 | 24/11/20 | 27/11/20 | 27/11/20 | 27/11/20 |
| Recipe | LFSiO | LFSiO | LFSiON | LFSiON | LFSiN | LFSiN |
| 5% $SiH_4$ in $N_2$ (sccm) | 240 | 240 | 800 | 800 | 800 | 800 |
| $NH_3$ (sccm) | 0 | 0 | 20 | 20 | 40 | 40 |
| $N_2O$ (sccm) | 1420 | 1420 | 300 | 300 | 0† | 0† |
| $N_2$ (sccm) | 165 | 165 | 1200 | 1200 | 1200 | 1200 |
| Pressure (mTorr) | 550 | 550 | 550 | 550 | 550 | 550 |
| APC angle (°) | 75.4 | 75.4 | 74.3 | 74.0 | 75.6 | 75.0 |
| LF power (W, 380 kHz) | 60 | 60 | 60 | 60 | 60 | 60 |
| Process temperature (°C) | 300 | 300 | 300 | 298 | 300 | 300 |
| Showerhead temperature (°C) | 250 | 250 | 250 | 250 | 250 | 250 |
| Process time (min) | 11.47 | 11.47 | 14.15 | 14.15 | 21.08 | 21.08 |
| Deposition rate (nm/min) | 93.2 | 92.4 | 76.0 | 71.0 | 49.8 | — |

**Table S2.** Aluminium sputter deposition (Lesker PVD 75, DC, 3 mTorr, target AL4P, ambient substrate temperature). ‡ Second pump-down of 17 min after a failed first attempt.

| Parameter | W1 | W2 | W3 | W4 | W5 | W6 |
| --- | --- | --- | --- | --- | --- | --- |
| Date | 08/12/20 | 09/12/20 | 10/12/20 | 11/12/20 | 14/12/20 | 15/12/20 |
| Pre-deposition vacuum (Torr) | $5.0 \times 10^{-7}$ | $6.7 \times 10^{-7}$ | $7.1 \times 10^{-7}$ | $1.4 \times 10^{-6}$ | $5.0 \times 10^{-6}$‡ | $1.0 \times 10^{-6}$ |
| Argon flow (sccm) | — | 9.70 | 9.63 | 9.57 | 9.76 | 9.86 |
| DC voltage (V) | — | 280 | 280 | 278 | 277 | 274 |
| Power (W) / time (min) | 500 / 20 | 500 / 20 | 500 / 20 | 500 / 20 | 500 / 20 | 500 / 20 |

#### S1.2. Photographs

These photographs illustrate the device assembly, encapsulation and ageing described in sections 2.1–2.3 of the main text. The wafer before dicing is shown in figure S5, and an encapsulated device connected to its feedthrough bung in figure 1(b) of the main text.

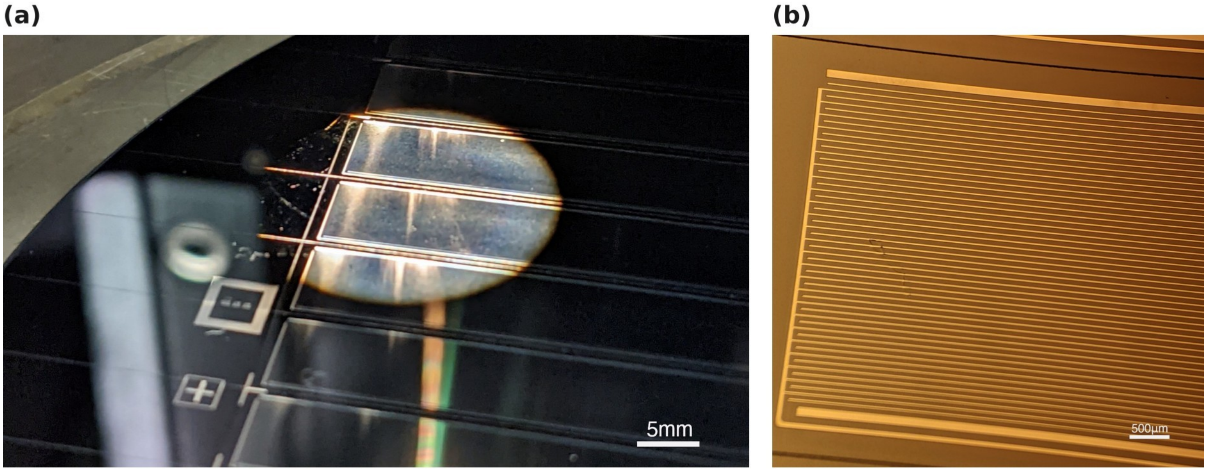


**Figure S1.** Dicing. (a) A streaking pattern seen on one side of some wafers after dicing, during which the unpassivated aluminium was exposed to the cooling water and the blade. (b) The same IDC under the microscope, showing no damage to the metallisation; streaked dice showed no cluster of variation in comb-to-comb capacitance. (Reproduced from Shah Idil 2025, figures 3.1 and 3.2.)

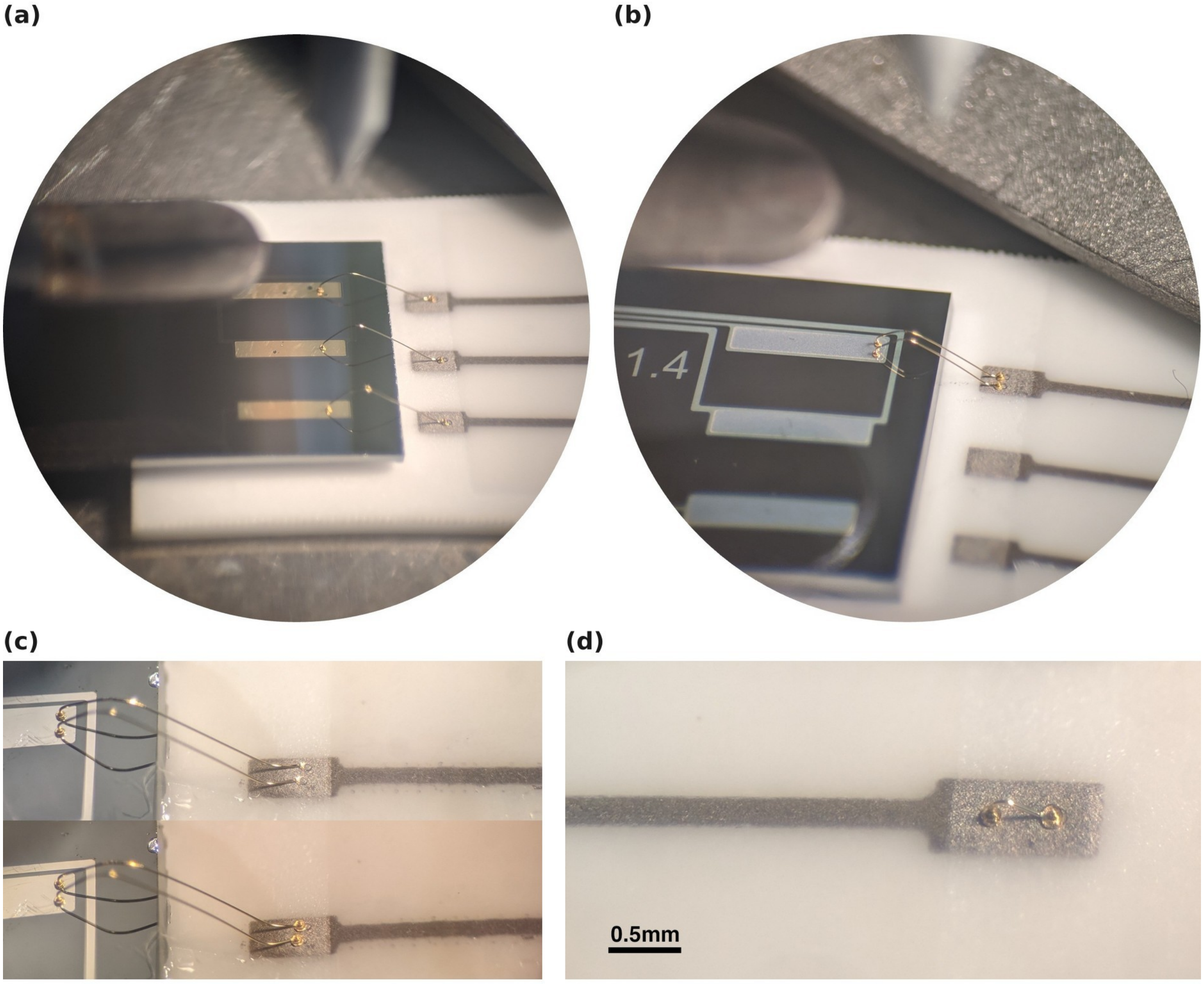


**Figure S2.** Wire bonding. (a) Single ball–wedge bonds from each IDC pad to the alumina adaptor (earlier process). (b) The double bonds used for the devices in this study, giving redundancy at a known failure point. (c) The stitch bond made over each wedge bond on the adaptor's Pt/Au pads. (d) The dummy gold bond on the alumina adaptor of a control device. IDC pads were air-plasma activated before bonding, and ball bonds were made with fixed, low-force parameters (K&S 4524, 30 µm Au wire) to avoid cratering through to the substrate. (Reproduced from Shah Idil 2025, figures 8.1–8.3 and 2.9.)

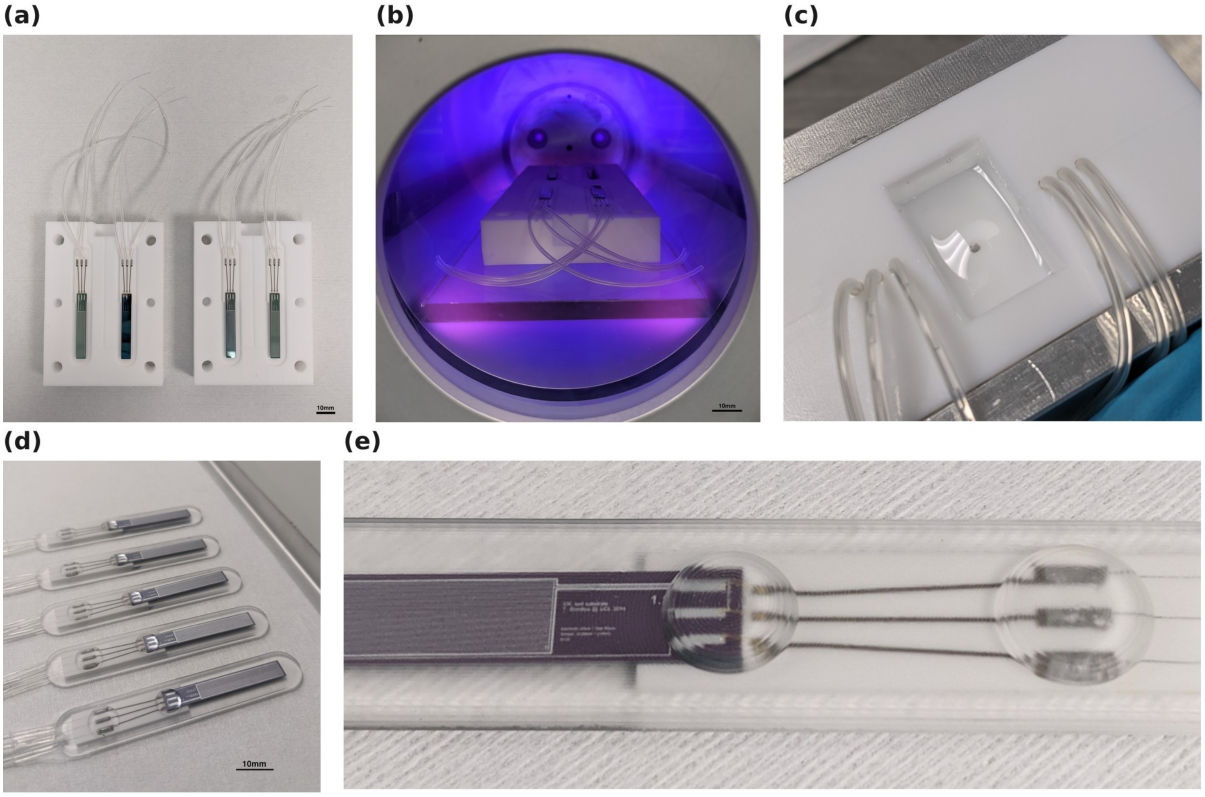


**Figure S3.** Encapsulation. (a) IDC–adaptor assemblies fixed into the PTFE mould before encapsulation, with the silicone lead tubes seated in their slots. (b) The open mould in the air-plasma chamber, immediately before casting. (c) Silicone bulging from the mould riser after curing. (d) Encapsulated devices after removal from the mould. (e) The silicone dome over the wire bonds, formed by a dome-shaped recess in the mould; as the silicone cures and shrinks it retains the bonds mechanically. (Reproduced from Shah Idil 2025, figures A.1, A.2, 8.4, 2.6 and 8.5.)

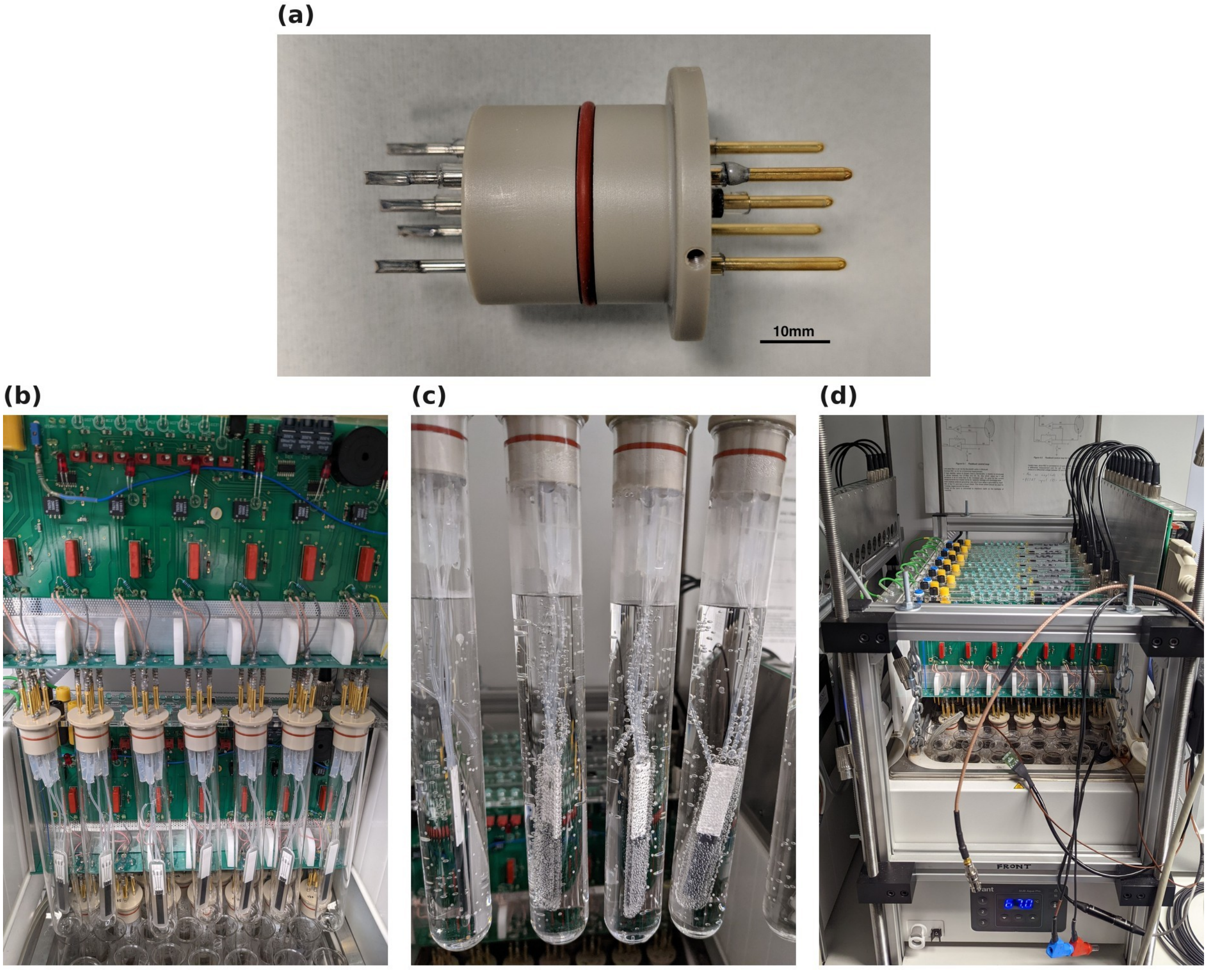


**Figure S4.** Connection and ageing apparatus. (a) The five-pin PEEK feedthrough bung, with gold-plated pins and a concentric collar around the WE pin, connected to the guard (SH) line (Donaldson et al 2018). (b) Devices in the ALTA during dry validation before immersion. (c) Devices in individual test tubes of PBS at 67 °C, temporarily removed for this photograph. (d) The ALTA: an aluminium frame above a water bath, holding the six rows of devices (two per batch) reported here at 67 °C. A shielded coaxial cable connects the impedance analyser to a module board through banana sockets. (Reproduced from Shah Idil 2025, figures A.3, 2.7, 2.8 and 2.10.)

### S2. Devices

All aged devices were taken from one wafer per passivation (W1 for $SiO_x$, W3 for $SiO_xN_y$ and W5 for $SiN_x$); the second wafer of each pair (W2, W4, W6) was used for wafer-level characterisation only. Each wafer carried 26 IDCs in two columns of 13 (figure S5). Dies are labelled by wafer, column and position in the column, so W1_2.3 is the third die in column 2 of W1. Each batch contained 13 IDCs and one control (an identical assembly without an IDC). FA was aged from 19 April 2021 for 365 days, FB from 27 April 2021 for 366 days and FC from 10 May 2021 for 366 days, all at 67 °C in PBS without bias. Every die was measured dry before immersion (FA 18, FB 16 and FC 15 dies, including spares); dies that were not purely capacitive were not aged, and table S3 gives the dry values of the aged devices.

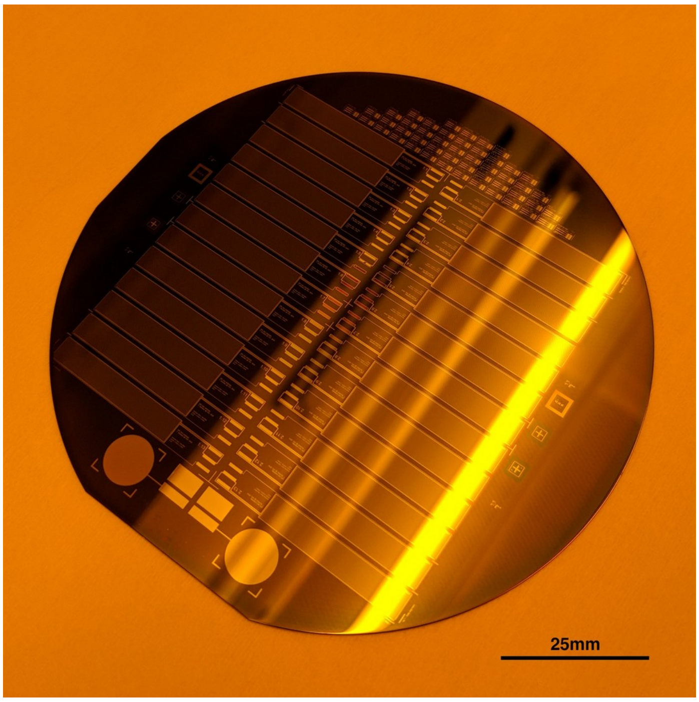


**Figure S5.** An IDC wafer after fabrication and before dicing, showing the 26 comb structures in two columns. Scale bar 25 mm. (Reproduced from Shah Idil 2025, figure 2.4.)

**Table S3.** Device list with dry values measured before immersion ($|Z|$ and $\theta$ at 10 mHz; C from the 1 Hz impedance). "Analysed" devices form the n = 37 data set (FA 13, FB 11, FC 13). † ID200 and ID201 share one dry data file (identical start time and values), so one of the two dry spectra is missing; it is counted once in the dry statistics (n = 36). Controls had no dry measurement.

| ID | Batch | Passivation | Die | Status | Dry $\lvert Z\rvert_{10\ mHz}$ (Ω) | Dry $\theta_{10\ mHz}$ (°) | Dry C (pF) | Notes |
|---|---|---|---|---|---|---|---|---|
| ID197 | FA | $SiO_x$ | W1_2.3 | Analysed | $1.02 \times 10^{11}$ | −80.1 | 144.5 | |
| ID198 | FA | $SiO_x$ | W1_1.4 | Analysed | $1.06 \times 10^{11}$ | −79.2 | 138.3 | |
| ID199 | FA | $SiO_x$ | W1_1.5 | Analysed | $1.07 \times 10^{11}$ | −83.3 | 141.9 | |
| ID200 | FA | $SiO_x$ | W1_1.6 | Analysed | $1.13 \times 10^{11}$† | −88.2† | 140.3† | |
| ID201 | FA | $SiO_x$ | W1_1.7 | Analysed | $1.13 \times 10^{11}$† | −88.2† | 140.3† | |
| ID202 | FA | $SiO_x$ | W1_1.8 | Analysed | $8.99 \times 10^{10}$ | −79.7 | 166.0 | |
| ID203 | FA | $SiO_x$ | W1_2.6 | Analysed | $1.08 \times 10^{11}$ | −84.3 | 140.5 | Replacement on day 1 for W1_1.9 (open circuit on day 0) |
| ID204 | FA | $SiO_x$ | W1_1.10 | Analysed | $1.15 \times 10^{11}$ | −88.9 | 136.7 | |
| ID205 | FA | $SiO_x$ | W1_1.11 | Analysed | $1.11 \times 10^{11}$ | −87.3 | 138.2 | |
| ID206 | FA | $SiO_x$ | W1_1.12 | Analysed | $9.95 \times 10^{10}$ | −81.8 | 142.5 | |
| ID207 | FA | $SiO_x$ | W1_1.13 | Analysed | $1.16 \times 10^{11}$ | −87.9 | 133.7 | |

| ID | Batch | Passivation | Die | Status | Dry $\lvert Z\rvert_{10\ \mathrm{mHz}}$ (Ω) | Dry $\theta_{10\ \mathrm{mHz}}$ (°) | Dry C (pF) | Notes |
|---|---|---|---|---|---|---|---|---|
| ID208 | FA | $SiO_x$ | W1_2.1 | Analysed | $1.07 \times 10^{11}$ | −87.2 | 145.3 | |
| ID209 | FA | $SiO_x$ | W1_2.2 | Analysed | $1.10 \times 10^{11}$ | −87.0 | 142.0 | |
| ID210 | FA | $SiO_x$ | — | Control | — | — | — | |
| ID211 | FB | $SiO_xN_y$ | W3_1.1 | Analysed | $9.65 \times 10^{10}$ | −88.0 | 161.9 | |
| ID212 | FB | $SiO_xN_y$ | W3_1.2 | Analysed | $1.02 \times 10^{11}$ | −90.1 | 156.2 | |
| ID213 | FB | $SiO_xN_y$ | W3_1.3 | Analysed | $1.00 \times 10^{11}$ | −91.4 | 157.7 | |
| ID214 | FB | $SiO_xN_y$ | W3_1.4 | Analysed | $9.94 \times 10^{10}$ | −89.9 | 157.7 | |
| ID215 | FB | $SiO_xN_y$ | W3_1.6 | Analysed | $9.22 \times 10^{10}$ | −85.4 | 164.7 | |
| ID216 | FB | $SiO_xN_y$ | W3_1.7 | Analysed | $1.03 \times 10^{11}$ | −88.7 | 155.8 | |
| ID217 | FB | $SiO_xN_y$ | W3_1.9 | Analysed | $1.05 \times 10^{11}$ | −89.3 | 154.4 | |
| ID218 | FB | $SiO_xN_y$ | W3_2.1 | Analysed | $9.95 \times 10^{10}$ | −89.4 | 156.7 | |
| ID219 | FB | $SiO_xN_y$ | W3_2.2 | Excluded | $8.29 \times 10^{10}$ | −86.9 | 191.8 | Failed day 23 (interconnect); excluded |
| ID220 | FB | $SiO_xN_y$ | W3_2.3 | Excluded | $9.90 \times 10^{10}$ | −85.8 | 156.5 | Failed day 23 (interconnect); excluded |
| ID221 | FB | $SiO_xN_y$ | W3_2.4 | Analysed | $9.88 \times 10^{10}$ | −86.0 | 157.0 | |
| ID222 | FB | $SiO_xN_y$ | W3_2.5 | Analysed | $1.01 \times 10^{11}$ | −86.1 | 153.0 | Day 0 excluded (high access resistance) |
| ID223 | FB | $SiO_xN_y$ | W3_2.8 | Analysed | $1.06 \times 10^{11}$ | −90.4 | 158.6 | |
| ID224 | FB | $SiO_xN_y$ | — | Control | — | — | — | |
| ID225 | FC | $SiN_x$ | W5_1.2 | Analysed | $7.36 \times 10^{10}$ | −77.5 | 176.7 | |
| ID226 | FC | $SiN_x$ | W5_1.5 | Analysed | $9.55 \times 10^{10}$ | −89.7 | 163.1 | |
| ID227 | FC | $SiN_x$ | W5_1.6 | Analysed | $8.96 \times 10^{10}$ | −83.3 | 167.7 | |
| ID228 | FC | $SiN_x$ | W5_1.7 | Analysed | $9.25 \times 10^{10}$ | −88.2 | 161.0 | |
| ID229 | FC | $SiN_x$ | W5_1.11 | Analysed | $8.96 \times 10^{10}$ | −80.7 | 167.7 | |
| ID230 | FC | $SiN_x$ | W5_1.12 | Analysed | $1.02 \times 10^{11}$ | −88.5 | 154.3 | |
| ID231 | FC | $SiN_x$ | W5_1.1 | Analysed | $7.31 \times 10^{10}$ | −76.3 | 178.9 | Replacement on day 2 for W5_1.13 (open circuit on day 0) |
| ID232 | FC | $SiN_x$ | W5_2.1 | Analysed | $8.24 \times 10^{10}$ | −82.6 | 186.5 | |
| ID233 | FC | $SiN_x$ | W5_2.5 | Analysed | $9.43 \times 10^{10}$ | −88.8 | 169.5 | |
| ID234 | FC | $SiN_x$ | W5_2.8 | Analysed | $8.88 \times 10^{10}$ | −84.7 | 170.6 | |
| ID235 | FC | $SiN_x$ | W5_2.9 | Analysed | $9.47 \times 10^{10}$ | −88.5 | 168.2 | |
| ID236 | FC | $SiN_x$ | W5_2.10 | Analysed | $9.76 \times 10^{10}$ | −86.3 | 159.0 | |
| ID237 | FC | $SiN_x$ | W5_2.11 | Analysed | $8.97 \times 10^{10}$ | −86.3 | 171.2 | |
| ID238 | FC | $SiN_x$ | — | Control | — | — | — | |

### S3. Failures and exclusions

#### S3.1. Failures

The spectra were screened for two kinds of failure, each in the part of the spectrum most sensitive to it. Interconnection failures were identified from the high-frequency part, where a connected device shows $|Z| \approx 10^6\ \Omega$ at 10 kHz and a disconnected one approaches the control. Table S4 compares the failed devices on the day of failure with all non-failed measurements. All four exceeded the non-failed mean by at least 6.8 standard deviations at every frequency from 1 Hz to 10 kHz; phase was a less consistent indicator. Figure S6 shows the spectra.

Insulation failure was screened for at the low-frequency end of the spectrum, where conduction along the interface appears first: it would show as a sustained fall of $|Z|$ at 10 mHz towards the access resistance ($\approx 7 \times 10^5\ \Omega$) and a phase approaching 0°. No device showed this signature at any point in the year. The lowest 10 mHz impedance recorded on any analysed device was $2.1 \times 10^8\ \Omega$ (ID198, day 59), more than two orders of magnitude above the access resistance, and every device ended the test above its own minimum. The insulation-failure criterion was therefore never triggered, and all four failures were interconnection failures, none of which involved a fall in impedance.

**Table S4.** Impedance magnitude (Ω) of failed devices on the day of failure, compared with the mean ± SD of all non-failed devices on all days. Numbers in brackets are standard deviations above the non-failed mean. ID203 and ID231 failed on day 0, ID219 and ID220 on day 23.

| Frequency | Non-failed (mean ± SD) | ID203 | ID231 | ID219 | ID220 |
| --- | --- | --- | --- | --- | --- |
| 1 Hz | $7.96 \times 10^8 \pm 2.08 \times 10^8$ | $1.26 \times 10^{10}$ (56.8) | $3.82 \times 10^{10}$ (179.8) | $2.21 \times 10^9$ (6.8) | $4.82 \times 10^9$ (19.3) |
| 10 Hz | $9.75 \times 10^7 \pm 1.56 \times 10^7$ | $2.03 \times 10^9$ (123.9) | $4.18 \times 10^9$ (261.7) | $3.81 \times 10^8$ (18.2) | $1.40 \times 10^9$ (83.5) |
| 100 Hz | $1.03 \times 10^7 \pm 1.29 \times 10^6$ | $2.40 \times 10^8$ (178.1) | $4.38 \times 10^8$ (331.6) | $7.55 \times 10^7$ (50.5) | $2.47 \times 10^8$ (183.5) |
| 1 kHz | $1.39 \times 10^6 \pm 1.18 \times 10^5$ | $3.59 \times 10^7$ (292.5) | $7.41 \times 10^7$ (616.2) | $2.29 \times 10^7$ (182.3) | $3.79 \times 10^7$ (309.4) |
| 10 kHz | $7.14 \times 10^5 \pm 7.39 \times 10^4$ | $1.87 \times 10^7$ (243.4) | $5.12 \times 10^7$ (683.2) | $1.51 \times 10^7$ (194.7) | $1.85 \times 10^7$ (240.7) |

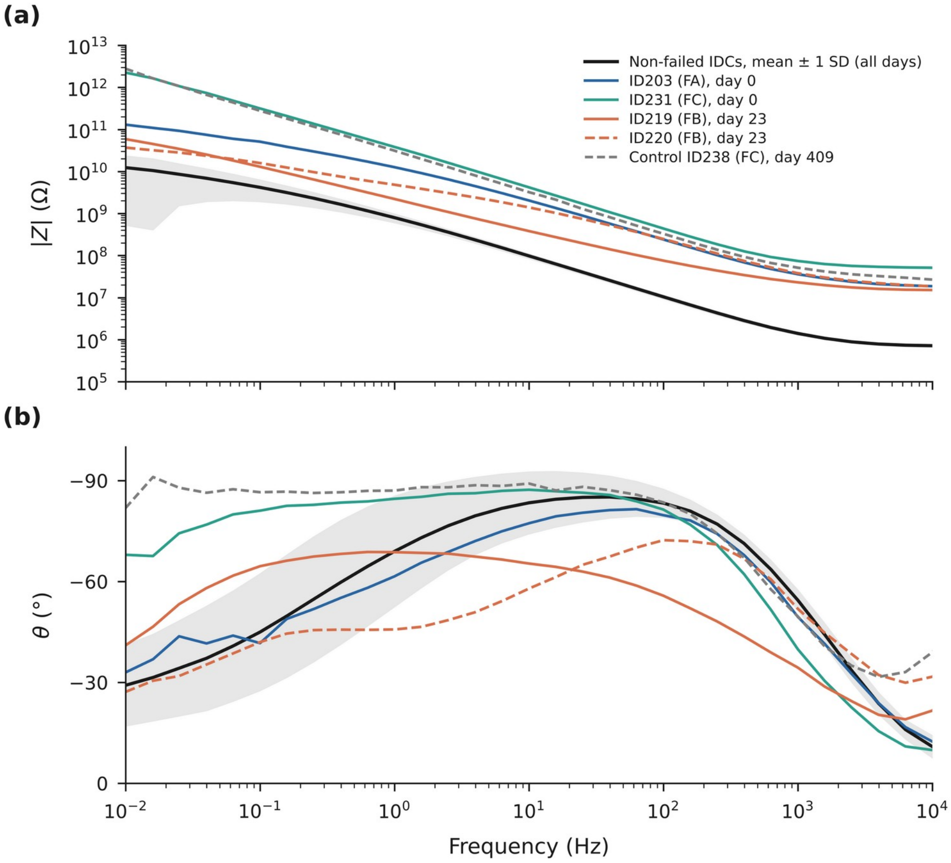


**Figure S6.** Spectra of the four failed devices on the day of failure (lines), overlaid on the mean ± 1 SD of all non-failed devices on all days (shaded), with a control for reference (dashed). Colour indicates batch.

#### S3.2. Exclusions

**Table S5.** Data excluded from analysis.

| Data | Reason |
| --- | --- |
| ID203 (original die W1_1.9), day 0 | Open-circuit (wire bond) on immersion; device replaced on day 1 |
| ID231 (original die W5_1.13), days 0–1 | Open-circuit (wire bond) on immersion; device replaced on day 2 |
| ID219 and ID220, all days | Step rise in high-frequency impedance to the control level on day 23 (interconnect failure) |
| ID222, day 0 | Elevated high-frequency (access) resistance and irregular phase; settled by day 1 |
| Batch FB row 2 (ID218–224), days 1 and 62 | Non-capacitive spectra between 1 Hz and 1 kHz on the control (ID224) and the adjacent devices on the same days, indicating external interference; row 1 was unaffected |
| Batch FB row 1 (ID211–217), day 3 | Same interference signature on all devices in the row |
| ID226, day 366 | High-frequency impedance at the control level on that day only ($3 \times 10^7$ Ω at 25 kHz, against $7 \times 10^5$ Ω before and after), indicating a temporary loss of connection |

### S4. Control devices

Each batch included one control (ID210, ID224, ID238): an alumina adaptor with a dummy gold wire bond, leads, feedthrough bung and MED-6015 encapsulation, processed identically to the test devices but without an IDC. The controls measure the background of the apparatus and assembly. Their capacitance at 1 Hz was 6.64 pF (FA), 5.21 pF (FB) and 5.17 pF (FC), compared with about 4 pF for the apparatus alone [Donaldson et al. 2018], so the assembly adds 1–2 pF. Above 1 Hz the control spectra were stable throughout (figure S7); below 1 Hz the scatter decreased as ageing progressed.

A pooled log-linear regression of control $|Z|$ against time (table S6, figure S8) showed no trend at 10 Hz but a small, significant rise at 10 mHz, about $1.1 \times 10^{-3}$ decades per day from about $10^{12}\ \Omega$. This is two orders of magnitude above the IDCs and does not affect the interpretation of IDC impedance, but it shows that the controls are not perfectly static; one candidate is slow oxidation of the Pb/Sn solder pads on the adaptors.

**Table S6.** Pooled regression $\log_{10}|Z| = m t + c$ for the three controls (t in days).

| Frequency | m (decades/day) | c | p |
| --- | --- | --- | --- |
| 10 Hz | $1 \times 10^{-6}$ | 9.520 | 0.99 |
| 10 mHz | $1.086 \times 10^{-3}$ | 11.980 | 0.041 |

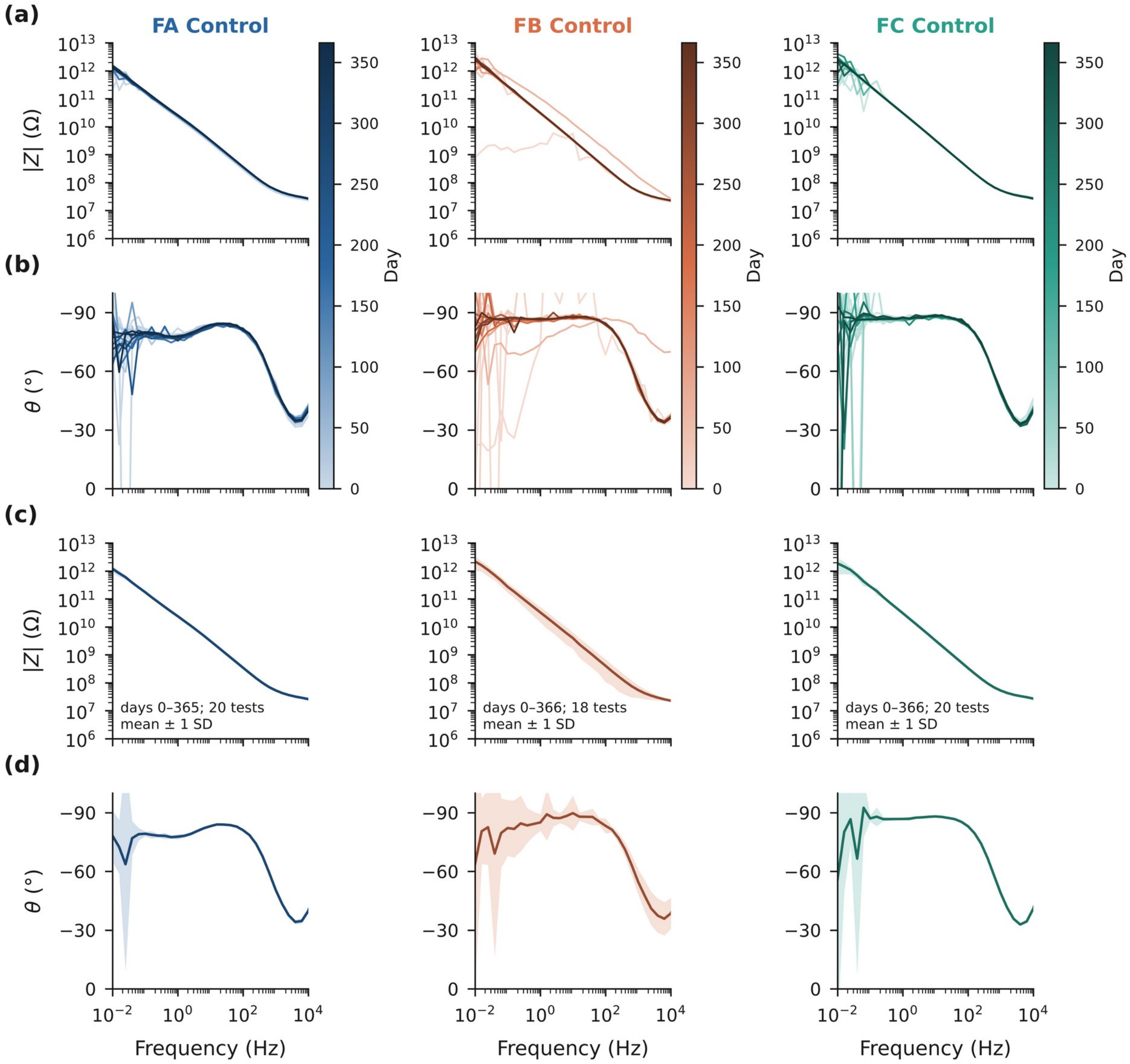


**Figure S7.** Control spectra for the FA (ID210), FB (ID224) and FC (ID238) controls. (a, b) Individual spectra for each control on every test day, shaded light to dark from day 0 to day 366; (c, d) time-averaged mean ± 1 SD. Phase is shown from 0° to −100°; some readings below 0.1 Hz, where $|Z|$ exceeds $10^{12}$ Ω and the measurement is noisy, fall outside this range.

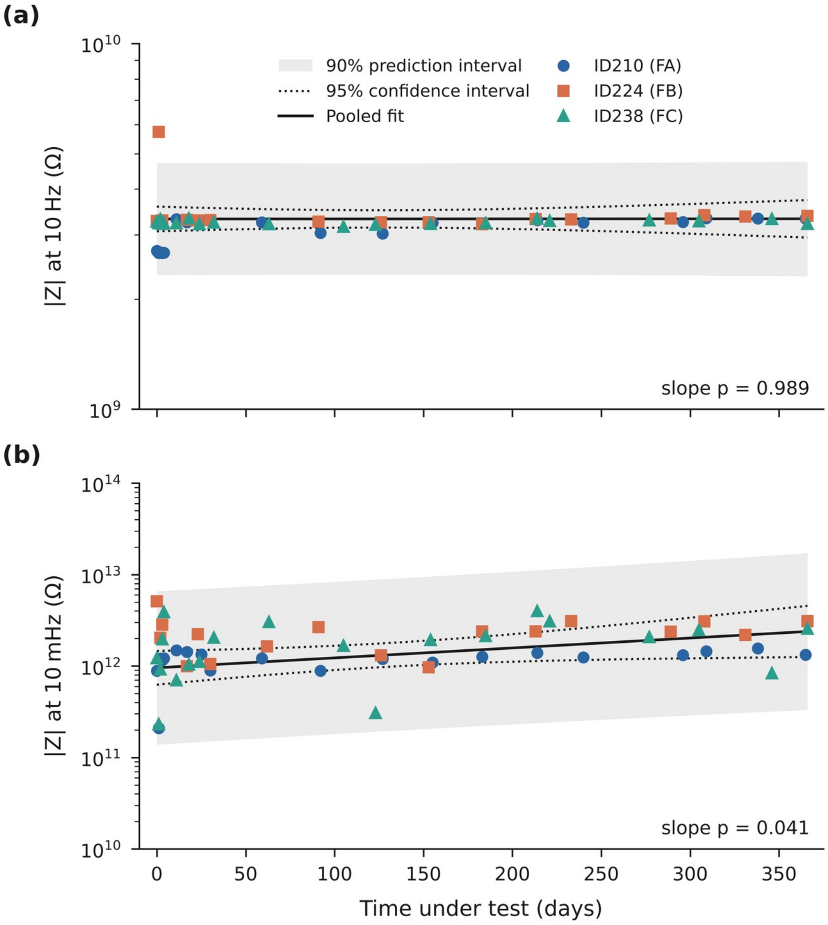


**Figure S8.** Pooled regression of control |Z| over time at (a) 10 Hz and (b) 10 mHz; dotted lines 95% confidence interval, shading 90% prediction interval. Colour and marker indicate the control: ID210 (FA), ID224 (FB), ID238 (FC).

### S5. Aluminium electrode CPE parameters

To fix the constant-phase element (CPE) of the aluminium electrode in the equivalent-circuit model, we measured a two-electrode cell (figure S9). Two pieces of laboratory aluminium foil, each clamped behind a 1 × 1 cm window in a 3D-printed (Formlabs Grey Pro) plate, faced each other across a 1 cm gap of deionised water. Parts were cleaned ultrasonically in acetone, isopropanol and deionised water (5 min each) and rinsed for 15 min in deionised water. Spectra were recorded with a Solartron ModuLab (50 mV RMS, 10 mHz–100 kHz, five points per decade) inside a grounded Faraday enclosure, repeated 100 times, and fitted to the mean of the last 10 sweeps (figure S10).

Because the two electrodes did not behave identically, the cell was modelled as $Z_{cell} = R_1 + b_1/(j\omega)^{\alpha} + [R_2 \parallel b_2/(j\omega)^{\alpha}]$, with a shared exponent $\alpha$ and separate magnitudes $b_1$ and $b_2$, by complex non-linear least squares (SciPy). Here $\omega = 2\pi f$ is the angular frequency in rad $s^{-1}$, and because each window was 1 $cm^2$ the magnitudes $b$ are in $\Omega\ cm^2\ s^{-\alpha}$. The fitted values are given in table S7. For the IDC model we used $\alpha = 0.822$ and the mid-point $b = (b_1 + b_2)/2 = 2.5 \times 10^5\ \Omega\ cm^2\ s^{-\alpha}$, with an uncertainty of $\pm 1.25 \times 10^5$ reflecting the difference between electrodes. The exponent lies between published values for aluminium ($\approx 0.77$ in 0.1 M $Na_2SO_4$ [Jorcin et al. 2006] and $\approx 1$ in ultra-pure water [Evertsson et al. 2015]). The difference between $b_1$ and $b_2$ (ratio 2.9) is attributed to differences in effective area and surface microstructure between the foils, including possible leakage at the window edges. $R_1$ is attributed to the fixture and leads; $R_2$ is low for deionised water, suggesting ionic contamination, possibly leaching from the printed resin.

**Table S7.** Fitted parameters of the aluminium–water cell (mean of sweeps 91–100).

| $\alpha$ | $b_1$ ($\Omega\ cm^2\ s^{-\alpha}$) | $b_2$ ($\Omega\ cm^2\ s^{-\alpha}$) | $R_1$ ($\Omega$) | $R_2$ ($\Omega$) |
|---|---|---|---|---|
| 0.822 | $1.309 \times 10^5$ | $3.681 \times 10^5$ | $1.332 \times 10^4$ | $1.325 \times 10^5$ |

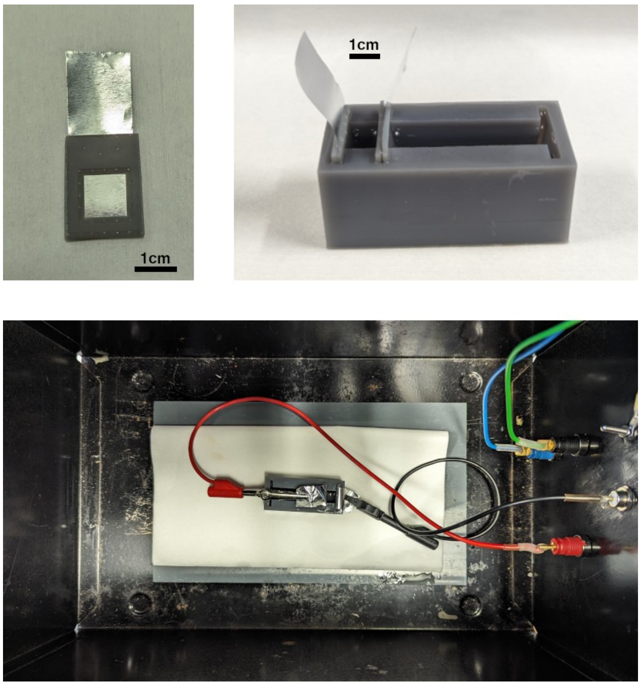


**Figure S9.** Aluminium CPE cell. Top left: 1 × 1 cm window; top right: opposing windows 1 cm apart in deionised water; bottom: cell in its Faraday enclosure connected to the potentiostat. (Reproduced from Shah Idil 2025, figure 5.3.)

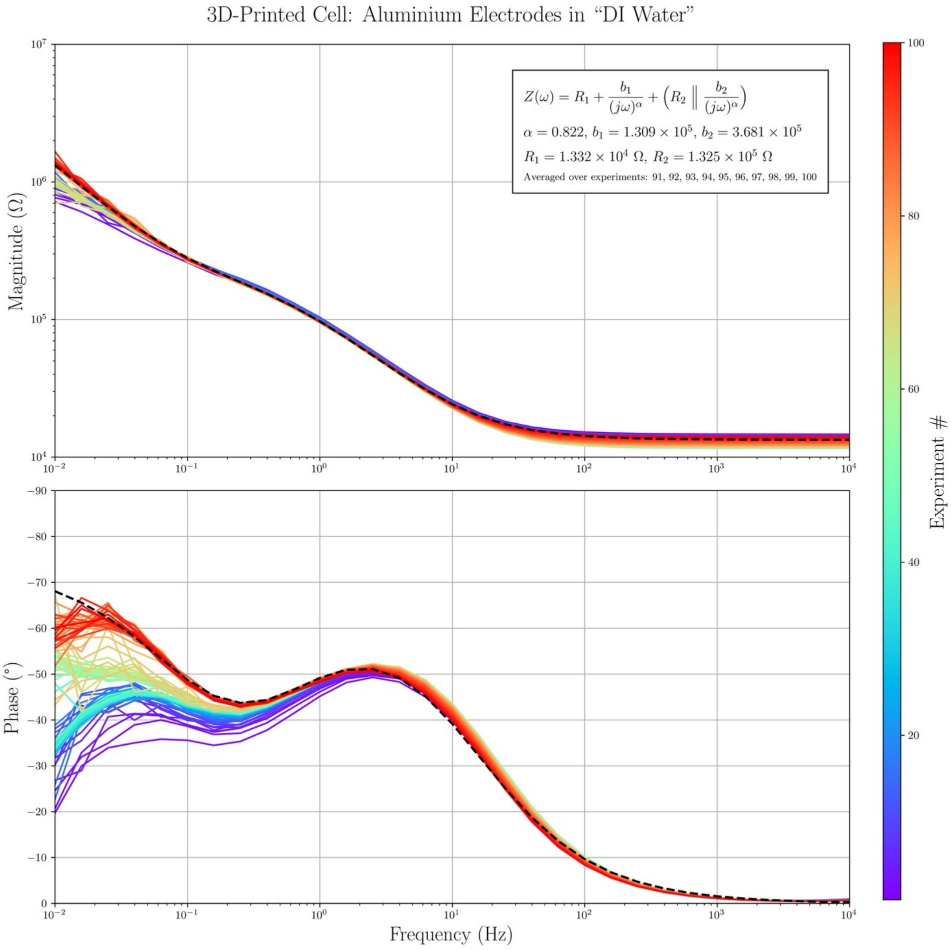


**Figure S10.** Bode plot of the aluminium–water cell over 100 repeated sweeps (colour: sweep number) with the equivalent-circuit fit to the mean of the last 10 (dashed). (Reproduced from Shah Idil 2025, figure 5.4.)

### S6. Equivalent-circuit fits, model-independent bound and sheet resistance

#### S6.1. Fitted parameters

Table S8 lists the parameters fitted to the final-day spectrum of each device using the model in figure 6(c) of the main text, with $R_A = 6.7 \times 10^5\ \Omega$, $C_{IDC}$ fixed at the batch dry value (FA 141.1 pF, FB 158.8 pF, FC 168.6 pF), $\alpha = 0.822$, $b = 2.5 \times 10^5\ \Omega\ cm^2\ s^{-\alpha}$ and $\rho = 3.13\ M\Omega\ cm$. Free parameters were A, L and $R_p$, fitted in log space ($A \geq 10^{-5}\ cm^2$, $L \geq 10^{-3}\ cm$, $10^5 \leq R_p \leq 10^{12}\ \Omega$) by complex least squares with a soft-L1 loss and approximately equal weight per frequency decade. A and L are reported for completeness only; as discussed in the main text, they are not physically meaningful, and only $R_{channel} = \rho L/A$ and $R_p$ are used.

**Table S8.** Final-day equivalent-circuit parameters. A in $cm^2$, L in cm, resistances in $\Omega$; $R^2$ is the complex-plane coefficient of determination.

| ID | Batch | A | L | $R_{channel}$ | $R_p$ | $R^2$ |
|---|---|---|---|---|---|---|
| ID197 | FA | $6.18 \times 10^{-5}$ | $7.45 \times 10^{-2}$ | $3.78 \times 10^{9}$ | $1.72 \times 10^{9}$ | 0.97 |
| ID198 | FA | $2.14 \times 10^{-3}$ | $6.15 \times 10^{-2}$ | $8.98 \times 10^{7}$ | $7.57 \times 10^{8}$ | 0.89 |
| ID199 | FA | $1.63 \times 10^{-4}$ | $8.83 \times 10^{-2}$ | $1.69 \times 10^{9}$ | $6.09 \times 10^{9}$ | 0.99 |
| ID200 | FA | $2.61 \times 10^{-4}$ | $1.95 \times 10^{-1}$ | $2.34 \times 10^{9}$ | $1.08 \times 10^{10}$ | 1.00 |
| ID201 | FA | $1.21 \times 10^{-4}$ | $1.82 \times 10^{-1}$ | $4.69 \times 10^{9}$ | $1.15 \times 10^{10}$ | 1.00 |
| ID202 | FA | $9.18 \times 10^{-5}$ | $9.90 \times 10^{-2}$ | $3.37 \times 10^{9}$ | $1.02 \times 10^{10}$ | 0.98 |
| ID203 | FA | $2.23 \times 10^{-4}$ | $1.07 \times 10^{-1}$ | $1.50 \times 10^{9}$ | $1.28 \times 10^{9}$ | 1.00 |
| ID204 | FA | $1.00 \times 10^{-5}$ | $4.17 \times 10^{-1}$ | $1.31 \times 10^{11}$ | $1.35 \times 10^{11}$ | 0.99 |
| ID205 | FA | $7.18 \times 10^{-5}$ | $2.53 \times 10^{-1}$ | $1.10 \times 10^{10}$ | $1.84 \times 10^{10}$ | 0.99 |
| ID206 | FA | $8.15 \times 10^{-5}$ | $2.31 \times 10^{-1}$ | $8.87 \times 10^{9}$ | $2.05 \times 10^{10}$ | 0.99 |
| ID207 | FA | $8.06 \times 10^{-5}$ | $2.08 \times 10^{-1}$ | $8.08 \times 10^{9}$ | $2.02 \times 10^{10}$ | 0.99 |
| ID208 | FA | $2.50 \times 10^{-5}$ | $3.27 \times 10^{-2}$ | $4.09 \times 10^{9}$ | $2.03 \times 10^{10}$ | 0.99 |
| ID209 | FA | $3.11 \times 10^{-5}$ | $7.91 \times 10^{-2}$ | $7.95 \times 10^{9}$ | $1.98 \times 10^{10}$ | 0.99 |
| ID211 | FB | $1.38 \times 10^{-4}$ | $1.58 \times 10^{-1}$ | $3.57 \times 10^{9}$ | $1.27 \times 10^{10}$ | 0.99 |
| ID212 | FB | $3.13 \times 10^{-4}$ | $9.12 \times 10^{-2}$ | $9.13 \times 10^{8}$ | $9.06 \times 10^{9}$ | 0.99 |
| ID213 | FB | $1.33 \times 10^{-4}$ | $2.33 \times 10^{-1}$ | $5.49 \times 10^{9}$ | $1.26 \times 10^{10}$ | 1.00 |
| ID214 | FB | $1.19 \times 10^{-4}$ | $8.62 \times 10^{-2}$ | $2.27 \times 10^{9}$ | $5.49 \times 10^{9}$ | 0.99 |
| ID215 | FB | $1.75 \times 10^{-4}$ | $2.30 \times 10^{-1}$ | $4.11 \times 10^{9}$ | $8.88 \times 10^{9}$ | 1.00 |
| ID216 | FB | $8.78 \times 10^{-5}$ | $2.22 \times 10^{-1}$ | $7.92 \times 10^{9}$ | $1.70 \times 10^{10}$ | 0.99 |
| ID217 | FB | $7.27 \times 10^{-5}$ | $2.10 \times 10^{-1}$ | $9.03 \times 10^{9}$ | $1.87 \times 10^{10}$ | 1.00 |
| ID218 | FB | $4.76 \times 10^{-5}$ | $1.93 \times 10^{-1}$ | $1.27 \times 10^{10}$ | $3.13 \times 10^{10}$ | 1.00 |
| ID221 | FB | $1.17 \times 10^{-4}$ | $1.58 \times 10^{-1}$ | $4.23 \times 10^{9}$ | $4.24 \times 10^{10}$ | 1.00 |
| ID222 | FB | $1.42 \times 10^{-4}$ | $2.02 \times 10^{-1}$ | $4.47 \times 10^{9}$ | $3.48 \times 10^{10}$ | 1.00 |
| ID223 | FB | $1.38 \times 10^{-4}$ | $1.84 \times 10^{-1}$ | $4.17 \times 10^{9}$ | $2.12 \times 10^{10}$ | 1.00 |
| ID225 | FC | $6.59 \times 10^{-5}$ | $1.08 \times 10^{-1}$ | $5.12 \times 10^{9}$ | $2.03 \times 10^{10}$ | 0.99 |
| ID226 | FC | $3.80 \times 10^{-5}$ | $1.63 \times 10^{-1}$ | $1.34 \times 10^{10}$ | $3.26 \times 10^{10}$ | 0.99 |
| ID227 | FC | $1.46 \times 10^{-4}$ | $1.15 \times 10^{-1}$ | $2.45 \times 10^{9}$ | $1.36 \times 10^{10}$ | 0.99 |
| ID228 | FC | $1.31 \times 10^{-4}$ | $1.52 \times 10^{-1}$ | $3.62 \times 10^{9}$ | $2.09 \times 10^{10}$ | 0.99 |
| ID229 | FC | $1.08 \times 10^{-4}$ | $1.85 \times 10^{-1}$ | $5.37 \times 10^{9}$ | $3.44 \times 10^{10}$ | 1.00 |
| ID230 | FC | $1.10 \times 10^{-4}$ | $1.54 \times 10^{-1}$ | $4.38 \times 10^{9}$ | $3.44 \times 10^{10}$ | 1.00 |
| ID231 | FC | $5.00 \times 10^{-5}$ | $9.48 \times 10^{-2}$ | $5.93 \times 10^{9}$ | $2.37 \times 10^{10}$ | 0.99 |
| ID232 | FC | $7.43 \times 10^{-4}$ | $1.84 \times 10^{0}$ | $7.75 \times 10^{9}$ | $1.00 \times 10^{12}$ | 0.98 |
| ID233 | FC | $2.15 \times 10^{-5}$ | $3.94 \times 10^{-2}$ | $5.72 \times 10^{9}$ | $1.99 \times 10^{10}$ | 0.98 |
| ID234 | FC | $3.44 \times 10^{-5}$ | $3.36 \times 10^{-2}$ | $3.06 \times 10^{9}$ | $1.93 \times 10^{10}$ | 0.97 |
| ID235 | FC | $3.97 \times 10^{-5}$ | $1.08 \times 10^{-1}$ | $8.50 \times 10^{9}$ | $2.64 \times 10^{10}$ | 0.99 |
| ID236 | FC | $3.84 \times 10^{-5}$ | $1.39 \times 10^{-1}$ | $1.14 \times 10^{10}$ | $3.70 \times 10^{10}$ | 0.99 |
| ID237 | FC | $4.02 \times 10^{-5}$ | $8.77 \times 10^{-2}$ | $6.83 \times 10^{9}$ | $1.78 \times 10^{10}$ | 0.99 |

All fits were repeated from several starting points within the stated bounds, and the lowest-cost solution was kept. This reproduces the thesis values for 35 devices. Two differ. For ID204 the thesis fit had left the $R_p$ bound ($9.95 \times 10^{19}$ Ω); within the bound, $R_{channel} = 1.3 \times 10^{11}$ Ω with A at its lower limit. That value is poorly constrained, because the spectrum is close to purely capacitive, and it exceeds the model-independent upper bound of $8.5 \times 10^{10}$ Ω (section S6.2). For ID232, a lower-cost solution was found ($R_{channel} = 7.8 \times 10^9$ Ω, against $3.5 \times 10^9$ Ω), with $R_p$ at its upper bound of $10^{12}$ Ω.

#### S6.2. Model-independent bound on $R_{channel}$

As a check that does not depend on the CPE parameters, $R_{channel}$ was bounded directly from the final-day impedance at 10 mHz. Removing $R_A$ and $C_{IDC}$ from the measured impedance leaves the branch impedance $Z_b = R_{channel} + Z_e$, where $Z_e$ is the electrode-interface impedance with phase $θ_e$. Because $R_{channel}$ is real, $\text{Im } Z_e = \text{Im } Z_b$, and $R_{channel}(θ_e) = \text{Re } Z_b − |\text{Im } Z_b| / \tan|θ_e|$. For any capacitive electrode response ($−90° < θ_e < θ_b$, where $θ_b$ is the phase of $Z_b$), this gives $0 < R_{channel} < \text{Re } Z_b$. $\text{Re } Z_b$ is therefore an upper bound on $R_{channel}$ that requires no electrode model; with $θ_e$ fixed at the independently measured −74° (α = 0.822, section S5) it gives a single estimate. Figure S11 shows the construction for ID207.

#### S6.3. Sheet resistance

$R_{sheet} = R_{channel} \times W/L$ with $W/L ≈ 2.07 \times 10^4$ (50 gaps, each 60 µm long in the direction of current and 24.8 mm wide). Table S9 lists the final-day values. The circuit-fit $R_{channel}$ was below the model-independent upper bound $\text{Re } Z_b$ in 33 of 37 devices (median ratio 0.47, range 0.19–1.7) and below the $θ_e = −74°$ estimate in 32 (median ratio 0.57). Of the four above the upper bound, ID197 and ID203 are two of the four low-impedance oxide devices (section S7.2): their branch impedance was almost resistive ($θ_b = −4°$ and −11°), so the bound is tight and small fitting errors exceed it. ID204 is poorly constrained by the fit (section S6.1), and ID232 exceeds the bound by 2%, with $R_p$ at its bound. The upper bound on $R_{sheet}$ had a geometric mean of $1.9 \times 10^{14}$ Ω/□ (range $7 \times 10^{12}$ to $1.8 \times 10^{15}$ Ω/□), and the −74° estimate $1.6 \times 10^{14}$ Ω/□. Because the circuit-fit values are lower, using them for leakage estimates is conservative.

**Table S9.** Final-day impedance at 10 mHz, circuit-fit sheet resistance, the model-independent upper bound ($\text{Re } Z_b \times W/L$) and the estimate with the electrode phase fixed at −74° (Ω/□). ID226 uses day 346 (day 366 excluded).

| ID | Batch | $\lvert Z\rvert_{10\ mHz}$ (Ω) | $θ_{10\ mHz}$ (°) | $R_{sheet}$, fit | $R_{sheet}$, upper bound | $R_{sheet}$, $θ_e = −74°$ |
|---|---|---|---|---|---|---|
| ID197 | FA | $2.20 \times 10^{9}$ | -5.4 | $7.80 \times 10^{13}$ | $4.54 \times 10^{13}$ | $4.45 \times 10^{13}$ |
| ID198 | FA | $5.34 \times 10^{8}$ | -49.3 | $1.86 \times 10^{12}$ | $7.24 \times 10^{12}$ | $4.83 \times 10^{12}$ |
| ID199 | FA | $4.95 \times 10^{9}$ | -26.8 | $3.49 \times 10^{13}$ | $9.50 \times 10^{13}$ | $8.26 \times 10^{13}$ |
| ID200 | FA | $5.80 \times 10^{9}$ | -37.1 | $4.83 \times 10^{13}$ | $1.02 \times 10^{14}$ | $8.16 \times 10^{13}$ |
| ID201 | FA | $8.23 \times 10^{9}$ | -28.5 | $9.69 \times 10^{13}$ | $1.60 \times 10^{14}$ | $1.39 \times 10^{14}$ |
| ID202 | FA | $8.29 \times 10^{9}$ | -30.1 | $6.97 \times 10^{13}$ | $1.59 \times 10^{14}$ | $1.37 \times 10^{14}$ |
| ID203 | FA | $1.22 \times 10^{9}$ | -11.8 | $3.10 \times 10^{13}$ | $2.48 \times 10^{13}$ | $2.34 \times 10^{13}$ |
| ID204 | FA | $6.27 \times 10^{10}$ | -45.9 | $2.70 \times 10^{15}$ | $1.77 \times 10^{15}$ | $1.65 \times 10^{15}$ |
| ID205 | FA | $1.21 \times 10^{10}$ | -29.1 | $2.28 \times 10^{14}$ | $2.41 \times 10^{14}$ | $2.11 \times 10^{14}$ |
| ID206 | FA | $1.27 \times 10^{10}$ | -32.1 | $1.83 \times 10^{14}$ | $2.49 \times 10^{14}$ | $2.14 \times 10^{14}$ |
| ID207 | FA | $1.26 \times 10^{10}$ | -32.9 | $1.67 \times 10^{14}$ | $2.46 \times 10^{14}$ | $2.10 \times 10^{14}$ |
| ID208 | FA | $1.77 \times 10^{10}$ | -27.8 | $8.45 \times 10^{13}$ | $3.69 \times 10^{14}$ | $3.32 \times 10^{14}$ |
| ID209 | FA | $1.65 \times 10^{10}$ | -27.2 | $1.64 \times 10^{14}$ | $3.42 \times 10^{14}$ | $3.07 \times 10^{14}$ |
| ID211 | FB | $8.27 \times 10^{9}$ | -33.8 | $7.37 \times 10^{13}$ | $1.56 \times 10^{14}$ | $1.30 \times 10^{14}$ |
| ID212 | FB | $4.79 \times 10^{9}$ | -44.0 | $1.89 \times 10^{13}$ | $7.63 \times 10^{13}$ | $5.66 \times 10^{13}$ |
| ID213 | FB | $8.44 \times 10^{9}$ | -28.7 | $1.14 \times 10^{14}$ | $1.65 \times 10^{14}$ | $1.44 \times 10^{14}$ |
| ID214 | FB | $4.83 \times 10^{9}$ | -20.3 | $4.69 \times 10^{13}$ | $9.67 \times 10^{13}$ | $8.78 \times 10^{13}$ |
| ID215 | FB | $6.06 \times 10^{9}$ | -28.1 | $8.49 \times 10^{13}$ | $1.17 \times 10^{14}$ | $1.01 \times 10^{14}$ |
| ID216 | FB | $1.12 \times 10^{10}$ | -29.5 | $1.64 \times 10^{14}$ | $2.23 \times 10^{14}$ | $1.95 \times 10^{14}$ |

| ID | Batch | $\lvert Z\rvert_{10\ mHz}$ (Ω) | $\theta_{10\ mHz}$ (°) | $R_{sheet}$, fit | $R_{sheet}$, upper bound | $R_{sheet}$, $\theta_e = -74°$ |
|---|---|---|---|---|---|---|
| ID217 | FB | $1.30 \times 10^{10}$ | -30.8 | $1.86 \times 10^{14}$ | $2.61 \times 10^{14}$ | $2.28 \times 10^{14}$ |
| ID218 | FB | $2.02 \times 10^{10}$ | -35.2 | $2.62 \times 10^{14}$ | $4.23 \times 10^{14}$ | $3.67 \times 10^{14}$ |
| ID221 | FB | $1.49 \times 10^{10}$ | -50.2 | $8.74 \times 10^{13}$ | $2.48 \times 10^{14}$ | $1.79 \times 10^{14}$ |
| ID222 | FB | $1.24 \times 10^{10}$ | -48.4 | $9.22 \times 10^{13}$ | $2.05 \times 10^{14}$ | $1.50 \times 10^{14}$ |
| ID223 | FB | $1.07 \times 10^{10}$ | -41.0 | $8.62 \times 10^{13}$ | $1.92 \times 10^{14}$ | $1.52 \times 10^{14}$ |
| ID225 | FC | $1.44 \times 10^{10}$ | -34.4 | $1.06 \times 10^{14}$ | $2.90 \times 10^{14}$ | $2.48 \times 10^{14}$ |
| ID226 | FC | $2.11 \times 10^{10}$ | -36.4 | $2.78 \times 10^{14}$ | $4.47 \times 10^{14}$ | $3.88 \times 10^{14}$ |
| ID227 | FC | $8.30 \times 10^{9}$ | -38.9 | $5.06 \times 10^{13}$ | $1.49 \times 10^{14}$ | $1.19 \times 10^{14}$ |
| ID228 | FC | $1.06 \times 10^{10}$ | -43.5 | $7.48 \times 10^{13}$ | $1.86 \times 10^{14}$ | $1.44 \times 10^{14}$ |
| ID229 | FC | $1.44 \times 10^{10}$ | -46.5 | $1.11 \times 10^{14}$ | $2.56 \times 10^{14}$ | $1.95 \times 10^{14}$ |
| ID230 | FC | $1.43 \times 10^{10}$ | -48.5 | $9.04 \times 10^{13}$ | $2.45 \times 10^{14}$ | $1.82 \times 10^{14}$ |
| ID231 | FC | $1.68 \times 10^{10}$ | -35.5 | $1.22 \times 10^{14}$ | $3.43 \times 10^{14}$ | $2.95 \times 10^{14}$ |
| ID232 | FC | $7.80 \times 10^{9}$ | -22.6 | $1.60 \times 10^{14}$ | $1.58 \times 10^{14}$ | $1.43 \times 10^{14}$ |
| ID233 | FC | $1.67 \times 10^{10}$ | -29.7 | $1.18 \times 10^{14}$ | $3.51 \times 10^{14}$ | $3.14 \times 10^{14}$ |
| ID234 | FC | $1.60 \times 10^{10}$ | -34.7 | $6.32 \times 10^{13}$ | $3.25 \times 10^{14}$ | $2.80 \times 10^{14}$ |
| ID235 | FC | $1.88 \times 10^{10}$ | -35.8 | $1.75 \times 10^{14}$ | $3.90 \times 10^{14}$ | $3.37 \times 10^{14}$ |
| ID236 | FC | $2.28 \times 10^{10}$ | -40.0 | $2.34 \times 10^{14}$ | $4.84 \times 10^{14}$ | $4.11 \times 10^{14}$ |
| ID237 | FC | $1.44 \times 10^{10}$ | -29.7 | $1.41 \times 10^{14}$ | $2.98 \times 10^{14}$ | $2.64 \times 10^{14}$ |

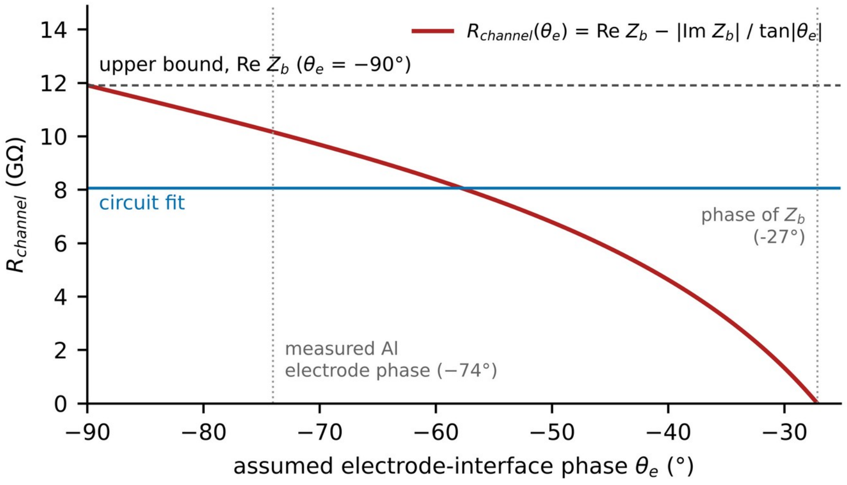


**Figure S11.** $R_{channel}$ for ID207 on its final day (10 mHz) as a function of the assumed electrode-interface phase $\theta_e$. The curve ends at the phase of the branch impedance $Z_b$ (−27°), where $R_{channel} = 0$, and reaches its upper bound Re $Z_b$ at $\theta_e = -90°$. The circuit-fit value (blue) and the measured aluminium electrode phase (−74°) are marked.

### S7. Statistics and per-device trajectories

#### S7.1. All 10 mHz batch comparisons

Table S10 lists all 25 metrics. Metrics were computed per device from the 10 mHz measurements up to day 366 after the exclusions in table S5; devices without a valid day-0 measurement (ID203, ID222, ID231) were omitted from metrics 1, 2, 13, 14, 17 and 18. $|Z|$ metrics were analysed as $\log_{10}|Z|$ and changes in $|Z|$ as differences of $\log_{10}|Z|$ (ratios), and are given as geometric means with the geometric SD factor; phases and timings are mean ± SD. Each metric was compared between batches by Welch's one-way ANOVA and by the Kruskal–Wallis test; q values are Benjamini–Hochberg adjusted across the 25 metrics separately for each test. Games–Howell pairwise comparisons ($p < 0.05$) are shown where either $q < 0.05$. Metrics 19, 22 and 24 are near-duplicates (day of, time to and fraction of test to the minimum), as are 23 and 25.

**Table S10.** All 25 batch comparisons of 10 mHz metrics. n is FA, FB, FC. p and q: Welch's ANOVA (W) and Kruskal–Wallis (KW). For metric 21 Welch's test is undefined because every FA device peaked on the last day (zero variance).

| # | Metric | n | FA ($SiO_x$) | FB ($SiO_xN_y$) | FC ($SiN_x$) | p (W) | q (W) | p (KW) | q (KW) | Games–Howell |
|---|---|---|---|---|---|---|---|---|---|---|
| 1 | $\lvert Z\rvert$ day 0 (Ω) | 12, 10, 12 | $1.1 \times 10^{10}$ (×/÷ 3.6) | $4.2 \times 10^{10}$ (×/÷ 1.5) | $1.6 \times 10^{10}$ (×/÷ 5.8) | 0.007 | 0.023 | 0.041 | 0.086 | FB > FA (0.012) |
| 2 | θ day 0 (°) | 12, 10, 12 | −33.3 ± 17.7 | −48.3 ± 17.8 | −38.9 ± 21.7 | 0.18 | 0.25 | 0.23 | 0.27 | — |
| 3 | $\lvert Z\rvert$ mid-test (Ω) | 13, 11, 13 | $4.2 \times 10^{9}$ (×/÷ 3.5) | $6.8 \times 10^{9}$ (×/÷ 1.8) | $1.5 \times 10^{10}$ (×/÷ 1.9) | 0.003 | 0.013 | 0.002 | 0.008 | FC > FA (0.010); FC > FB (0.013) |
| 4 | θ mid-test (°) | 13, 11, 13 | −26.2 ± 10.4 | −32.7 ± 11.7 | −35.3 ± 4.5 | 0.036 | 0.069 | 0.008 | 0.028 | FA > FC (0.028) |
| 5 | $\lvert Z\rvert$ end (Ω) | 13, 11, 13 | $7.0 \times 10^{9}$ (×/÷ 3.5) | $9.5 \times 10^{9}$ (×/÷ 1.6) | $1.4 \times 10^{10}$ (×/÷ 1.4) | 0.025 | 0.057 | 0.035 | 0.081 | — |
| 6 | θ end (°) | 13, 11, 13 | −29.5 ± 11.7 | −35.5 ± 9.4 | −36.6 ± 7.1 | 0.20 | 0.27 | 0.12 | 0.17 | — |
| 7 | $\lvert Z\rvert_{\text{max}}$ (Ω) | 13, 11, 13 | $1.2 \times 10^{10}$ (×/÷ 3.7) | $3.8 \times 10^{10}$ (×/÷ 1.7) | $3.2 \times 10^{10}$ (×/÷ 1.8) | 0.027 | 0.057 | 0.031 | 0.078 | — |
| 8 | $\lvert Z\rvert_{\text{min}}$ (Ω) | 13, 11, 13 | $2.1 \times 10^{9}$ (×/÷ 3.9) | $4.9 \times 10^{9}$ (×/÷ 2.2) | $3.4 \times 10^{9}$ (×/÷ 3.0) | 0.18 | 0.25 | 0.23 | 0.27 | — |
| 9 | $\lvert Z\rvert_{\text{post-min max}}$ (Ω) | 13, 11, 13 | $7.0 \times 10^{9}$ (×/÷ 3.5) | $9.6 \times 10^{9}$ (×/÷ 1.6) | $2.1 \times 10^{10}$ (×/÷ 1.5) | < 0.001 | 0.004 | < 0.001 | 0.007 | FC > FA (0.022); FC > FB (< 0.001) |
| 10 | θ at $\lvert Z\rvert_{\text{max}}$ (°) | 13, 11, 13 | −34.5 ± 18.0 | −46.8 ± 17.6 | −42.5 ± 19.1 | 0.26 | 0.32 | 0.32 | 0.33 | — |
| 11 | θ at $\lvert Z\rvert_{\text{min}}$ (°) | 13, 11, 13 | −21.5 ± 15.1 | −28.5 ± 12.7 | −22.9 ± 9.7 | 0.41 | 0.44 | 0.20 | 0.27 | — |
| 12 | θ at $\lvert Z\rvert_{\text{post-min max}}$ (°) | 13, 11, 13 | −29.5 ± 11.7 | −35.7 ± 9.2 | −34.4 ± 5.4 | 0.34 | 0.39 | 0.15 | 0.21 | — |
| 13 | Drop, $\lvert Z\rvert_{\text{min}}/\lvert Z\rvert_{\text{day 0}}$ | 12, 10, 12 | 0.22 (×/÷ 2.2) | 0.11 (×/÷ 1.9) | 0.20 (×/÷ 2.2) | 0.066 | 0.10 | 0.11 | 0.17 | — |
| 14 | Change in θ, day 0 → min (°) | 12, 10, 12 | 11.3 ± 27.1 | 21.5 ± 19.1 | 16.2 ± 14.7 | 0.59 | 0.62 | 0.65 | 0.65 | — |
| 15 | Recovery, $\lvert Z\rvert_{\text{end}}/\lvert Z\rvert_{\text{min}}$ | 13, 11, 13 | 3.33 (×/÷ 1.5) | 1.92 (×/÷ 1.5) | 4.21 (×/÷ 3.0) | 0.007 | 0.023 | 0.025 | 0.070 | FA > FB (0.010) |
| 16 | Change in θ, min → end (°) | 13, 11, 13 | −8.0 ± 13.1 | −6.9 ± 6.1 | −13.7 ± 6.8 | 0.052 | 0.086 | 0.29 | 0.32 | — |
| 17 | Net change, $\lvert Z\rvert_{\text{end}}/\lvert Z\rvert_{\text{day 0}}$ | 12, 10, 12 | 0.72 (×/÷ 2.5) | 0.22 (×/÷ 1.6) | 0.91 (×/÷ 5.9) | 0.001 | 0.006 | 0.012 | 0.037 | FA > FB (0.003); FC > FB (0.048) |
| 18 | Net change in θ, day 0 → end (°) | 12, 10, 12 | 2.3 ± 16.2 | 14.1 ± 20.2 | 2.1 ± 15.3 | 0.29 | 0.34 | 0.28 | 0.32 | — |
| 19 | Day of $\lvert Z\rvert_{\text{min}}$ | 13, 11, 13 | 41 ± 33 | 95 ± 58 | 16 ± 16 | < 0.001 | 0.004 | 0.001 | 0.007 | FB > FA (0.038); FB > FC (0.003) |
| 20 | Day of $\lvert Z\rvert_{\text{max}}$ | 13, 11, 13 | 113 ± 175 | 3 ± 9 | 50 ± 108 | 0.049 | 0.086 | 0.048 | 0.086 | — |
| 21 | Day of $\lvert Z\rvert_{\text{post-min max}}$ | 13, 11, 13 | 365 ± 0 | 361 ± 17 | 266 ± 96 | — | — | < 0.001 | 0.007 | FA > FC (0.008); FB > FC (0.010) |
| 22 | Days from start to $\lvert Z\rvert_{\text{min}}$ | 13, 11, 13 | 41 ± 33 | 95 ± 58 | 15 ± 16 | < 0.001 | 0.004 | 0.001 | 0.007 | FB > FA (0.038); FB > FC (0.003) |
| 23 | Days from $\lvert Z\rvert_{\text{min}}$ to $\lvert Z\rvert_{\text{post-min max}}$ | 13, 11, 13 | 324 ± 33 | 266 ± 71 | 250 ± 98 | 0.013 | 0.032 | 0.088 | 0.15 | none at p < 0.05 |
| 24 | Fraction of test to $\lvert Z\rvert_{\text{min}}$ | 13, 11, 13 | 0.111 ± 0.090 | 0.258 ± 0.159 | 0.042 ± 0.043 | < 0.001 | 0.004 | 0.001 | 0.007 | FB > FA (0.039); FB > FC (0.003) |

| # | Metric | n | FA ($SiO_x$) | FB ($SiO_xN_y$) | FC ($SiN_x$) | p (W) | q (W) | p (KW) | q (KW) | Games–Howell |
|---|---|---|---|---|---|---|---|---|---|---|
| 25 | Fraction of test, $\lvert Z\rvert_{min}$ to post-min max | 13, 11, 13 | 0.889 ± 0.090 | 0.727 ± 0.194 | 0.685 ± 0.265 | 0.012 | 0.032 | 0.045 | 0.086 | FA > FC (0.048) |

For comparison, the thesis analysis used one-way ANOVA on linear $|Z|$ without correction; on that basis six metrics were nominally significant, and after Benjamini–Hochberg correction of the same p values three remained (mid-test $|Z|$ and the two event timings). The present analysis differs in three ways: the log scale, which matters because the SD of $|Z|$ was comparable to its mean in FA; unequal-variance and rank-based tests; and the definition of the change metrics, which here use day 0 and the end-of-test anchor for every device (the thesis used each device's first and last measurement, so for ID203, ID222 and ID231 the "day-0" value was a wet day-1 or day-2 value). Exclusions are as in the thesis analysis, with one addition (ID226, day 366; table S5).

#### S7.2. Sensitivity to four low-impedance oxide devices

Four oxide devices (ID197, ID198, ID199 and ID203) had 10 mHz $|Z|$ about an order of magnitude below the other nine FA devices throughout the test (geometric means $9 \times 10^8$ against $8 \times 10^9$ Ω at mid-test, $1.6 \times 10^9$ against $1.3 \times 10^{10}$ Ω at one year). They were the only devices in any batch whose phase at 10 Hz departed from capacitive behaviour within a day of immersion (−65° to −75°, and down to −21° for ID198, against −85° to −89° for all others), indicating a more conductive leakage path from the start. They were in apparatus row 1, but the other three row-1 devices (ID200–202) behaved like row 2. The rinse-water records show that they were cleaned in two runs of two (ID197 with ID203, ID198 with ID199). No other record identifies a cause. They were not distinguishable dry: their dry $|Z|_{10\ mHz}$ ($1.02–1.08 \times 10^{11}$ Ω) lay within the range of the other FA devices, and their dry phase (−79° to −84°) was only marginally lower (others −80° to −89°; Mann–Whitney $p = 0.07$). The difference therefore arose on immersion. Without the four, the remaining nine FA devices were similar to FB and FC at one year (geometric mean $1.3 \times 10^{10}$ Ω, against $1.2 \times 10^{10}$ Ω for FB and FC pooled). Table S11 repeats the main comparisons without them.

**Table S11.** q values for selected metrics with the four low-impedance FA devices (ID197–199, ID203) excluded (FA $n = 9$; day-0 metrics $n = 9, 10, 12$). Post hoc: Games–Howell, $p < 0.05$. — Welch's test undefined (zero variance in FA).

| Metric | q (Welch) | q (Kruskal–Wallis) | Post hoc |
|---|---|---|---|
| $\lvert Z\rvert$ day 0 (Ω) | 0.081 | 0.26 | — |
| $\lvert Z\rvert$ mid-test (Ω) | 0.058 | 0.037 | FC > FB |
| $\lvert Z\rvert$ end (Ω) | 0.12 | 0.16 | — |
| $\lvert Z\rvert_{post\text{-}min\ max}$ (Ω) | 0.007 | 0.008 | FC > FB |
| Recovery, $\lvert Z\rvert_{end}/\lvert Z\rvert_{min}$ | 0.059 | 0.13 | FA > FB |
| Net change, $\lvert Z\rvert_{end}/\lvert Z\rvert_{day\ 0}$ | 0.017 | 0.078 | FA > FB; FC > FB |
| Day of $\lvert Z\rvert_{min}$ | 0.005 | 0.008 | FA > FC; FB > FC |
| Day of $\lvert Z\rvert_{post\text{-}min\ max}$ | — | 0.008 | FA > FC; FB > FC |
| Days from $\lvert Z\rvert_{min}$ to $\lvert Z\rvert_{post\text{-}min\ max}$ | 0.081 | 0.39 | — |

#### S7.3. Impedance events

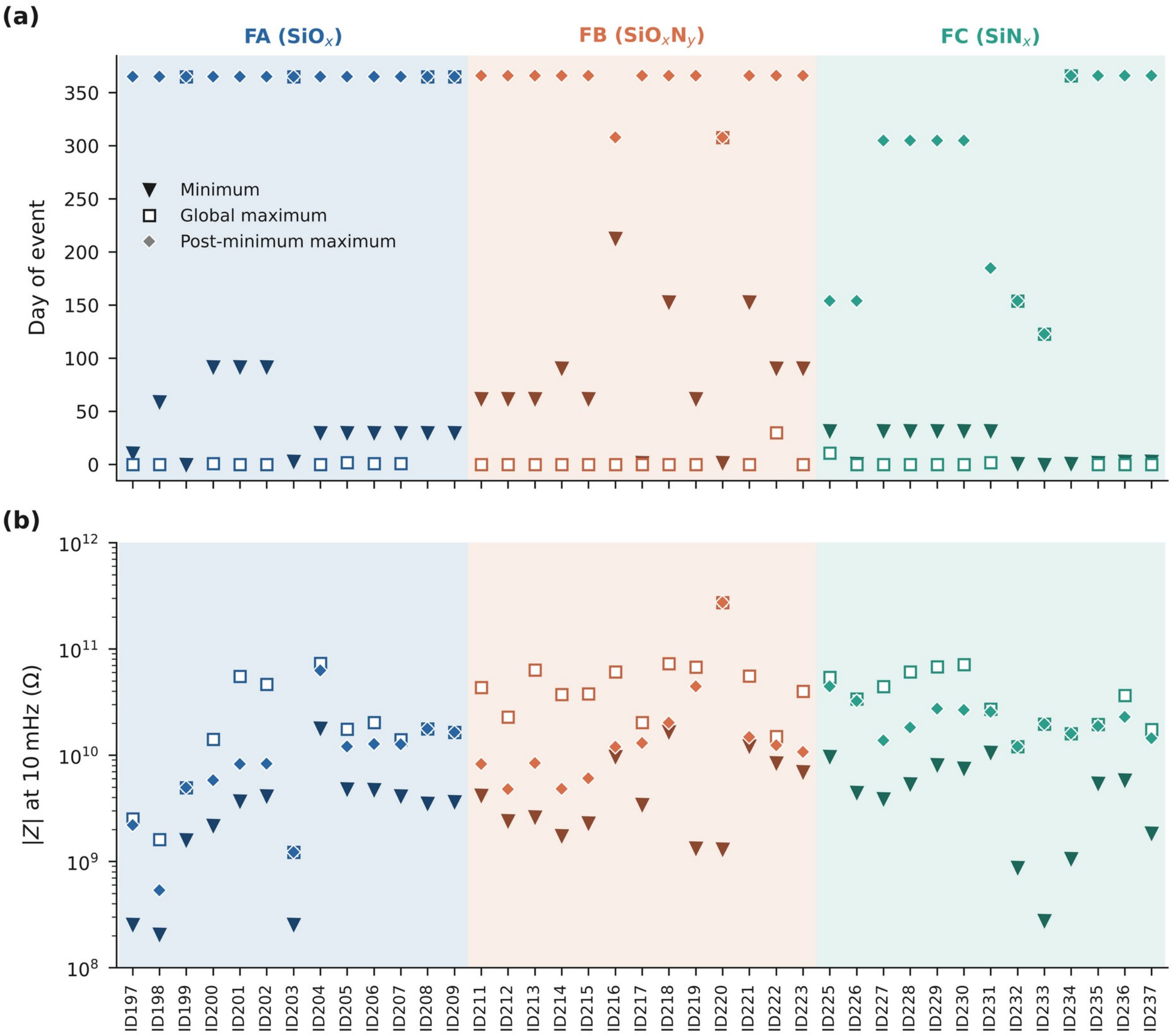


**Figure S12.** (a) Day on which each device reached its minimum |Z| (filled triangles), global maximum (open squares) and post-minimum maximum (diamonds) at 10 mHz, with batches shaded and markers in the batch colour; (b) |Z| at those events. All devices had a single minimum; for most, the global maximum was at or near day 0.

#### S7.4. Post-minimum regressions

Table S12 gives the log-linear fit of $|Z|_{10\ mHz}$ against time after the minimum for every device. In FC, 7 of 13 devices had no significant slope; figure S13 shows a typical example, which reached a plateau above $10^{10}$ Ω early in the test.

**Table S12.** Per-device fits of $\log_{10}|Z|_{10\ mHz} = \beta_0 + \beta_1 t$ from the minimum to day 366 (t in days). ID219 and ID220 (interconnect failures) are listed for completeness but excluded from the batch means in table 3 of the main text; the steep rise of ID220 reflects its gradual open circuit.

| ID | Batch | Points | Day of min | $\beta_1$ (decades/day) | $\beta_0$ | p (slope) | $R^2$ |
|---|---|---|---|---|---|---|---|
| ID197 | FA | 15 | 11 | $2.79 \times 10^{-3}$ | 8.361 | < 0.01 | 0.99 |
| ID198 | FA | 11 | 59 | $1.21 \times 10^{-3}$ | 8.328 | < 0.01 | 0.90 |
| ID199 | FA | 20 | 0 | $1.25 \times 10^{-3}$ | 9.273 | < 0.01 | 0.89 |
| ID200 | FA | 10 | 92 | $1.45 \times 10^{-3}$ | 9.264 | < 0.01 | 0.96 |
| ID201 | FA | 10 | 92 | $1.29 \times 10^{-3}$ | 9.459 | < 0.01 | 0.99 |
| ID202 | FA | 10 | 92 | $1.09 \times 10^{-3}$ | 9.532 | < 0.01 | 0.99 |
| ID203 | FA | 17 | 3 | $1.95 \times 10^{-3}$ | 8.436 | < 0.01 | 0.98 |
| ID204 | FA | 12 | 30 | $1.51 \times 10^{-3}$ | 10.300 | < 0.01 | 0.91 |

| ID | Batch | Points | Day of min | $\beta_1$ (decades/day) | $\beta_0$ | p (slope) | $R^2$ |
|---|---|---|---|---|---|---|---|
| ID205 | FA | 12 | 30 | $9.92 \times 10^{-4}$ | 9.745 | < 0.01 | 0.89 |
| ID206 | FA | 12 | 30 | $1.15 \times 10^{-3}$ | 9.715 | < 0.01 | 0.94 |
| ID207 | FA | 12 | 30 | $1.42 \times 10^{-3}$ | 9.614 | < 0.01 | 0.97 |
| ID208 | FA | 12 | 30 | $2.05 \times 10^{-3}$ | 9.556 | < 0.01 | 0.95 |
| ID209 | FA | 12 | 30 | $1.89 \times 10^{-3}$ | 9.570 | < 0.01 | 0.94 |
| ID211 | FB | 11 | 62 | $8.17 \times 10^{-4}$ | 9.632 | < 0.01 | 0.80 |
| ID212 | FB | 11 | 62 | $9.81 \times 10^{-4}$ | 9.357 | < 0.01 | 0.95 |
| ID213 | FB | 11 | 62 | $1.70 \times 10^{-3}$ | 9.335 | < 0.01 | 0.99 |
| ID214 | FB | 10 | 91 | $1.56 \times 10^{-3}$ | 9.065 | < 0.01 | 0.97 |
| ID215 | FB | 11 | 62 | $1.35 \times 10^{-3}$ | 9.322 | < 0.01 | 0.97 |
| ID216 | FB | 6 | 213 | $3.58 \times 10^{-4}$ | 9.935 | 0.13 | 0.47 |
| ID217 | FB | 16 | 2 | $1.36 \times 10^{-3}$ | 9.656 | < 0.01 | 0.93 |
| ID218 | FB | 8 | 153 | $3.87 \times 10^{-4}$ | 10.162 | < 0.01 | 0.99 |
| ID219 | FB | 10 | 91 | $9.51 \times 10^{-4}$ | 10.331 | < 0.01 | 0.89 |
| ID220 | FB | 16 | 2 | $4.52 \times 10^{-3}$ | 10.016 | < 0.01 | 0.64 |
| ID221 | FB | 8 | 153 | $4.09 \times 10^{-4}$ | 10.015 | < 0.01 | 0.96 |
| ID222 | FB | 10 | 91 | $5.74 \times 10^{-4}$ | 9.880 | < 0.01 | 1.00 |
| ID223 | FB | 10 | 91 | $6.39 \times 10^{-4}$ | 9.783 | < 0.01 | 0.97 |
| ID225 | FC | 12 | 32 | $-9.39 \times 10^{-5}$ | 10.407 | 0.89 | 0.002 |
| ID226 | FC | 18 | 1 | $1.71 \times 10^{-3}$ | 9.992 | < 0.01 | 0.47 |
| ID227 | FC | 12 | 32 | $3.85 \times 10^{-4}$ | 9.920 | 0.44 | 0.060 |
| ID228 | FC | 12 | 32 | $3.67 \times 10^{-4}$ | 10.034 | 0.45 | 0.059 |
| ID229 | FC | 12 | 32 | $4.75 \times 10^{-4}$ | 10.155 | 0.33 | 0.095 |
| ID230 | FC | 12 | 32 | $5.27 \times 10^{-4}$ | 10.121 | 0.27 | 0.12 |
| ID231 | FC | 12 | 32 | $1.54 \times 10^{-4}$ | 10.247 | 0.67 | 0.019 |
| ID232 | FC | 19 | 1 | $9.00 \times 10^{-4}$ | 9.427 | 0.15 | 0.12 |
| ID233 | FC | 20 | 0 | $2.56 \times 10^{-3}$ | 9.460 | 0.02 | 0.27 |
| ID234 | FC | 19 | 1 | $2.96 \times 10^{-3}$ | 9.244 | < 0.01 | 0.76 |
| ID235 | FC | 18 | 2 | $1.12 \times 10^{-3}$ | 9.835 | < 0.01 | 0.71 |
| ID236 | FC | 17 | 3 | $1.07 \times 10^{-3}$ | 9.928 | < 0.01 | 0.51 |
| ID237 | FC | 17 | 3 | $1.98 \times 10^{-3}$ | 9.510 | < 0.01 | 0.73 |

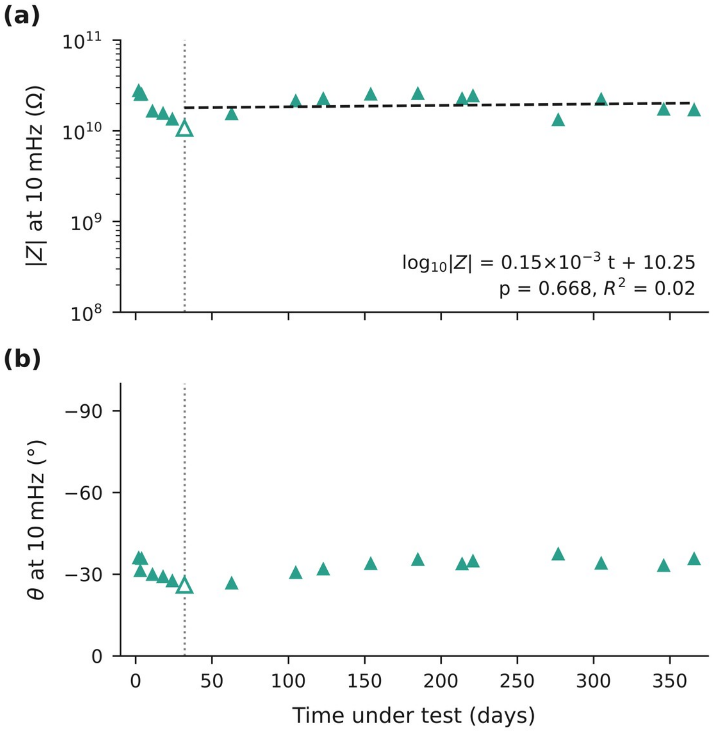


**Figure S13.** ID231 (FC): a non-significant post-minimum fit ($p = 0.67$) despite $|Z|$ remaining above $10^{10}$ Ω from about day 50. (a) $|Z|$ and (b) phase at 10 mHz; dashed line, non-significant fit.

##### S7.5. Worst-fitting equivalent-circuit spectra

Figure S14 shows the final-day spectra of the eight devices with the lowest complex $R^2$ (0.896–0.989; five FA and three FC devices). In seven of the eight, $|Z|$ was fitted with $R^2 \geq 0.997$ and the misfit was mainly in the phase. The poorest fit, ID198, shows a second relaxation below 1 Hz in addition to the phase peak near 100 Hz, and the single-channel model reproduces both only approximately.

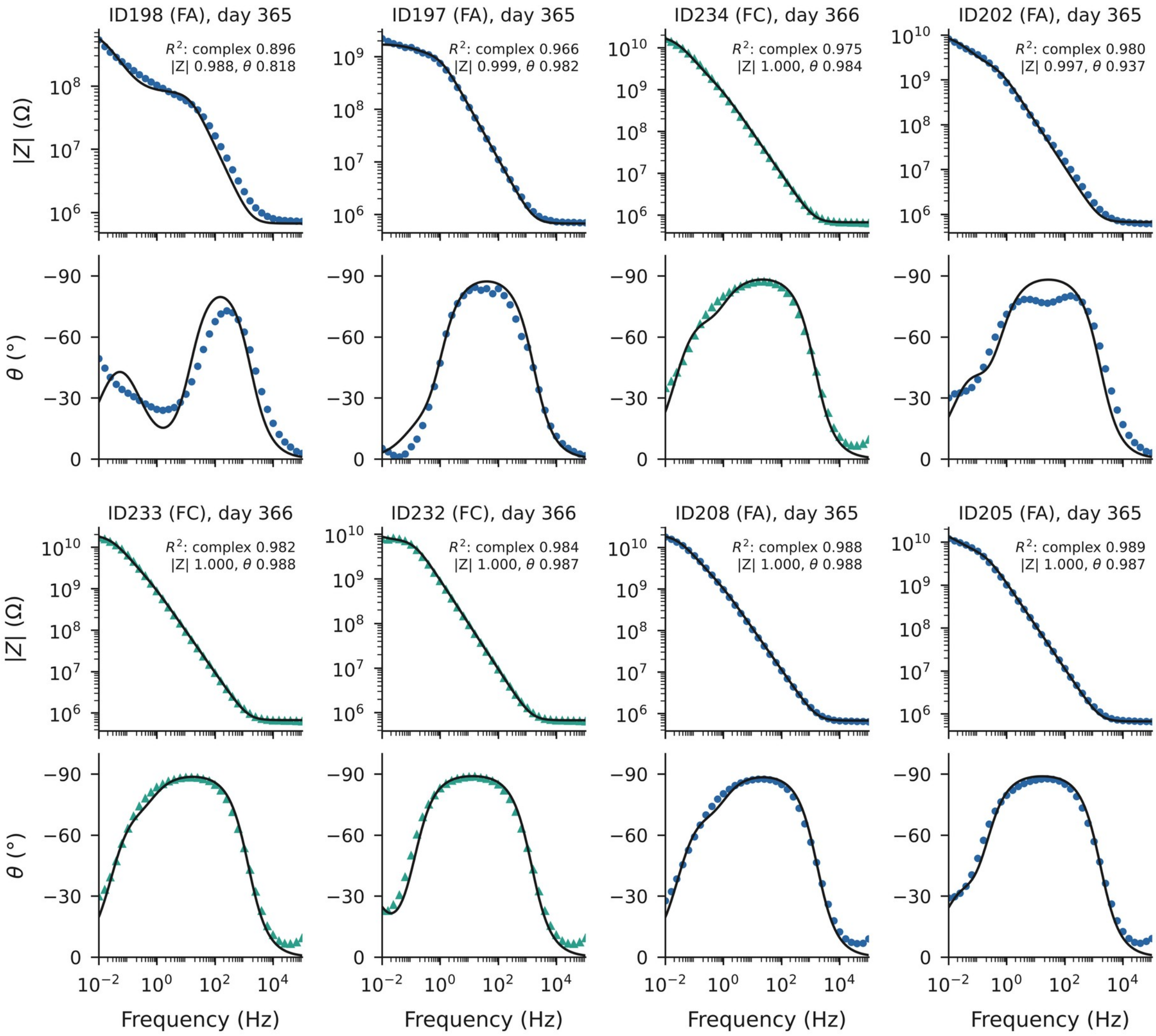


**Figure S14.** Measured (points, coloured by batch) and fitted (black line) final-day spectra for the eight devices with the lowest complex $R^2$ (0.90–0.99); $R^2$ is also given for $|Z|$ and for phase.

##### S7.6. Best-fitting equivalent-circuit spectra

For comparison, figure S15 shows the eight devices with the highest complex $R^2$ (0.996–0.999; five FB, two FC and one FA device). Across all 37 analysed devices the median complex $R^2$ was 0.993, and 28 devices had $R^2 \geq 0.99$. Because the complex $R^2$ is dominated by the low-frequency points, where $|Z|$ is largest, a high value can coexist with a visible misfit in the mid-frequency phase, as in ID200 (phase $R^2$ 0.932).

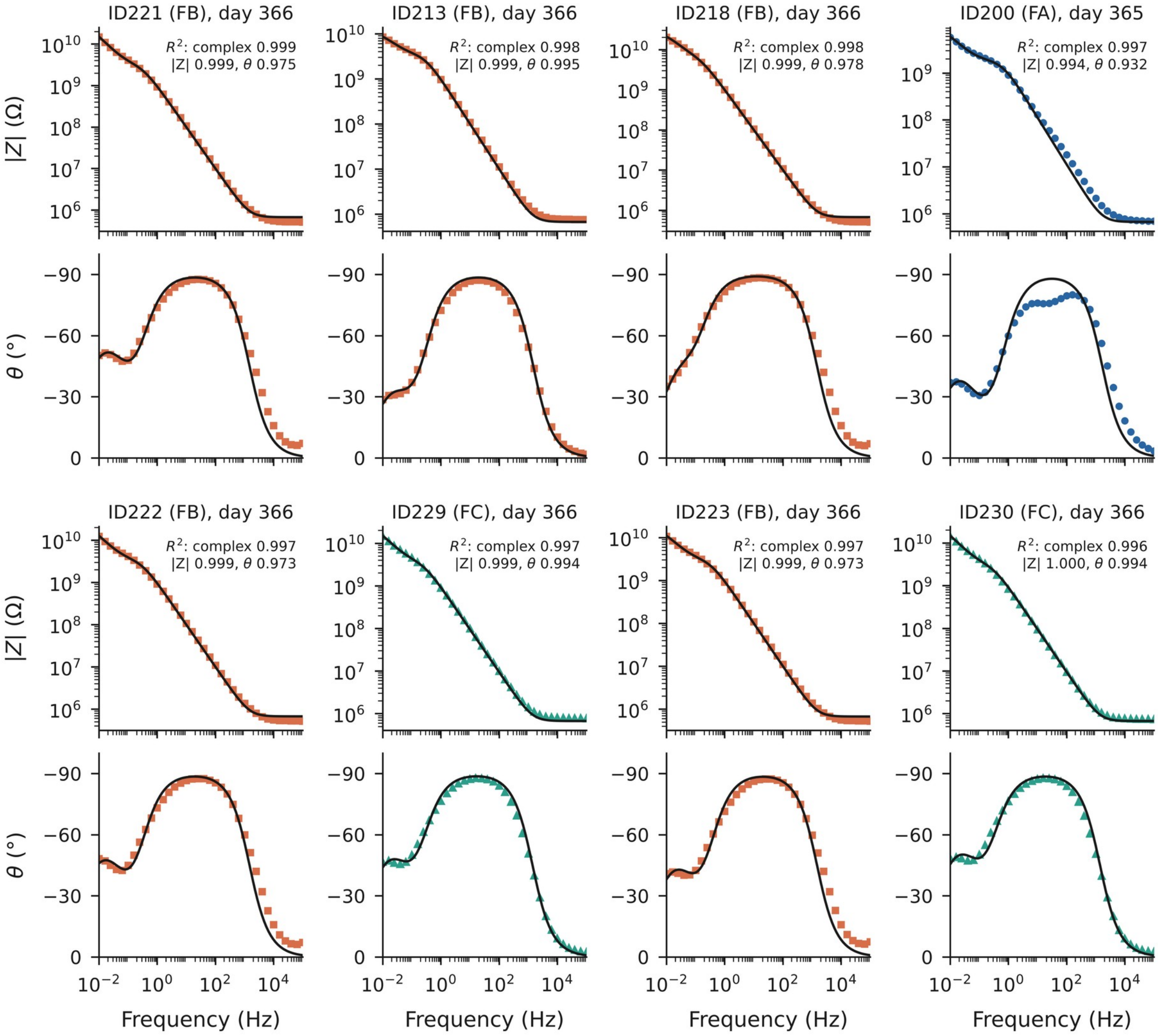


**Figure S15.** Measured (points, coloured by batch) and fitted (black line) final-day spectra for the eight devices with the highest complex $R^2$ (0.996–0.999); $R^2$ is also given for $|Z|$ and for phase.

### S8. Deep-sampled hydration time-course

This section expands on sections 2.8 and 3.7 of the main text. To resolve the first hours after immersion, which the ageing schedule under-samples, two $SiO_x$ dies from wafer W1 (dies 1.2 and 1.3; labelled ID1.2 and ID1.3) were encapsulated in the same way and measured outside the ageing apparatus, in a Faraday enclosure at room temperature, by EIS from 100 kHz to 10 mHz every 40 min. ID1.2 was immersed in deionised water and ID1.3 in PBS. Measurements were continued intermittently to about 3000 h.

The 10 mHz impedance of both devices fell with a single-exponential form $|Z|(t) = a \cdot e^{-bt} + c$ (table S13, figures S16–S18), with time constants $1/b$ of about 85 h (deionised water) and 145 h (PBS). For ID1.3 the first 20 h were better described by a faster exponential (figure S18), suggesting more than one process. After breaks in the automated sequence, the first spectra of each new run on ID1.2 began below the trend and then rejoined it, which may be a start-up artefact.

These time constants are much longer than the time expected for water to diffuse through the ≈ 0.5 mm silicone layer. Treating the silicone as a slab, the first term of the Fickian solution gives a decay rate $b = \pi^2 D/4L^2$; the fitted rates imply $D \approx 3 \times 10^{-9}$ $cm^2$ $s^{-1}$, roughly 300 times lower than reported for unfilled addition-cured silicone ($\approx 10^{-6}$ $cm^2$ $s^{-1}$) [Riggs et al. 1997]. The early impedance fall is therefore unlikely to be limited by transport through the bulk silicone, and more likely reflects a slower process at the interface. With one device per medium, at room temperature, these results are preliminary.

**Table S13.** Single-exponential fits $|Z|_{10\ mHz}(t) = a \cdot e^{-bt} + c$.

| Device | Medium | a (Ω) | b ($h^{-1}$) | c (Ω) | 1/b (h) | $R^2$ | RMSE (Ω) |
|---|---|---|---|---|---|---|---|
| ID1.2 | Deionised water | $9.14 \times 10^{10}$ | $1.18 \times 10^{-2}$ | $1.33 \times 10^{10}$ | 85 | 0.998 | $1.15 \times 10^{9}$ |
| ID1.3 | PBS | $6.38 \times 10^{10}$ | $6.92 \times 10^{-3}$ | $2.59 \times 10^{10}$ | 145 | 0.991 | $1.92 \times 10^{9}$ |

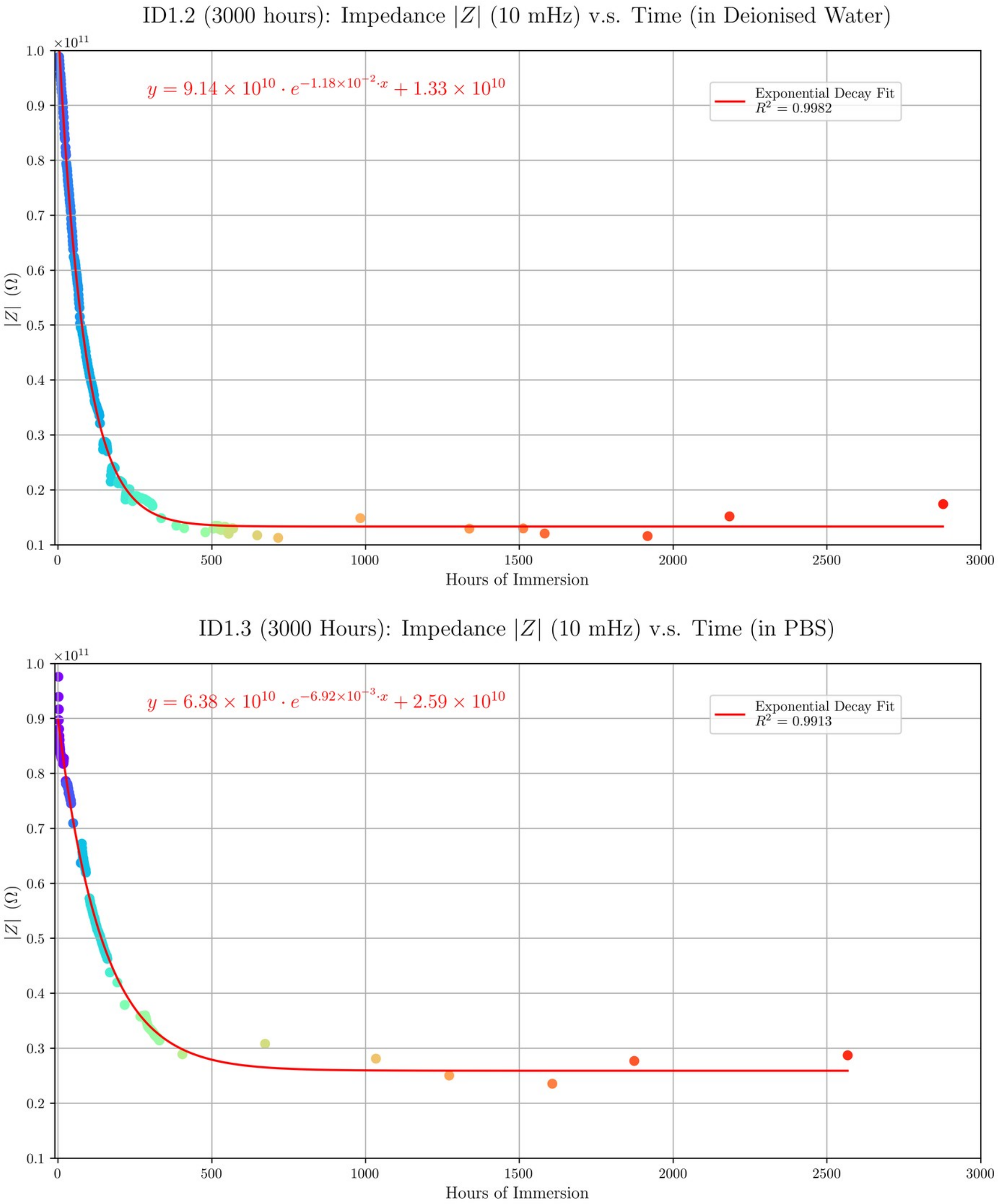


**Figure S16.** $|Z|$ at 10 mHz over about 3000 h for (a) ID1.2 in deionised water and (b) ID1.3 in PBS, with single-exponential fits (red). Colour indicates the measurement run. (Reproduced from Shah Idil 2025, figure 4.20.)

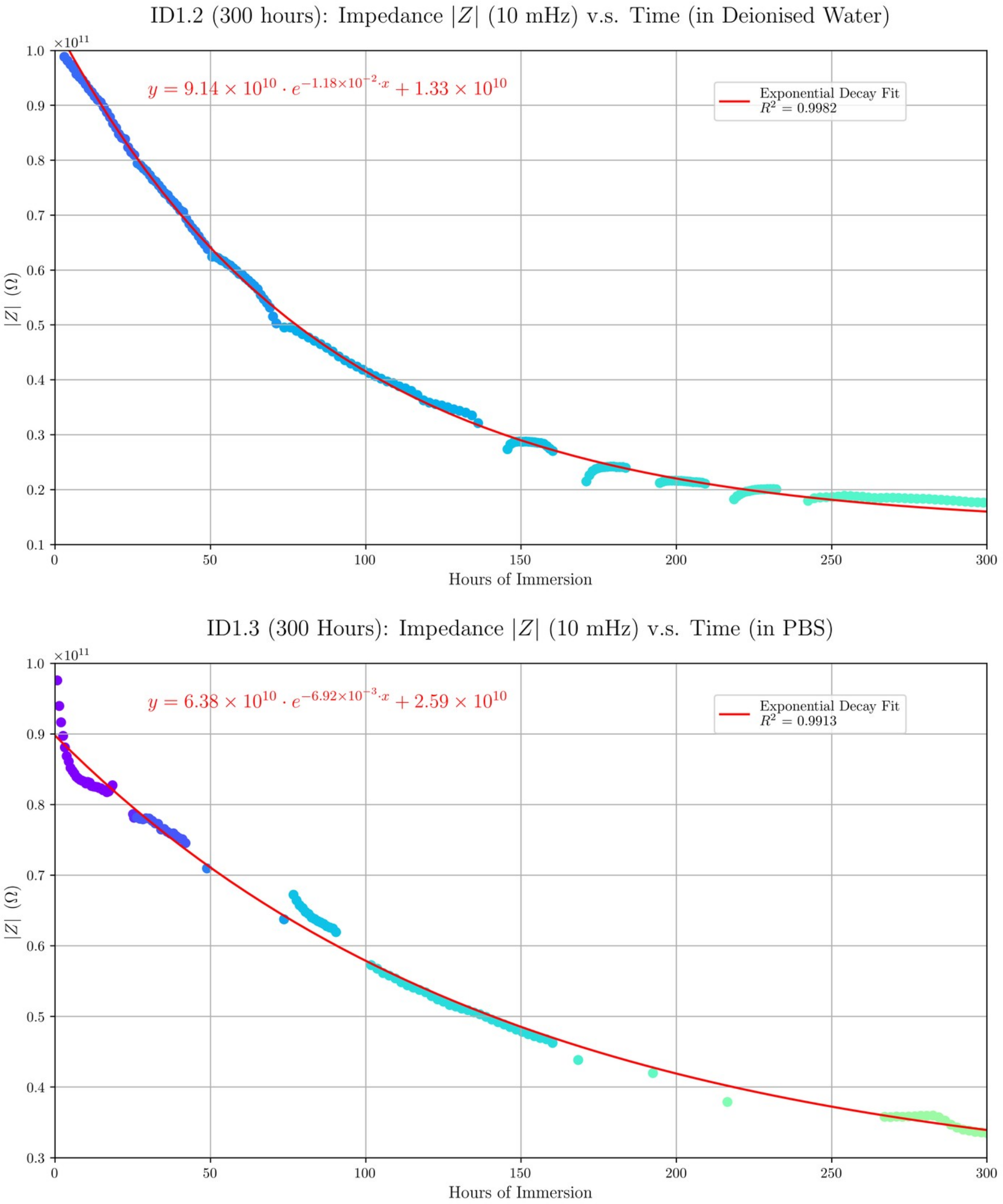



**Figure S17.** The first 300 h of the data in figure S16 for (a) ID1.2 and (b) ID1.3, showing the deep-sampled runs. (Reproduced from Shah Idil 2025, figure 4.21.)

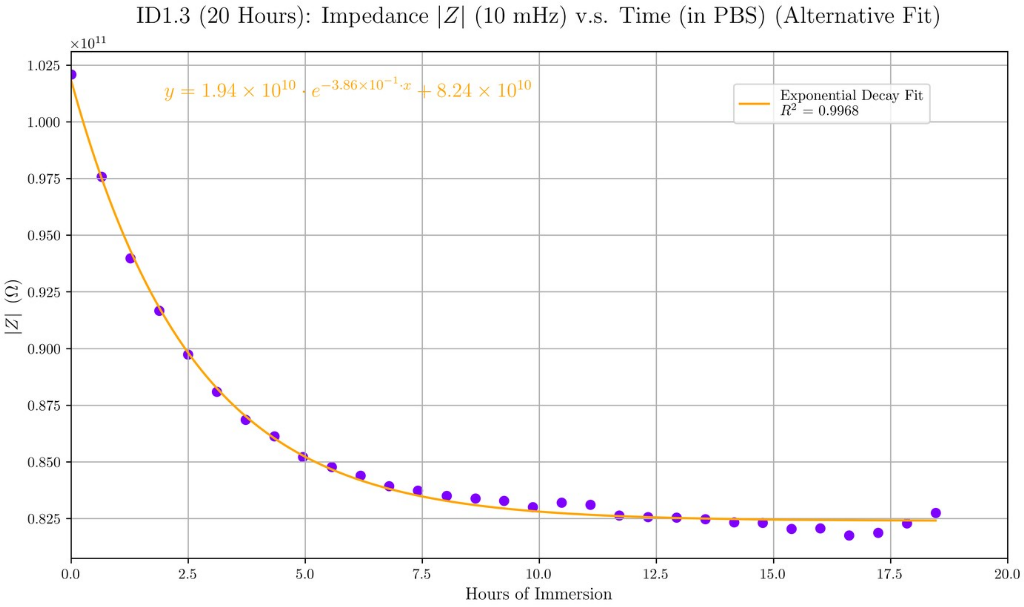


**Figure S18.** The first 20 h of ID1.3 (PBS) fitted separately, showing a faster initial decay. (Reproduced from Shah Idil 2025, figure 4.22.)

### S9. Bulk resistivity of MED-6015, dry and after immersion

Five discs of MED-6015 (10:1 by mass, vortex-mixed, vacuum-degassed, cured at 150 °C for 15 min, 5 mm thick, cast in 3D-printed moulds) were measured between guarded aluminium electrodes made to the geometry of ASTM D257 (measuring electrode $D_1$ = 38 mm, guard gap 3 mm, effective area 13.2 $cm^2$), with the measuring, guard and counter electrodes connected to the working, shield and counter terminals of the potentiostat (figure S19). EIS (50 mV, 10 mHz–100 kHz, five points per decade) was recorded inside a Faraday enclosure, first after cooling from cure and then after 24 h immersion in deionised water at room temperature, with the discs patted dry before measurement.

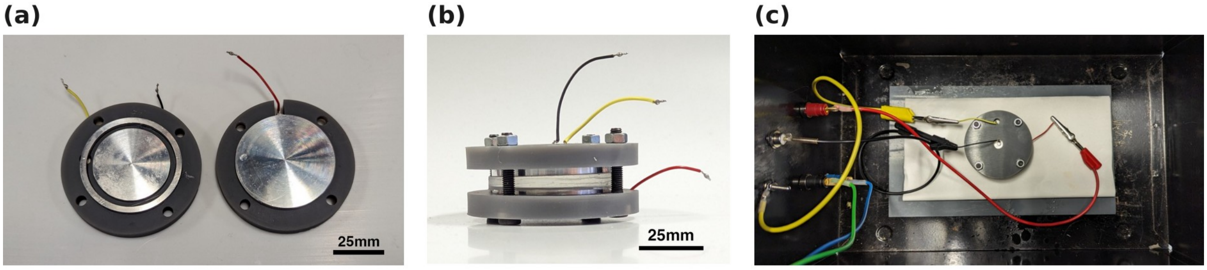



**Figure S19.** Bulk-resistivity apparatus. (a) The aluminium disc electrodes in the 3D-printed holder: the measuring electrode inside its guard ring (left; black and yellow leads) and the counter electrode (right; red lead). (b) The assembled holder with a MED-6015 disc clamped between the two halves; the leads go to the WE (black), SH (yellow) and CE (red) terminals, and the clamping bolts are insulated from the electrodes. (c) The holder connected inside the Faraday enclosure. (Reproduced from Shah Idil 2025, figures 6.5–6.7.)

At 10 mHz the impedance did not differ between states (table S14; paired t-test $p = 0.74$). The response at 10 mHz was not purely resistive (mean phase −37° dry and −47° wet), so a DC volume resistivity can only be estimated approximately: extrapolating from the frequency at which the phase reached −45° gave about $1.3 \times 10^{13}$ Ω cm dry and $3.5 \times 10^{13}$ Ω cm wet, below the supplier's value of $2.4 \times 10^{14}$ Ω cm. These values should be treated as lower bounds; a dedicated resistivity fixture would be needed for an accurate value.

**Table S14.** $|Z|$ at 10 mHz of the five MED-6015 discs (Ω).

| State | Disc 1 | Disc 2 | Disc 3 | Disc 4 | Disc 5 | Mean ± SD |
|---|---|---|---|---|---|---|
| Dry | $2.82 \times 10^{11}$ | $1.05 \times 10^{12}$ | $1.62 \times 10^{12}$ | $1.84 \times 10^{11}$ | $2.09 \times 10^{11}$ | $(6.7 \pm 6.4) \times 10^{11}$ |
| After 24 h in water | $1.01 \times 10^{12}$ | $6.12 \times 10^{11}$ | $3.56 \times 10^{11}$ | $8.97 \times 10^{11}$ | $1.25 \times 10^{12}$ | $(8.3 \pm 3.5) \times 10^{11}$ |

The discs were measured as a stack in the same order dry and wet, so the values are paired as listed.

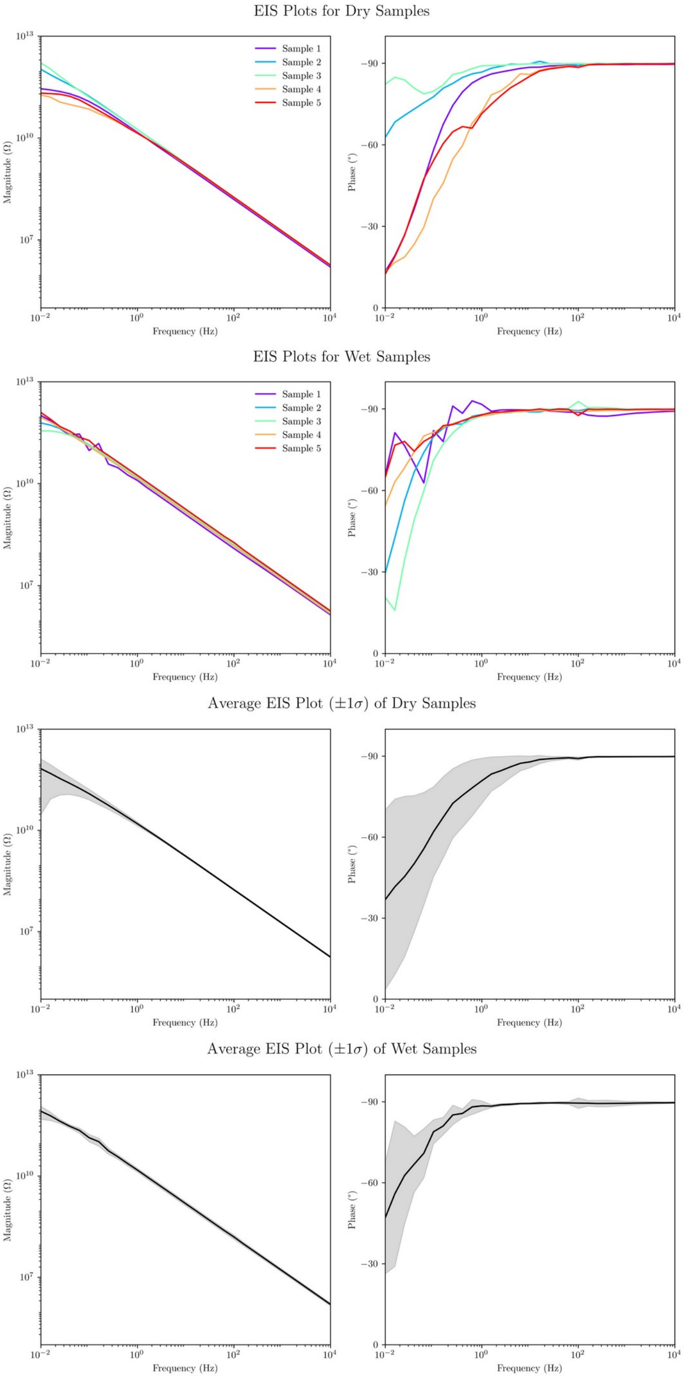


**Figure S20.** Impedance spectra of the MED-6015 discs: individual dry and wet spectra (top two rows) and mean ± 1 SD for each state (bottom two rows). (Reproduced from Shah Idil 2025, figure 6.8.)

### S10. Impedance spectra and 10 mHz trajectories of every device

Each figure shows one device: (a, b) the spectra on every measurement day, shaded light to dark from day 0 to day 366, with the mean spectrum of the batch control (dashed); (c, d) $|Z|$ and $\theta$ at 10 mHz against time (open marker, minimum; dotted line, start of the post-minimum period; black line, log-linear fit, dashed where not significant). Days excluded from the analysis (table S5) are not shown, except for ID219 and ID220, which are shown in full. Every page uses the same axes: phase from 30° to −90°, and $|Z|$ at 10 mHz from $10^8$ to $10^{11}$ Ω (to $10^{12}$ Ω for ID220). Of the 26,676 phase readings plotted, 40 (0.15%) fall outside the phase range, 18 of them from the failed device ID219.

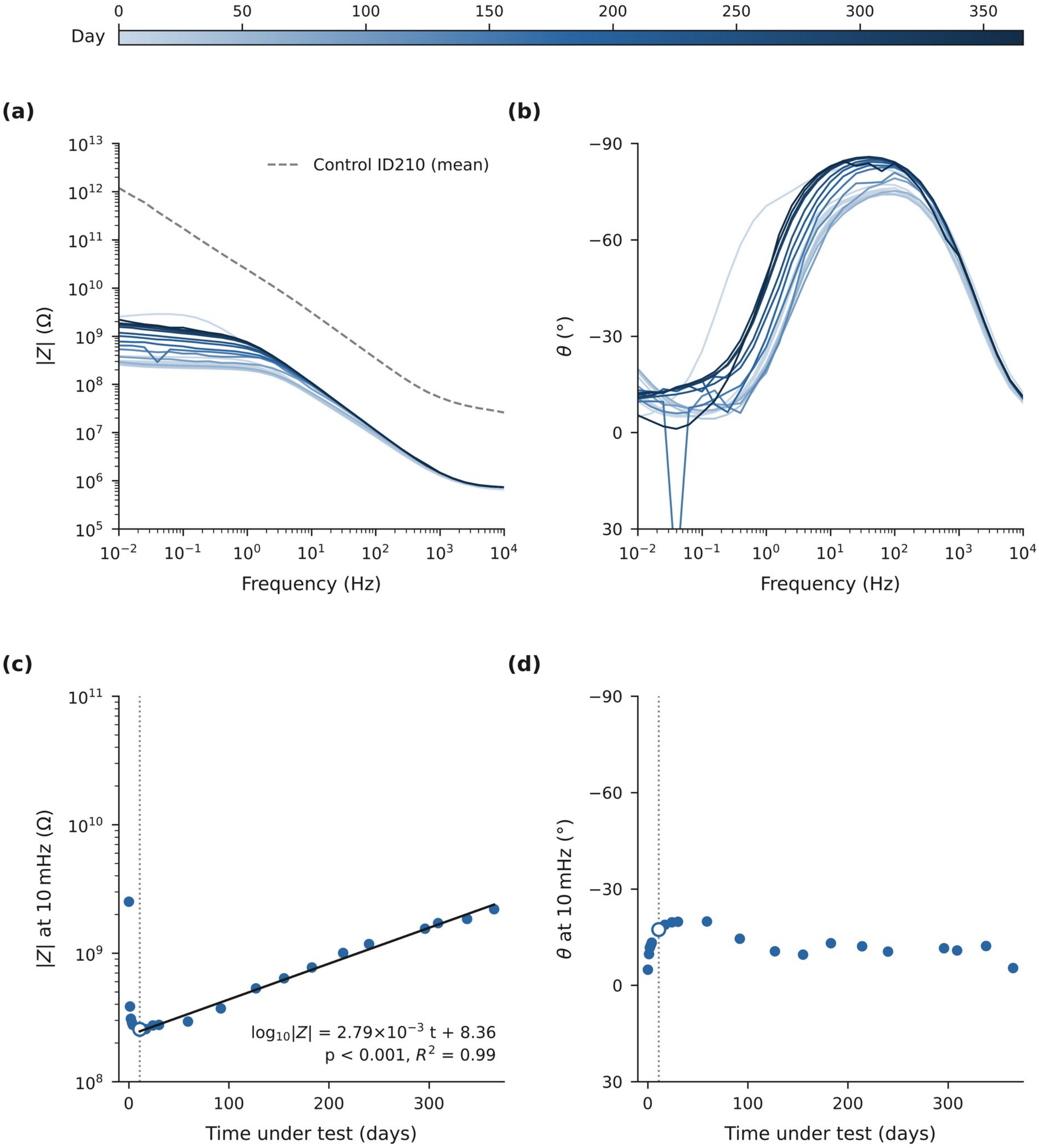


**Figure S21.** ID197 (FA, $SiO_x$; die W1_2.3).

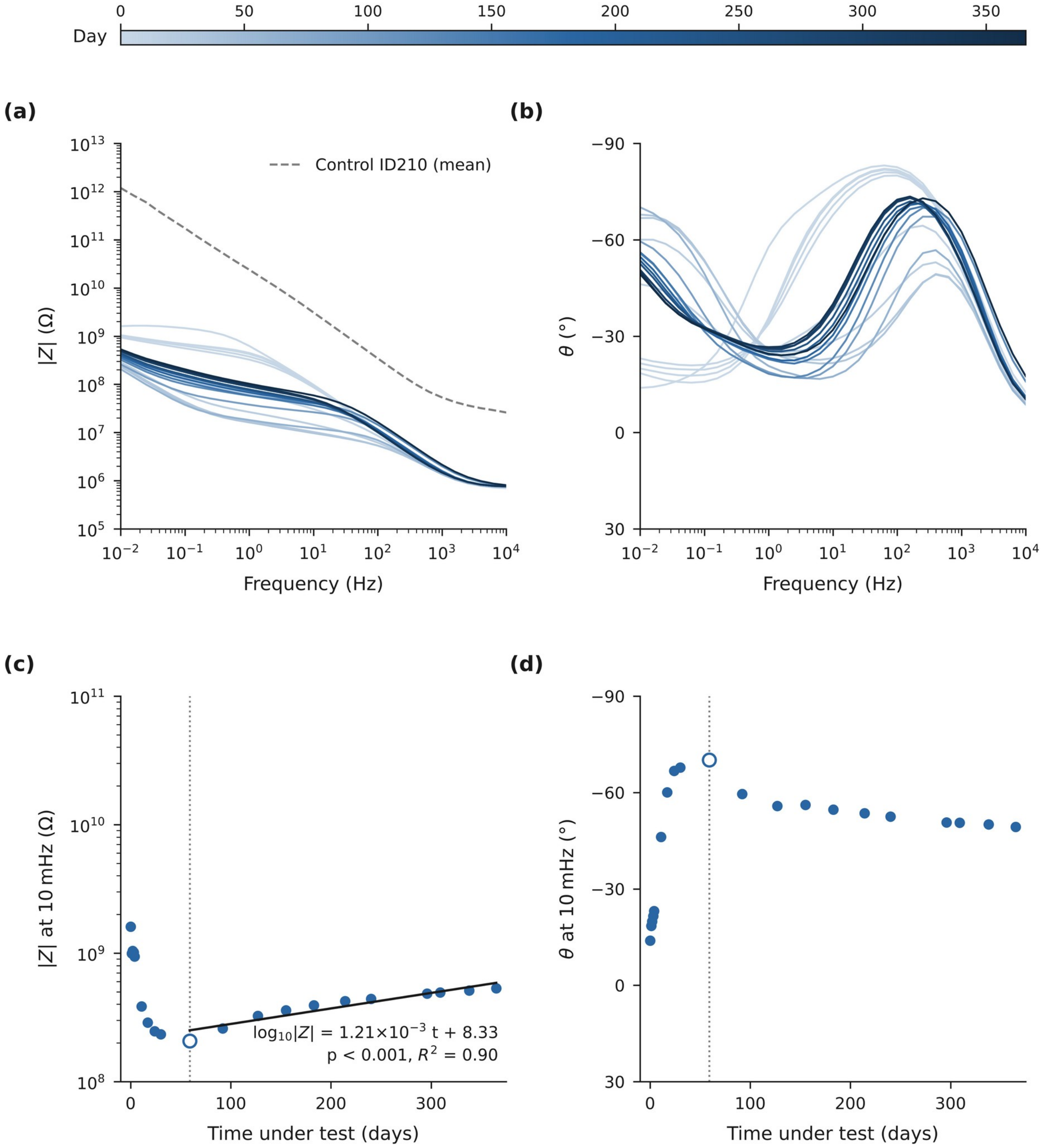


**Figure S22.** ID198 (FA, $SiO_x$; die W1_1.4).

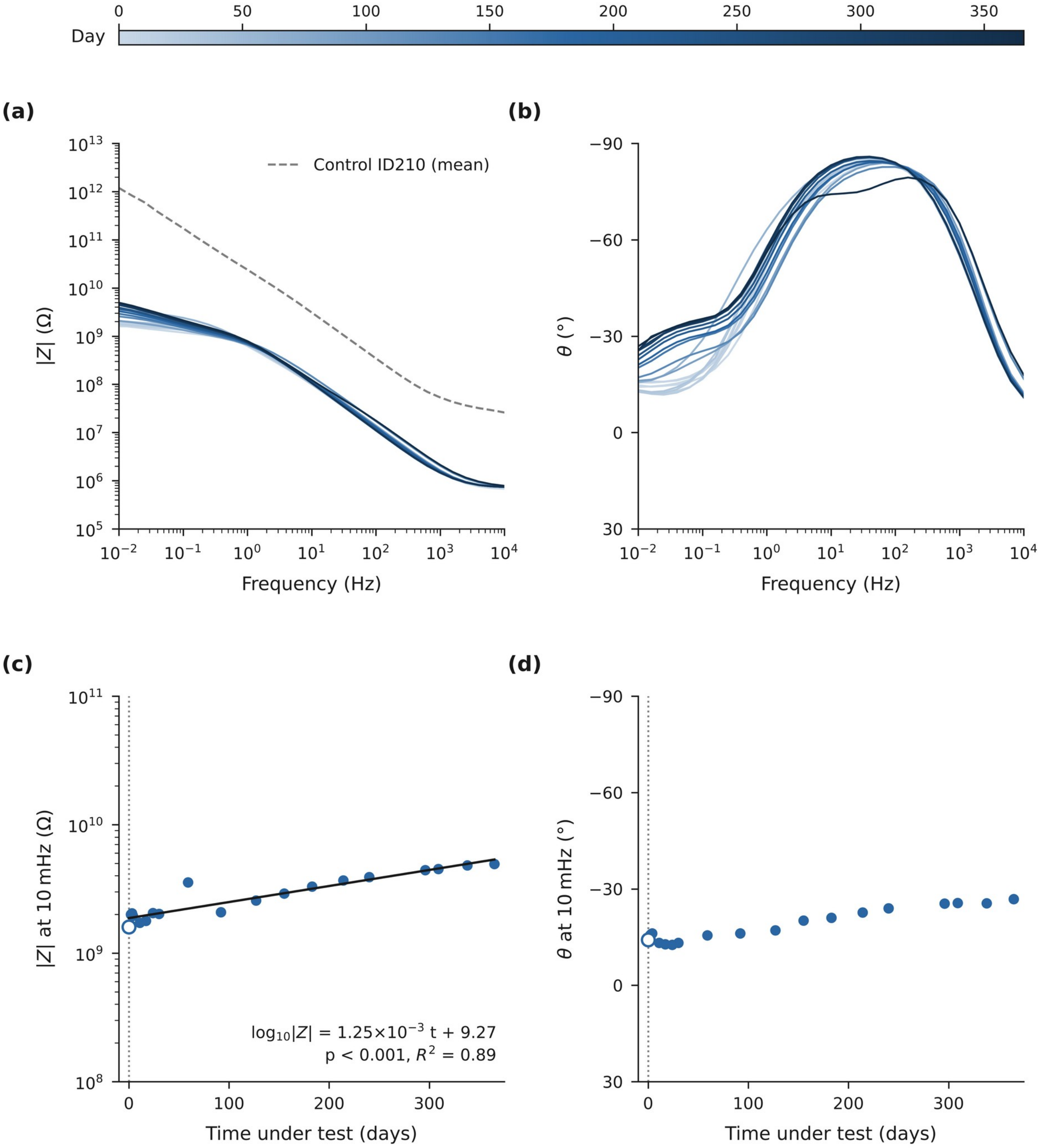


**Figure S23.** ID199 (FA, $SiO_x$; die W1_1.5).

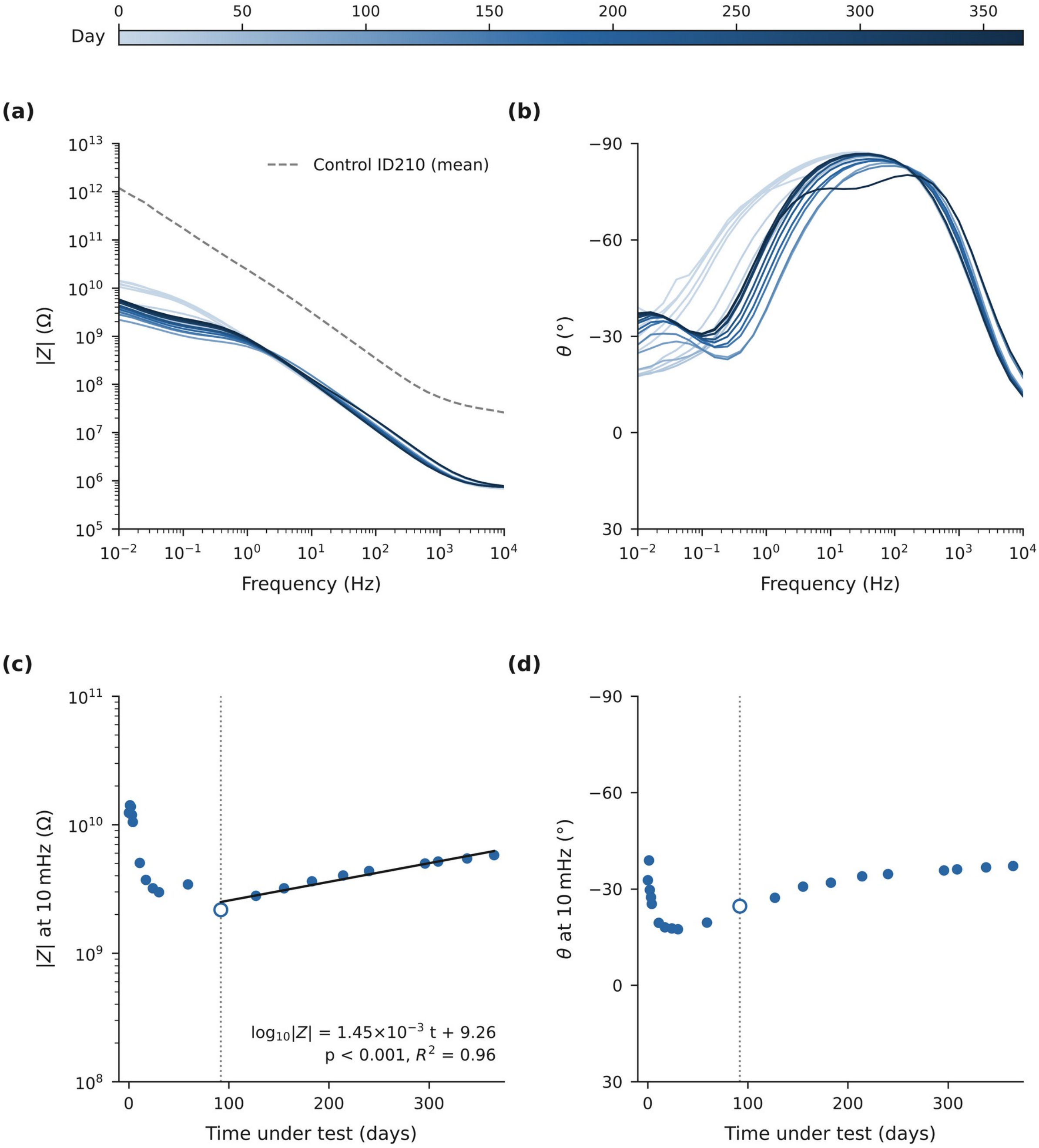


**Figure S24.** ID200 (FA, $SiO_x$; die W1_1.6).

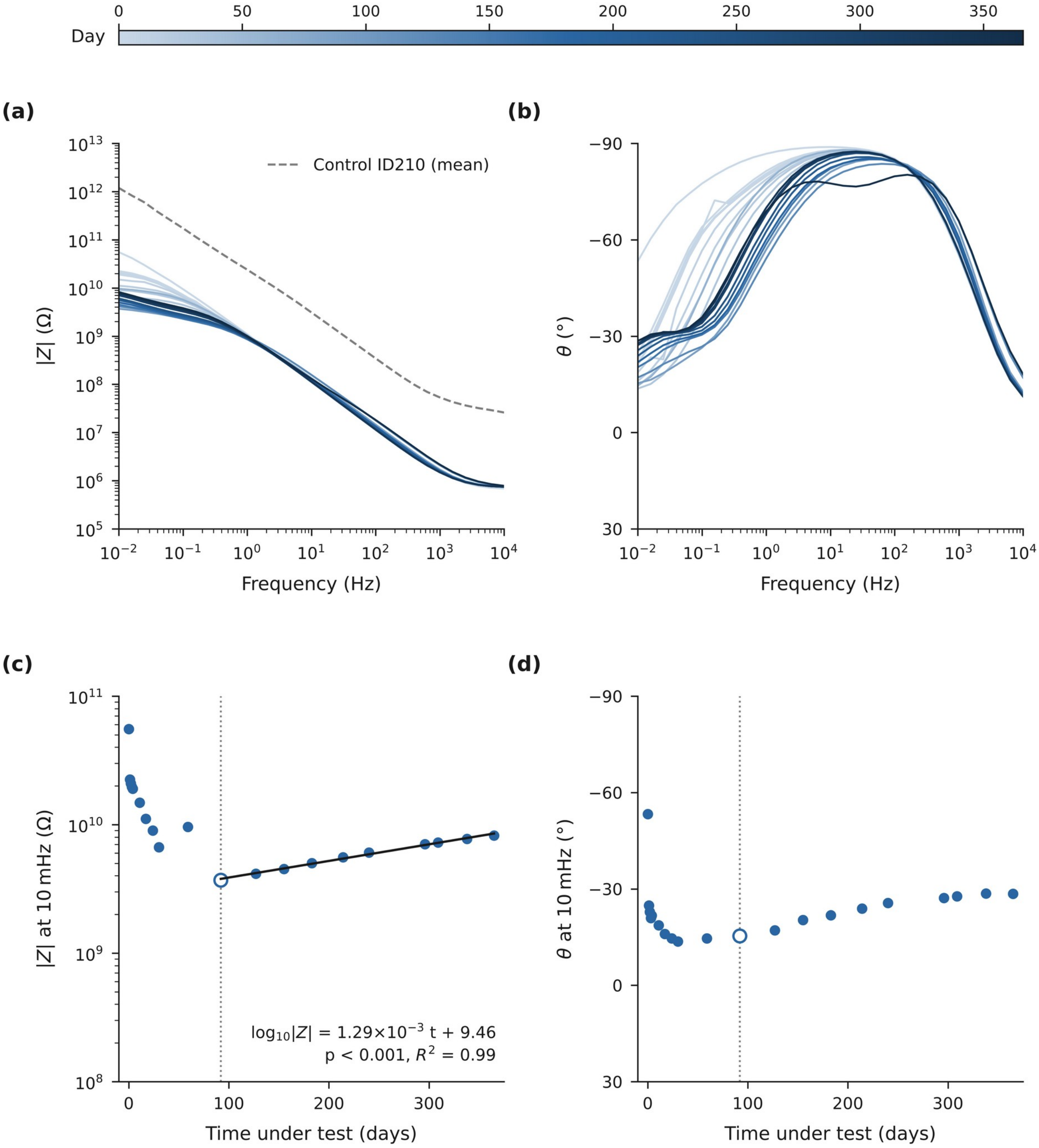


**Figure S25.** ID201 (FA, $SiO_x$; die W1_1.7).

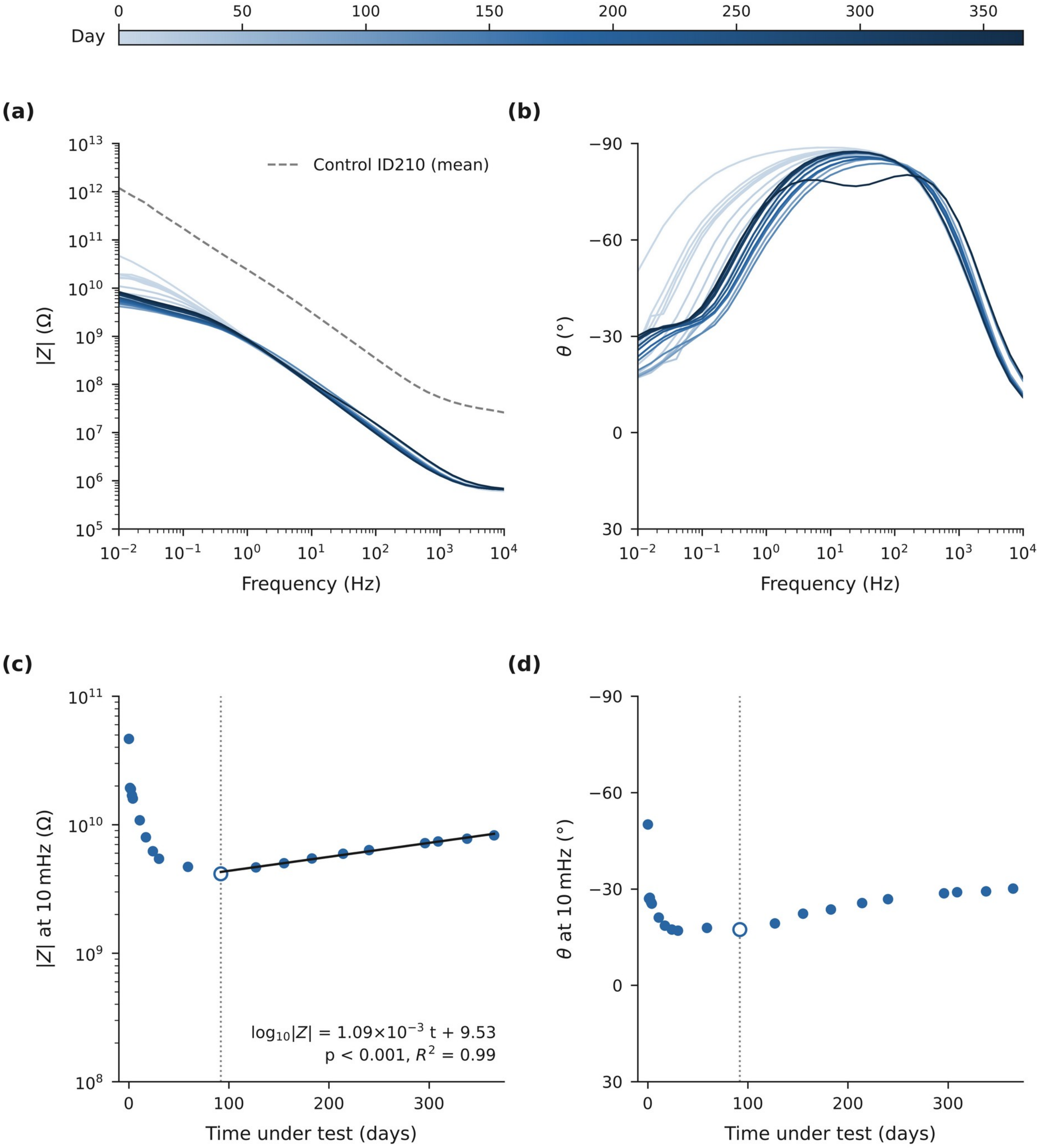


**Figure S26.** ID202 (FA, $SiO_x$; die W1_1.8).

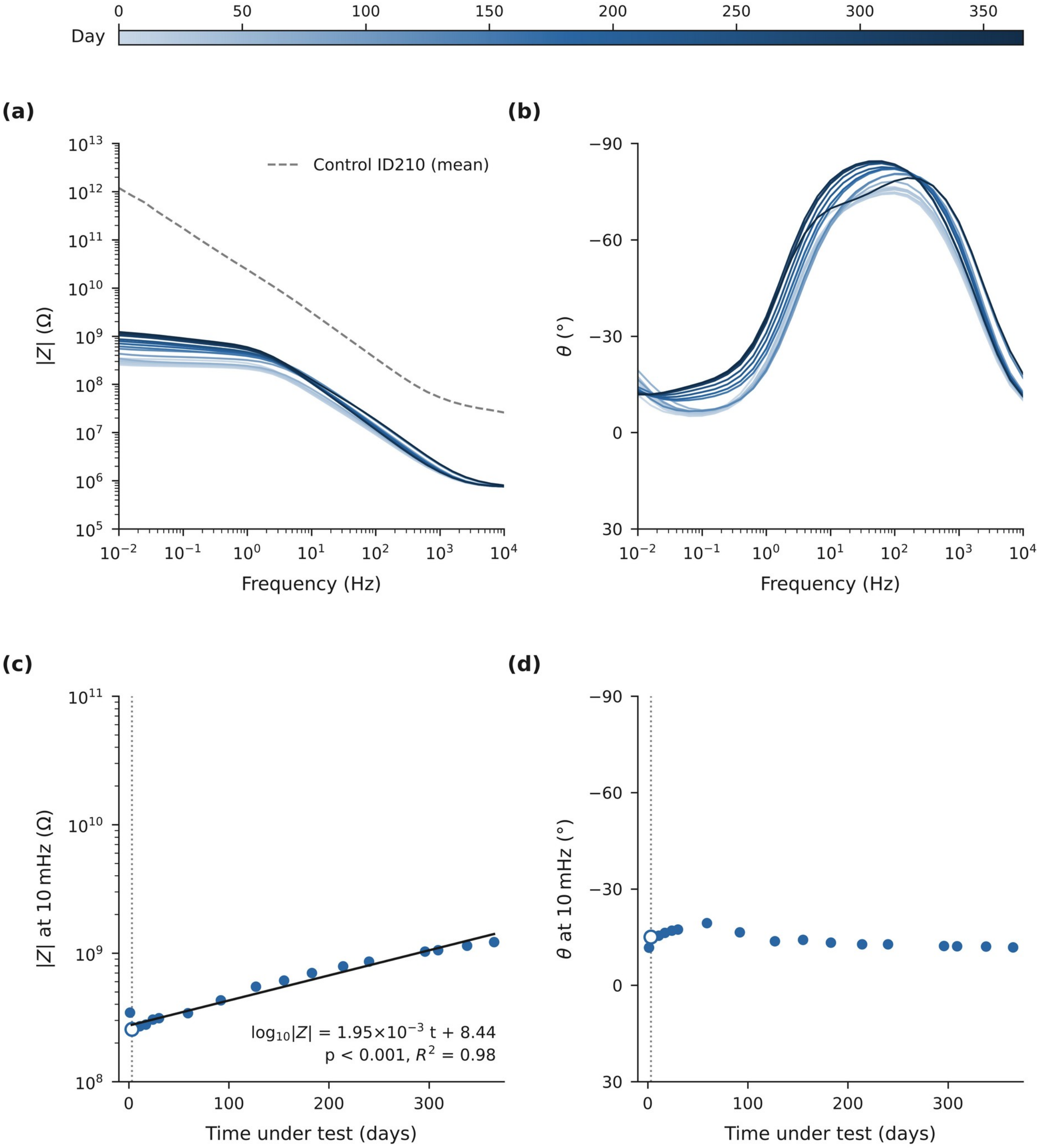


**Figure S27.** ID203 (FA, $SiO_x$; die W1_2.6). Replacement device (from day 1).

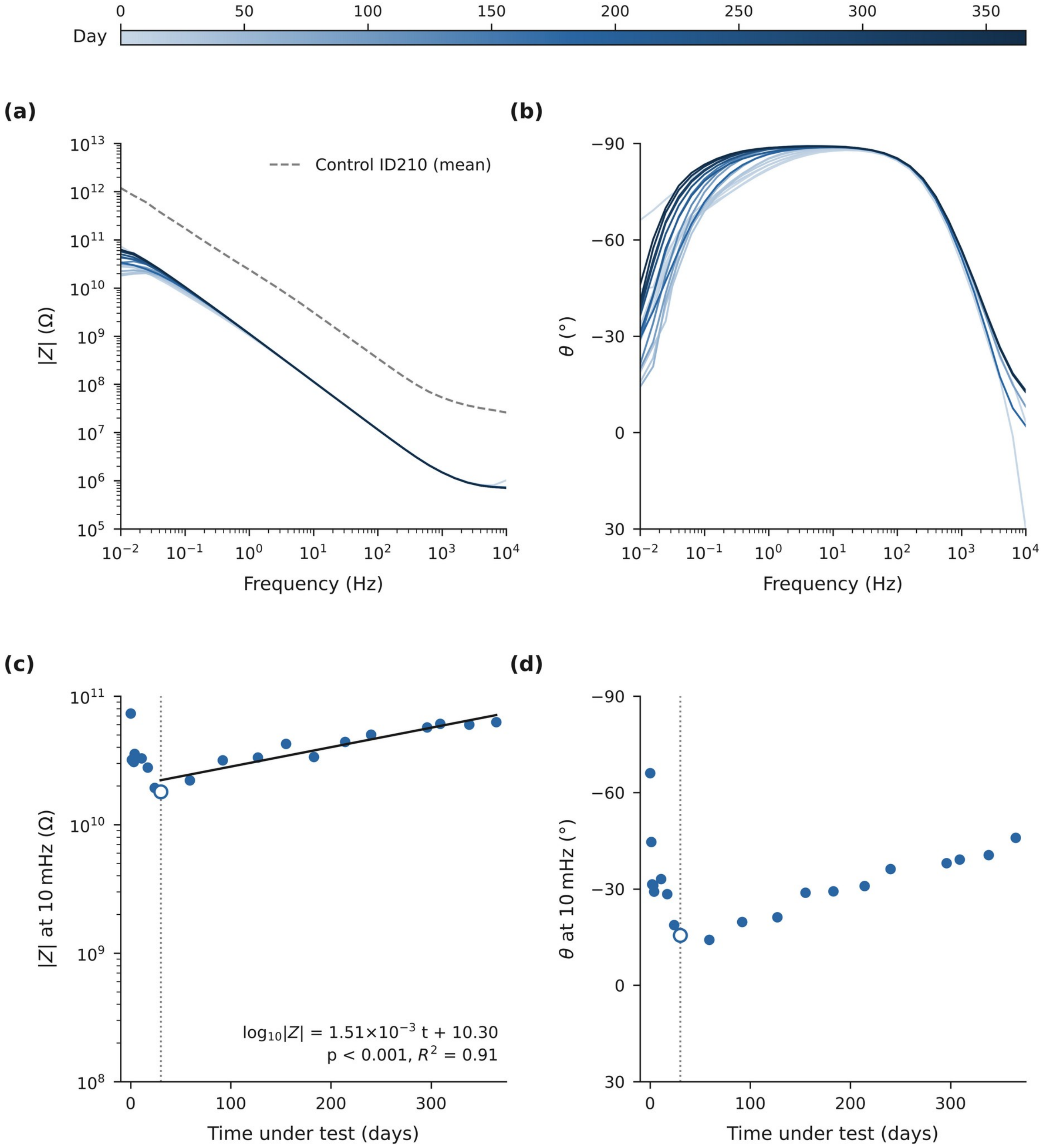


**Figure S28.** ID204 (FA, $SiO_x$; die W1_1.10).

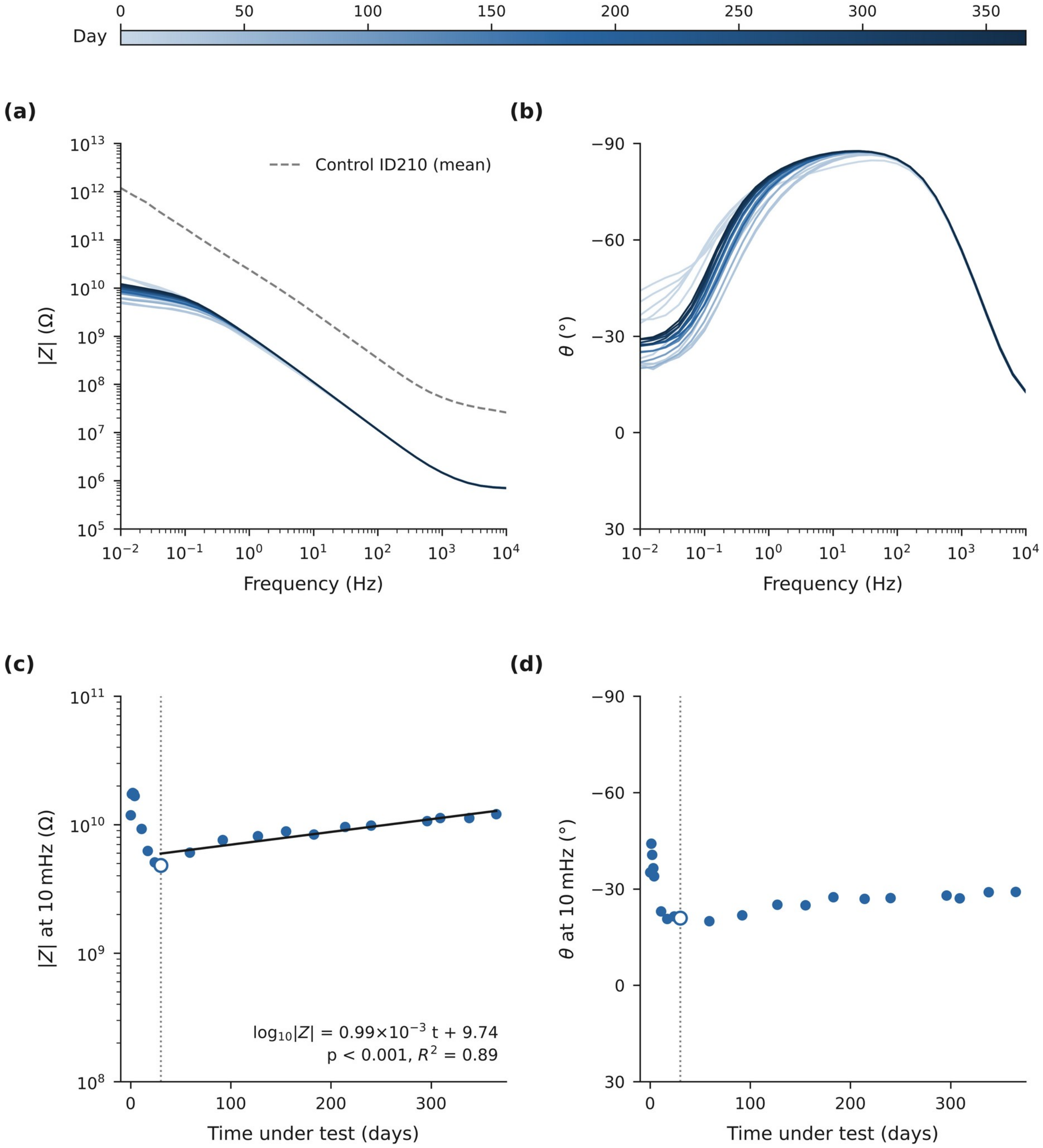


**Figure S29.** ID205 (FA, $SiO_x$; die W1_1.11).

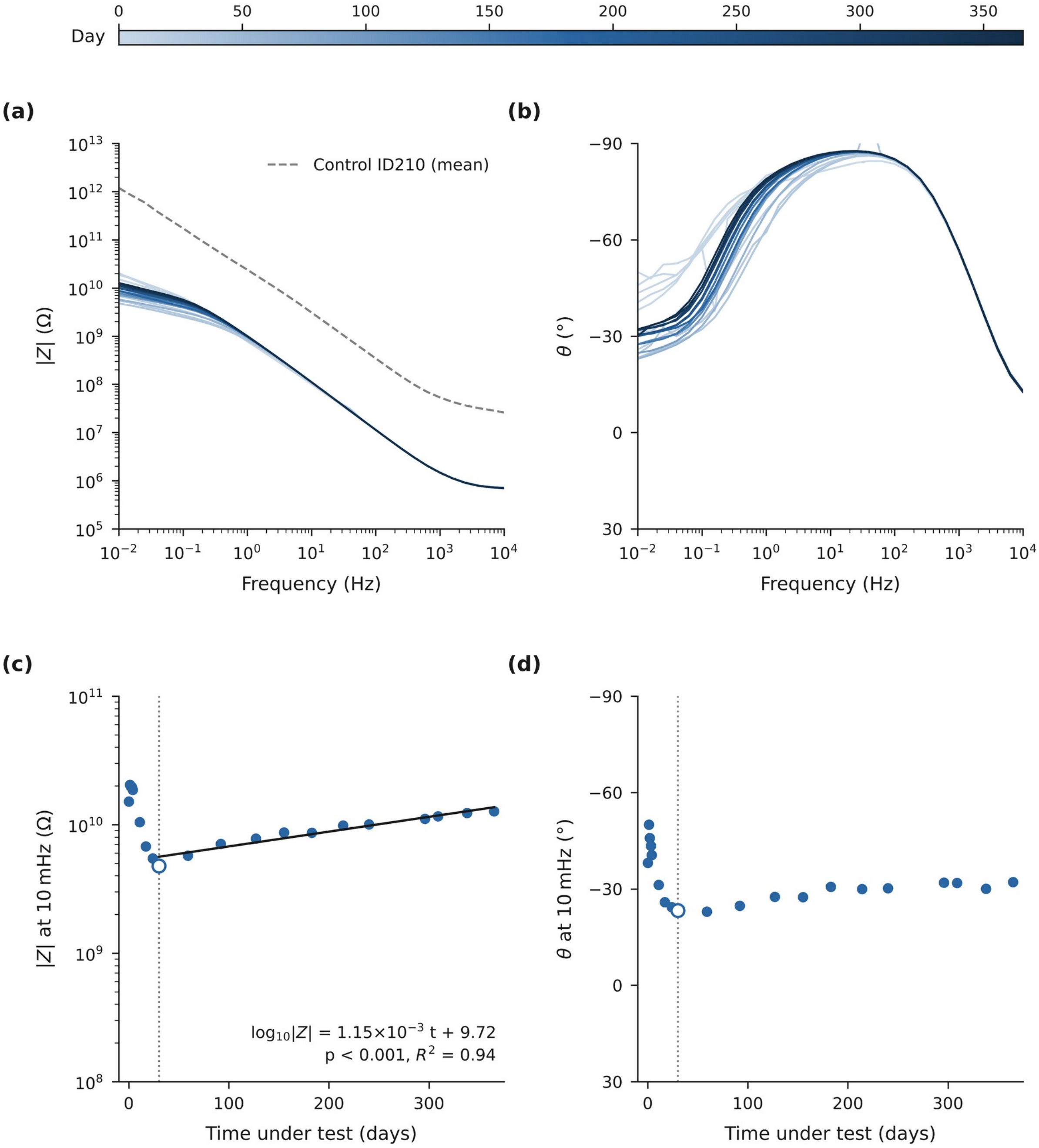


**Figure S30.** ID206 (FA, $SiO_x$; die W1_1.12).

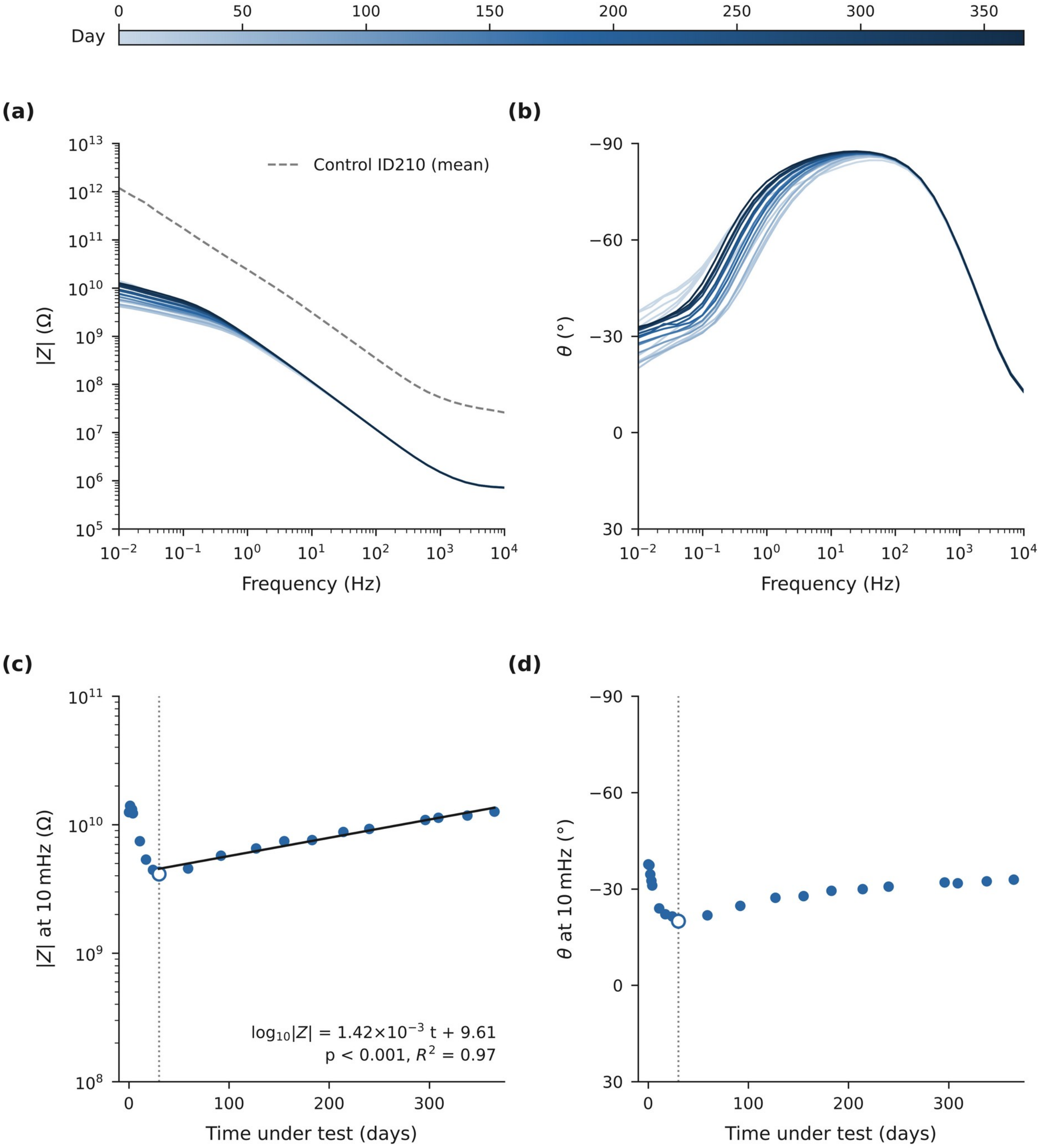


**Figure S31.** ID207 (FA, $SiO_x$; die W1_1.13).

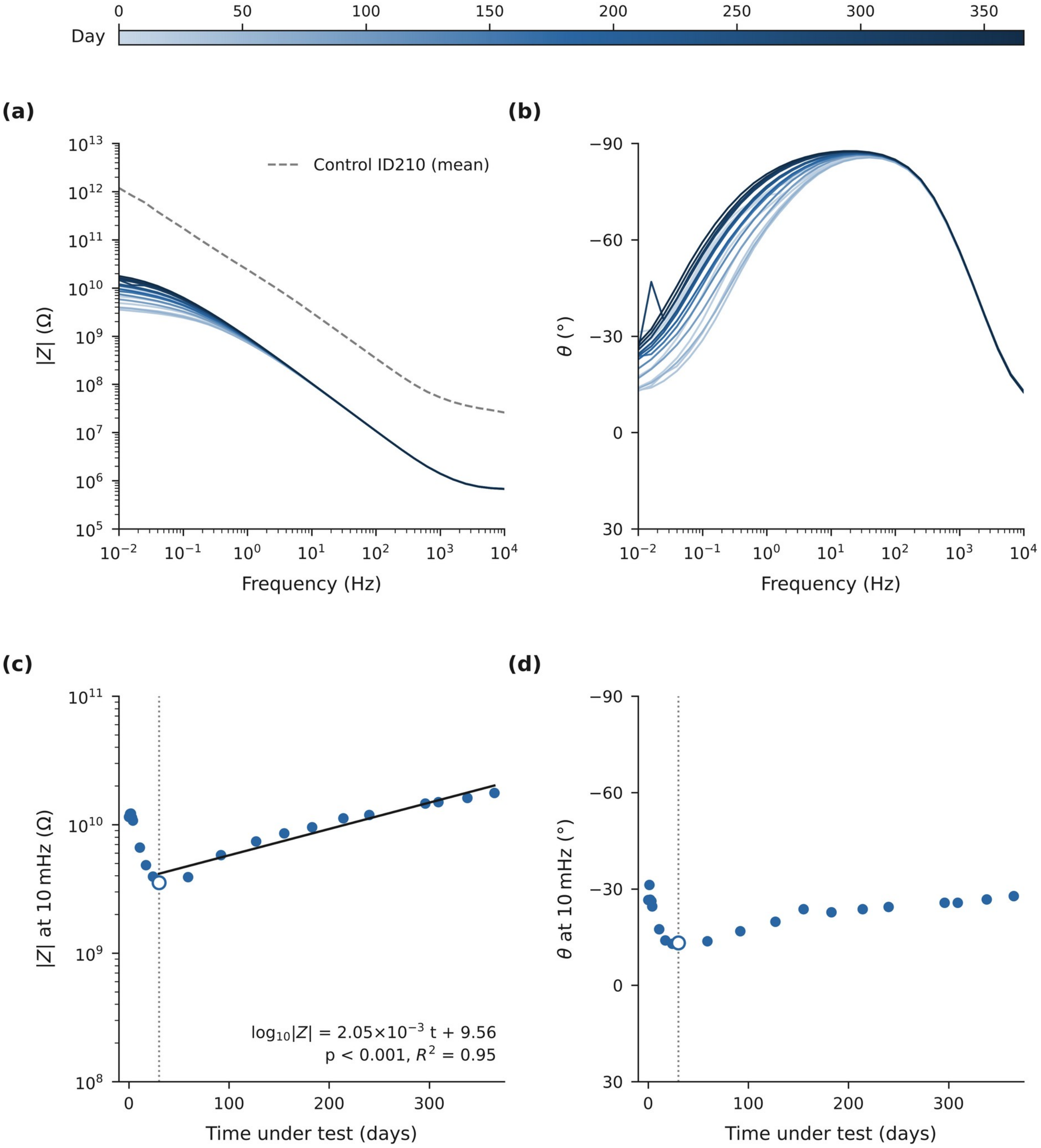


**Figure S32.** ID208 (FA, $SiO_x$; die W1_2.1).

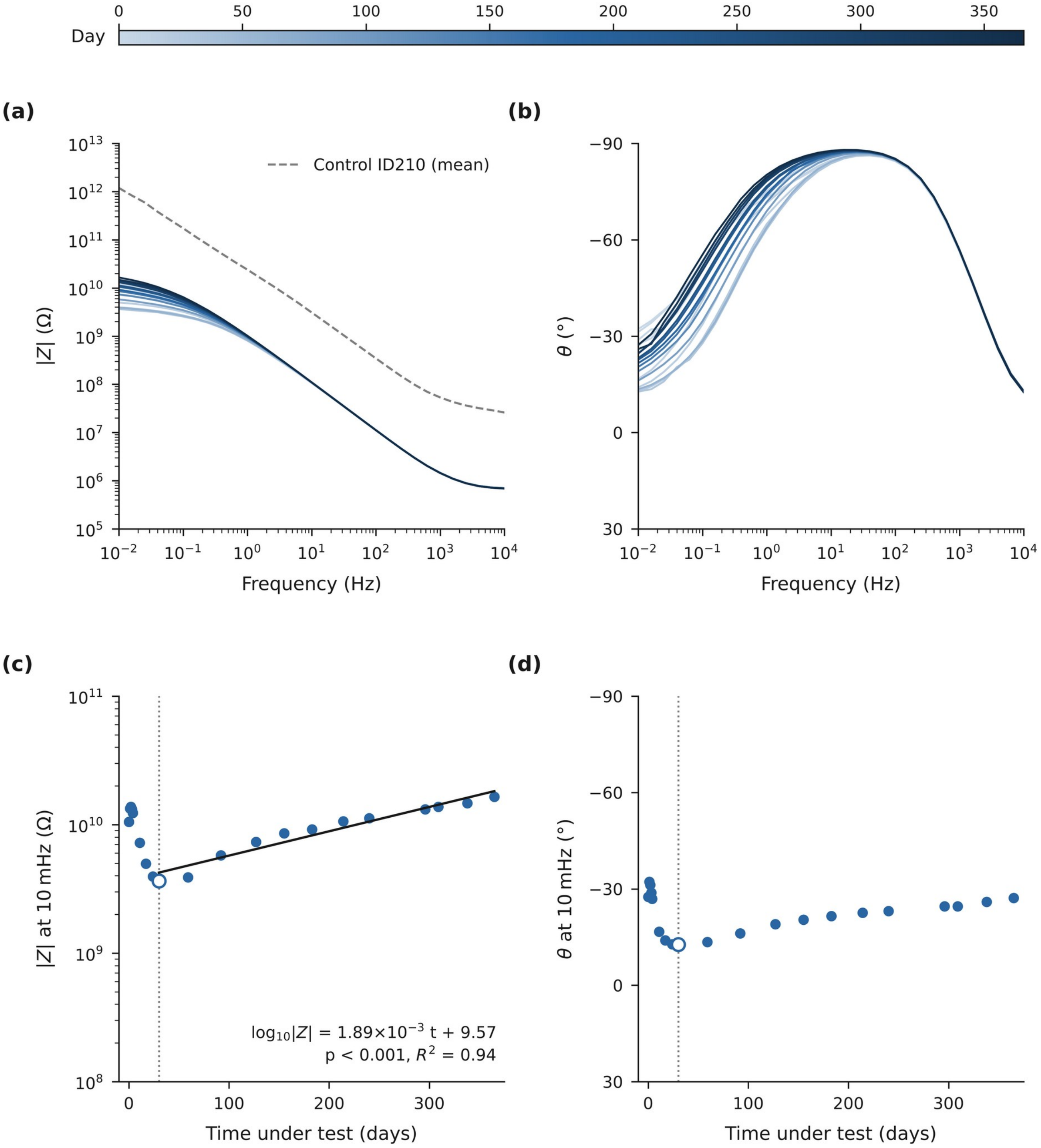


**Figure S33.** ID209 (FA, $SiO_x$; die W1_2.2).

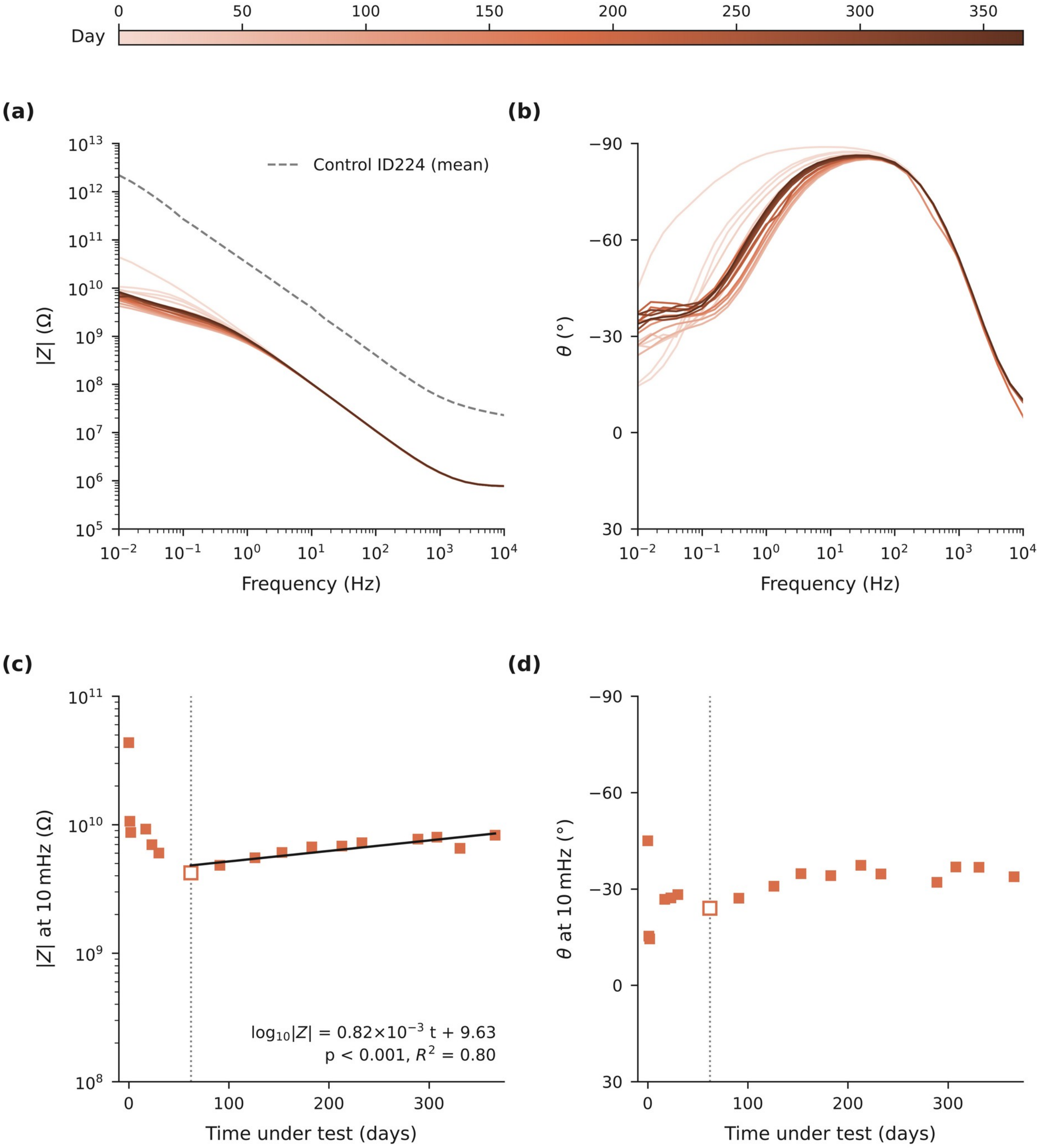


**Figure S34.** ID211 (FB, $SiO_xN_y$; die W3_1.1).

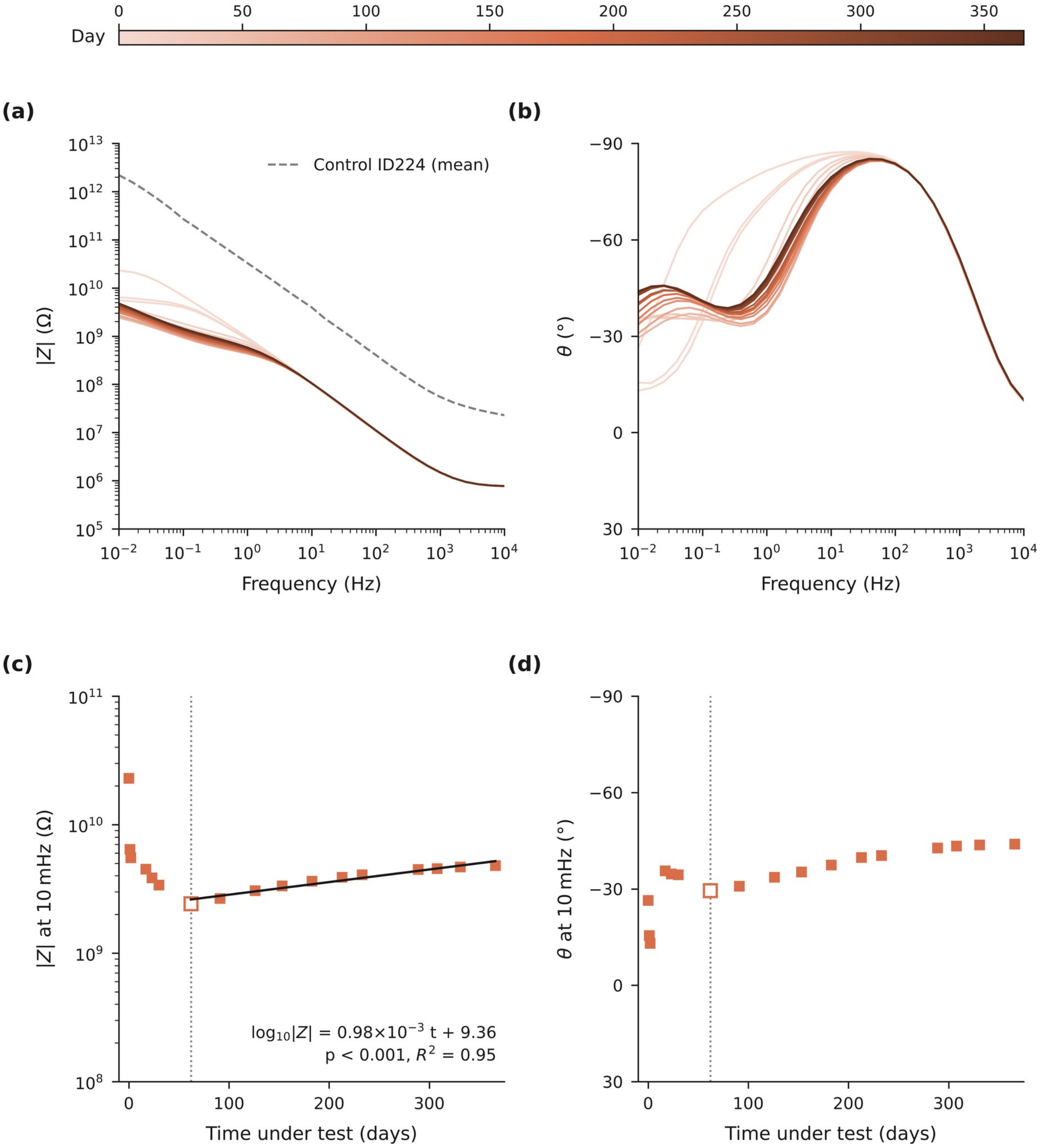


**Figure S35.** ID212 (FB, $SiO_xN_y$; die W3_1.2).

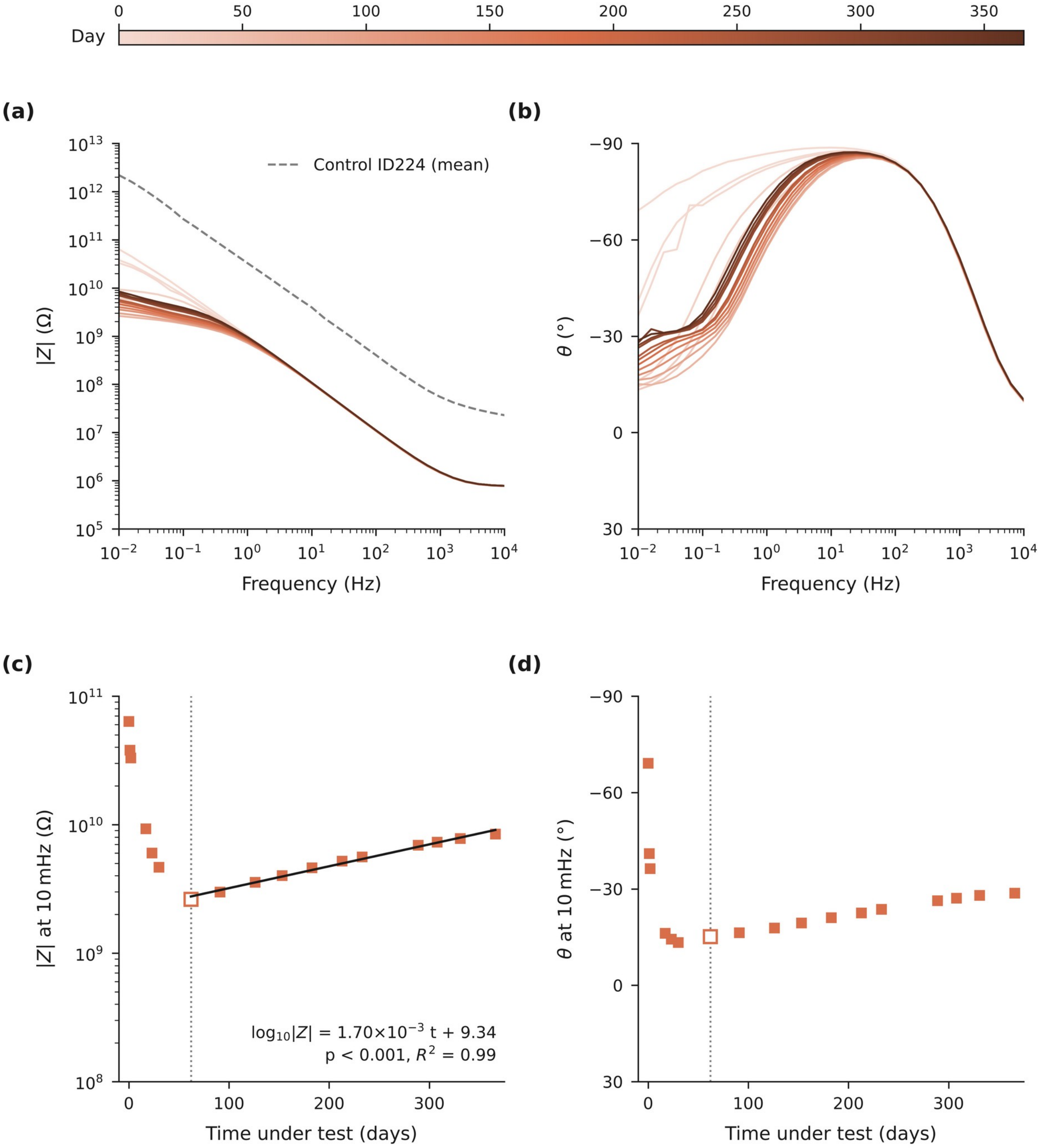


**Figure S36.** ID213 (FB, $SiO_xN_y$; die W3_1.3).

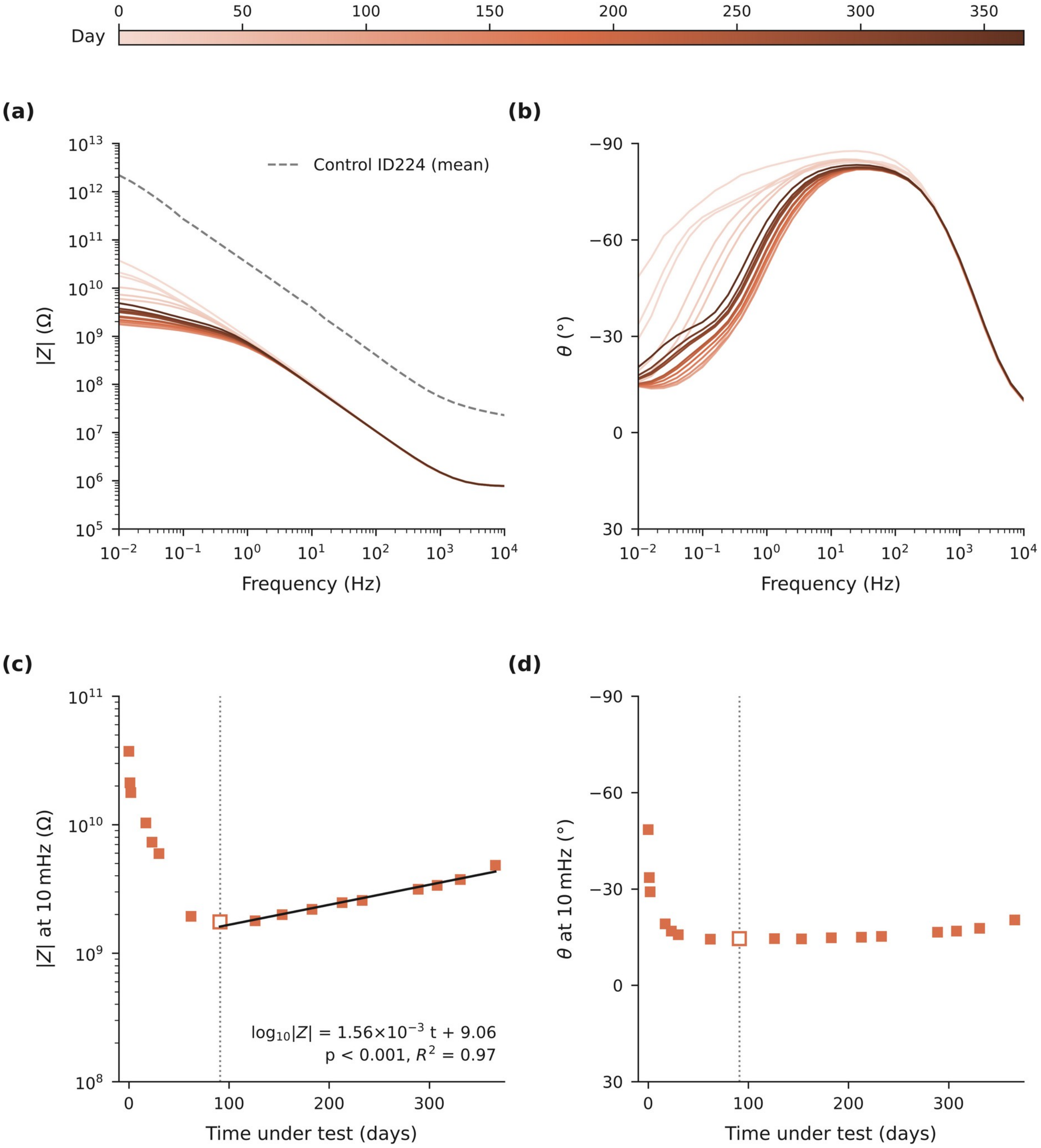


**Figure S37.** ID214 (FB, $SiO_xN_y$; die W3_1.4).

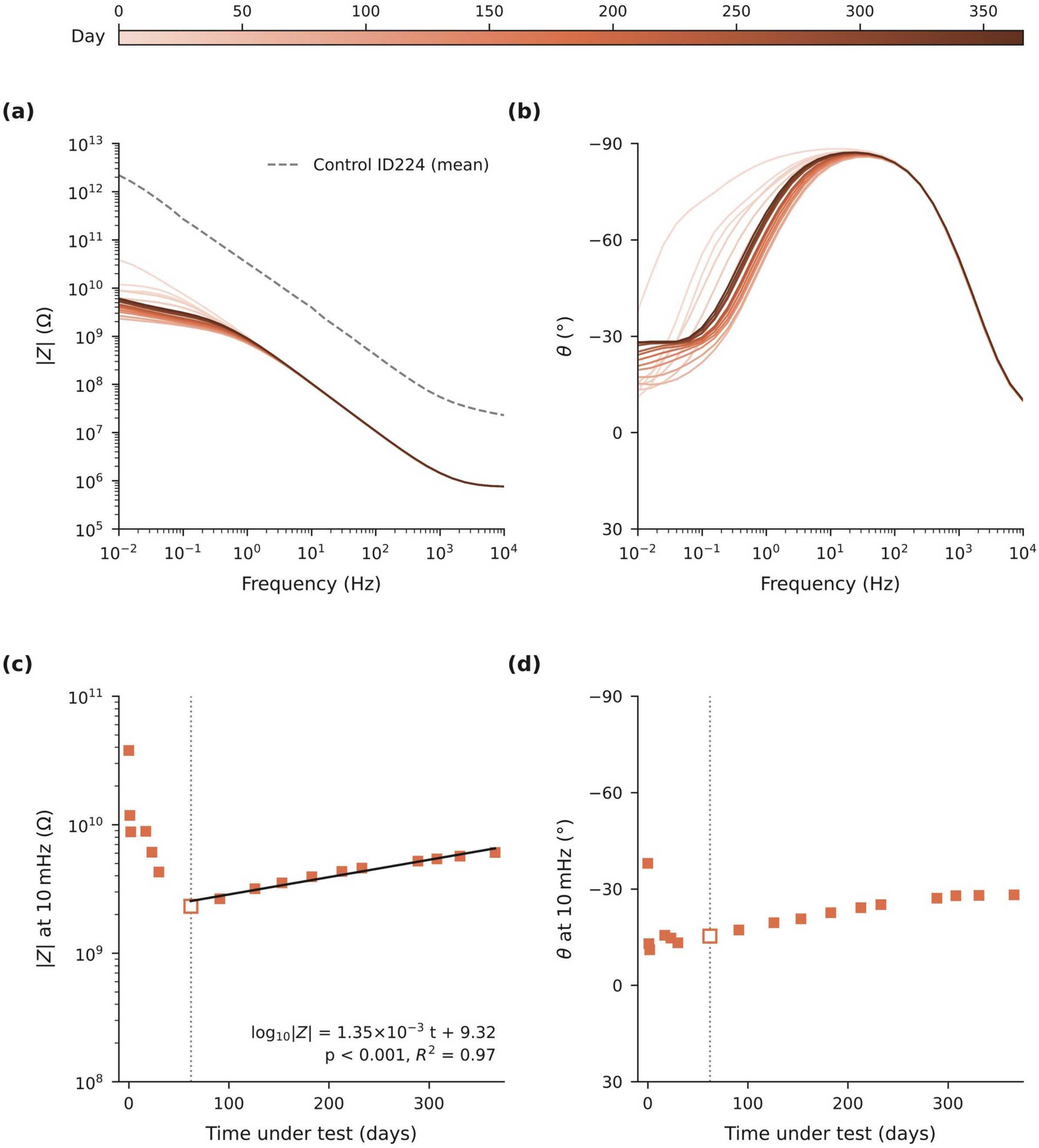


**Figure S38.** ID215 (FB, $SiO_xN_y$; die W3_1.6).

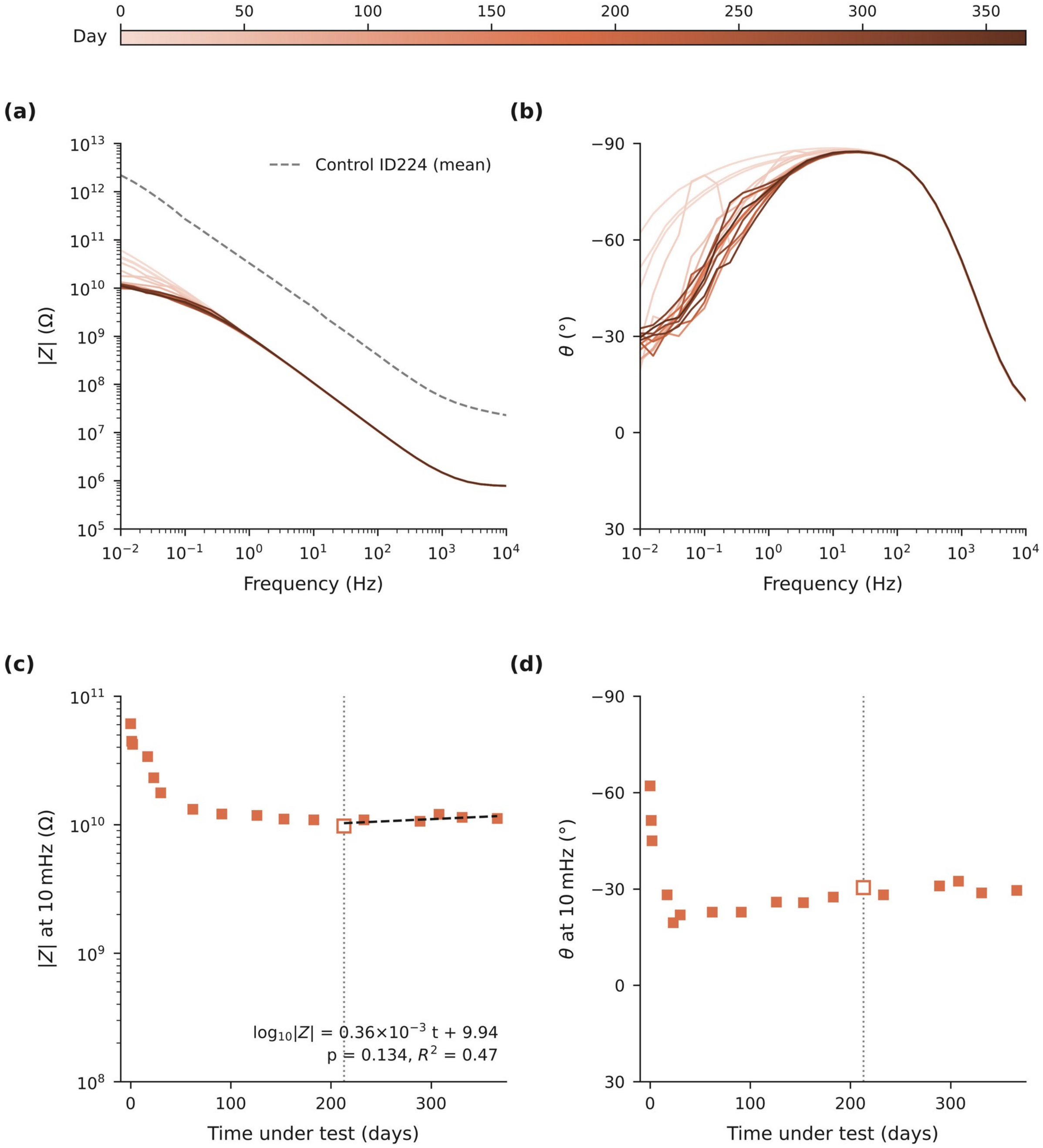


**Figure S39.** ID216 (FB, $SiO_xN_y$; die W3_1.7).

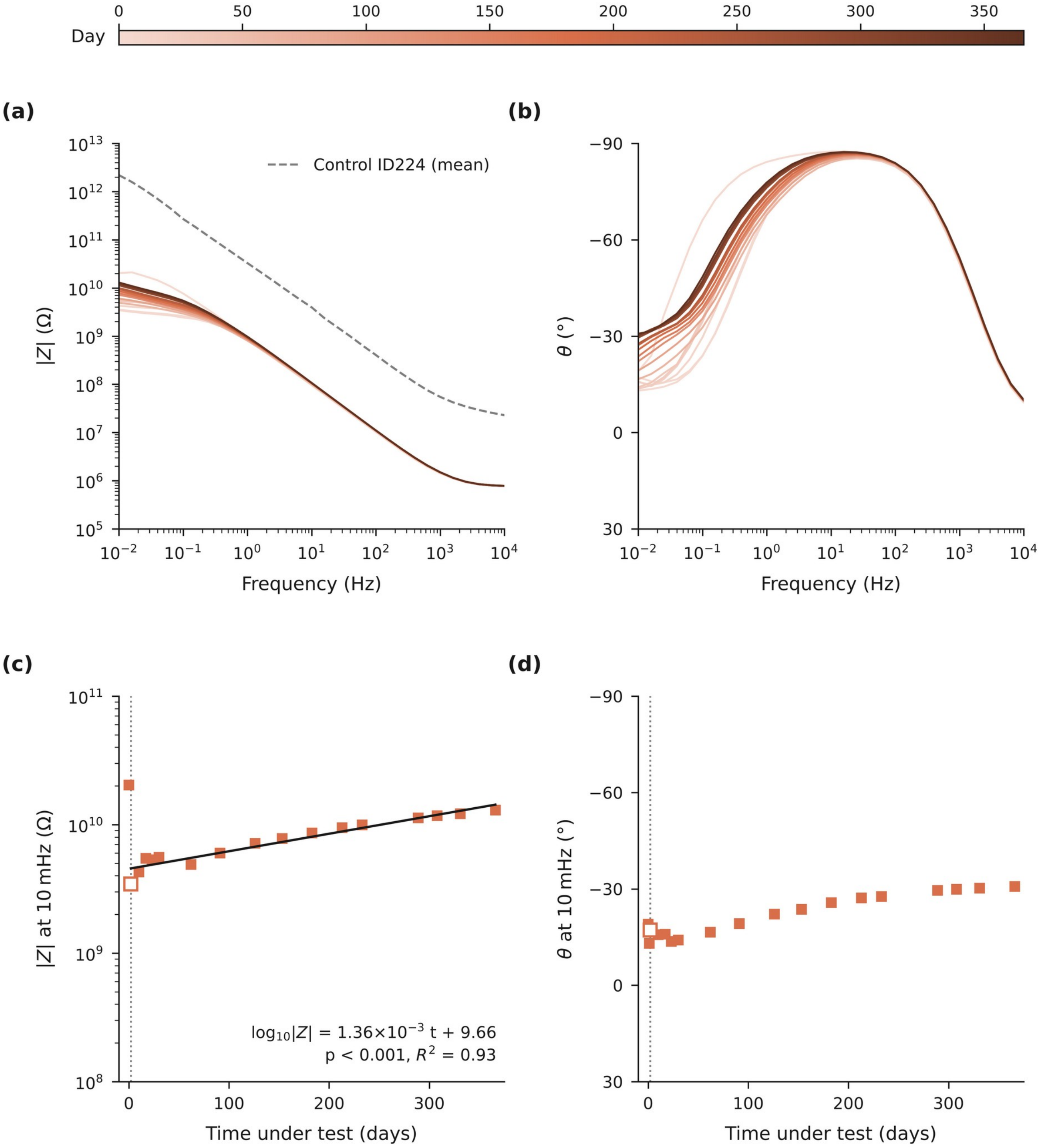


**Figure S40.** ID217 (FB, $SiO_xN_y$; die W3_1.9).

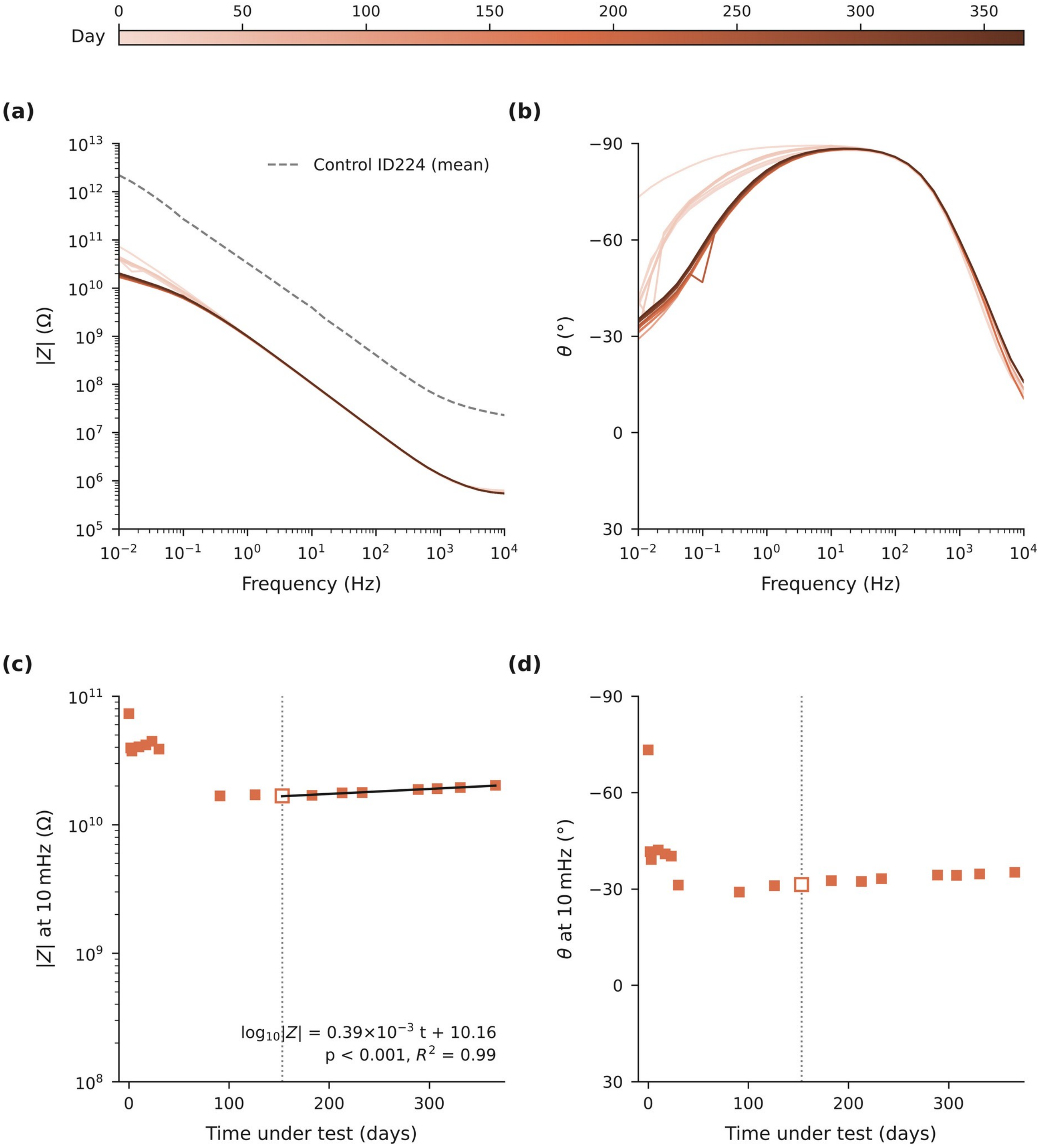


**Figure S41.** ID218 (FB, $SiO_xN_y$; die W3_2.1).

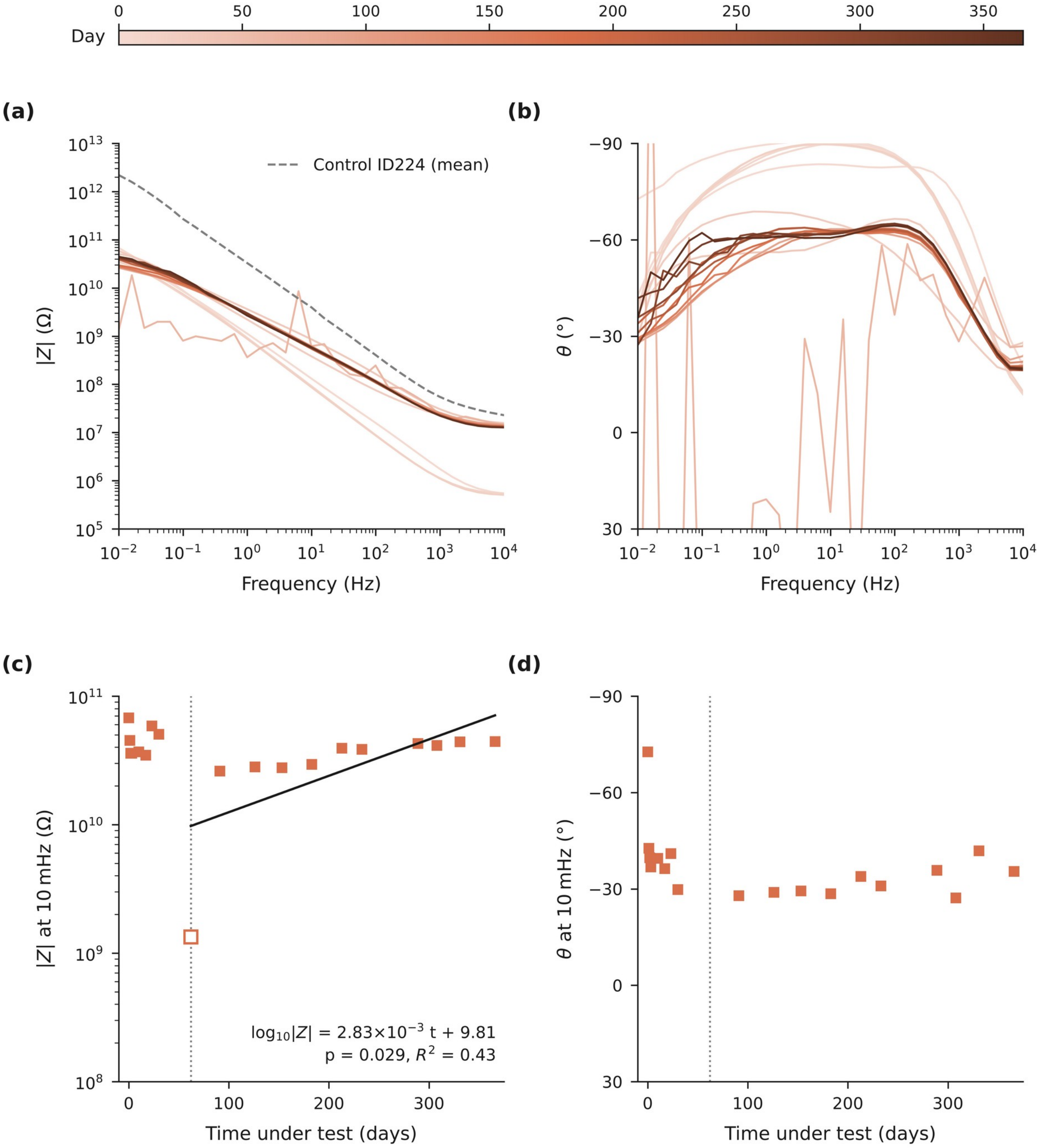


**Figure S42.** ID219 (FB, $SiO_xN_y$; die W3_2.2). Interconnect failure on day 23; excluded from analysis.

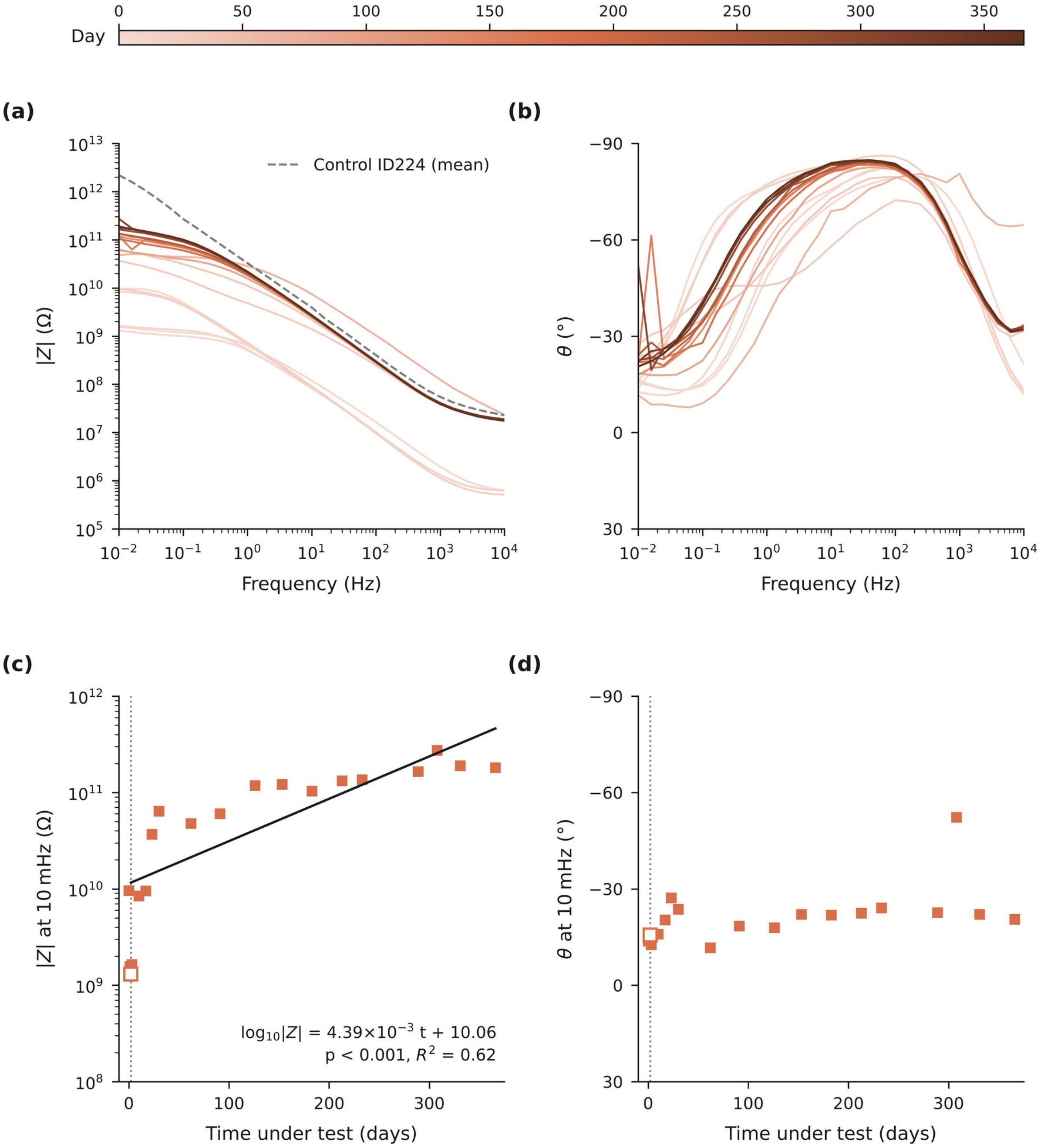


**Figure S43.** ID220 (FB, $SiO_xN_y$; die W3_2.3). Interconnect failure on day 23; excluded from analysis.

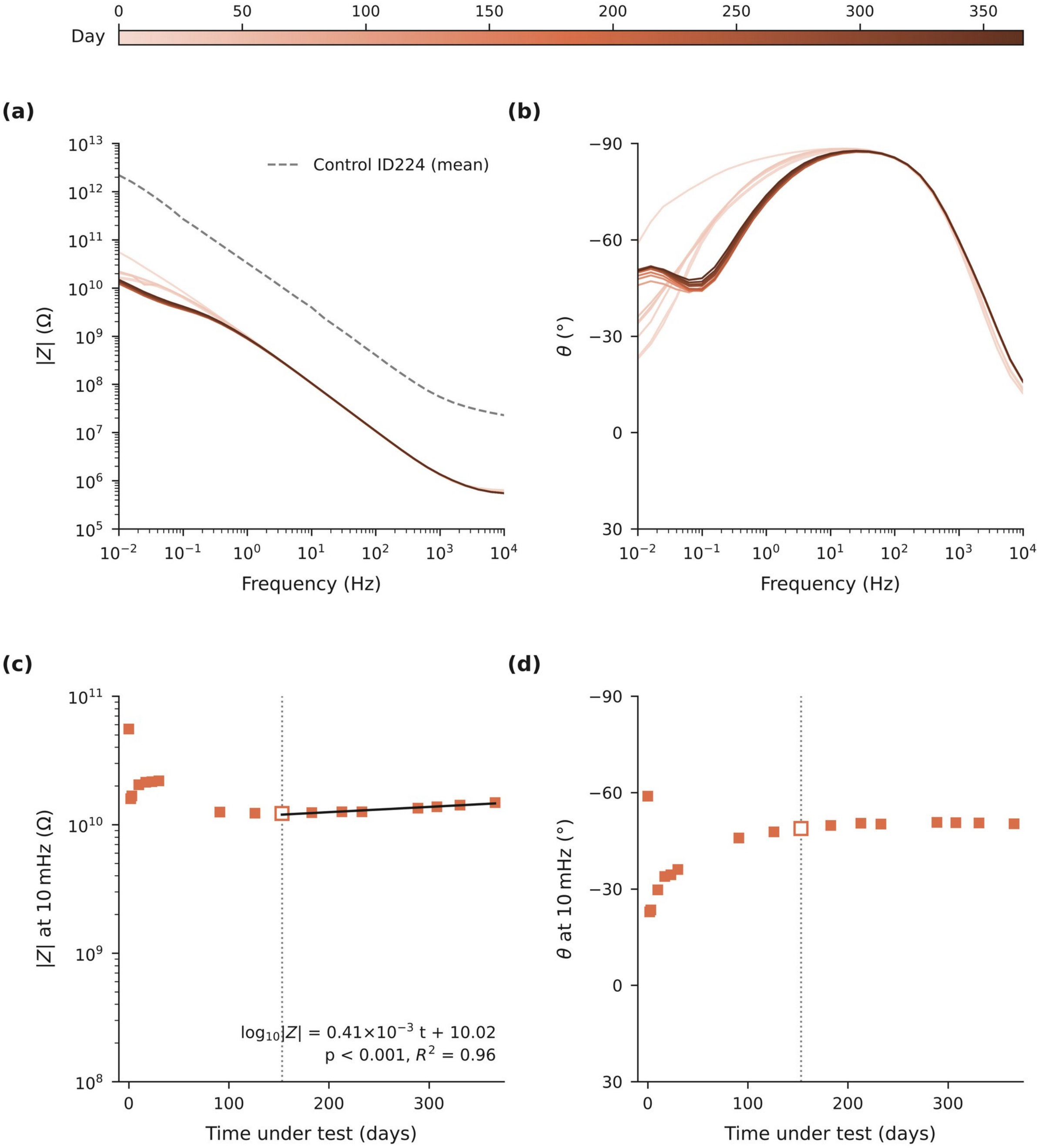


**Figure S44.** ID221 (FB, $SiO_xN_y$; die W3_2.4).

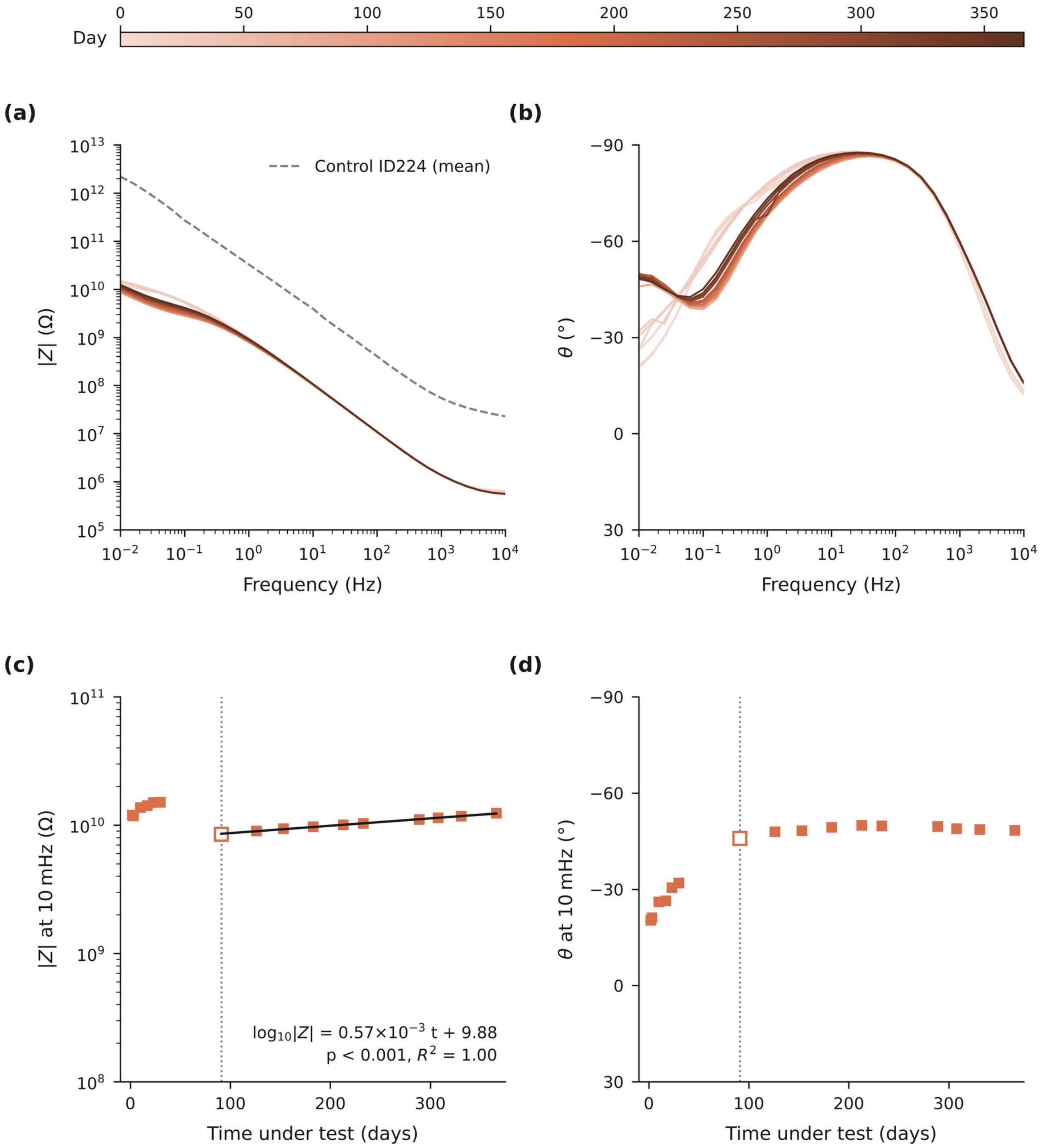


**Figure S45.** ID222 (FB, $SiO_xN_y$; die W3_2.5).

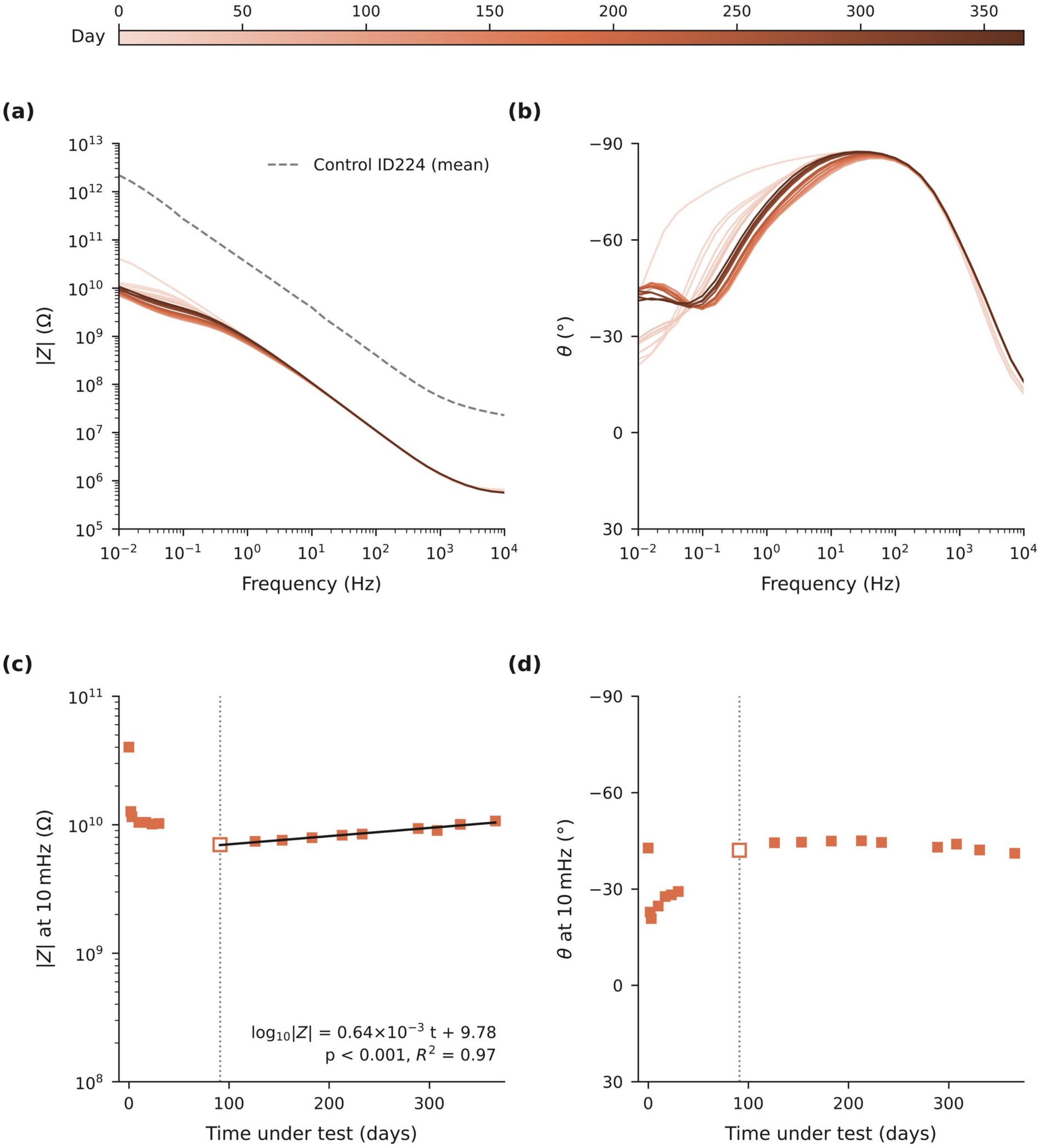


**Figure S46.** ID223 (FB, $SiO_xN_y$; die W3_2.8).

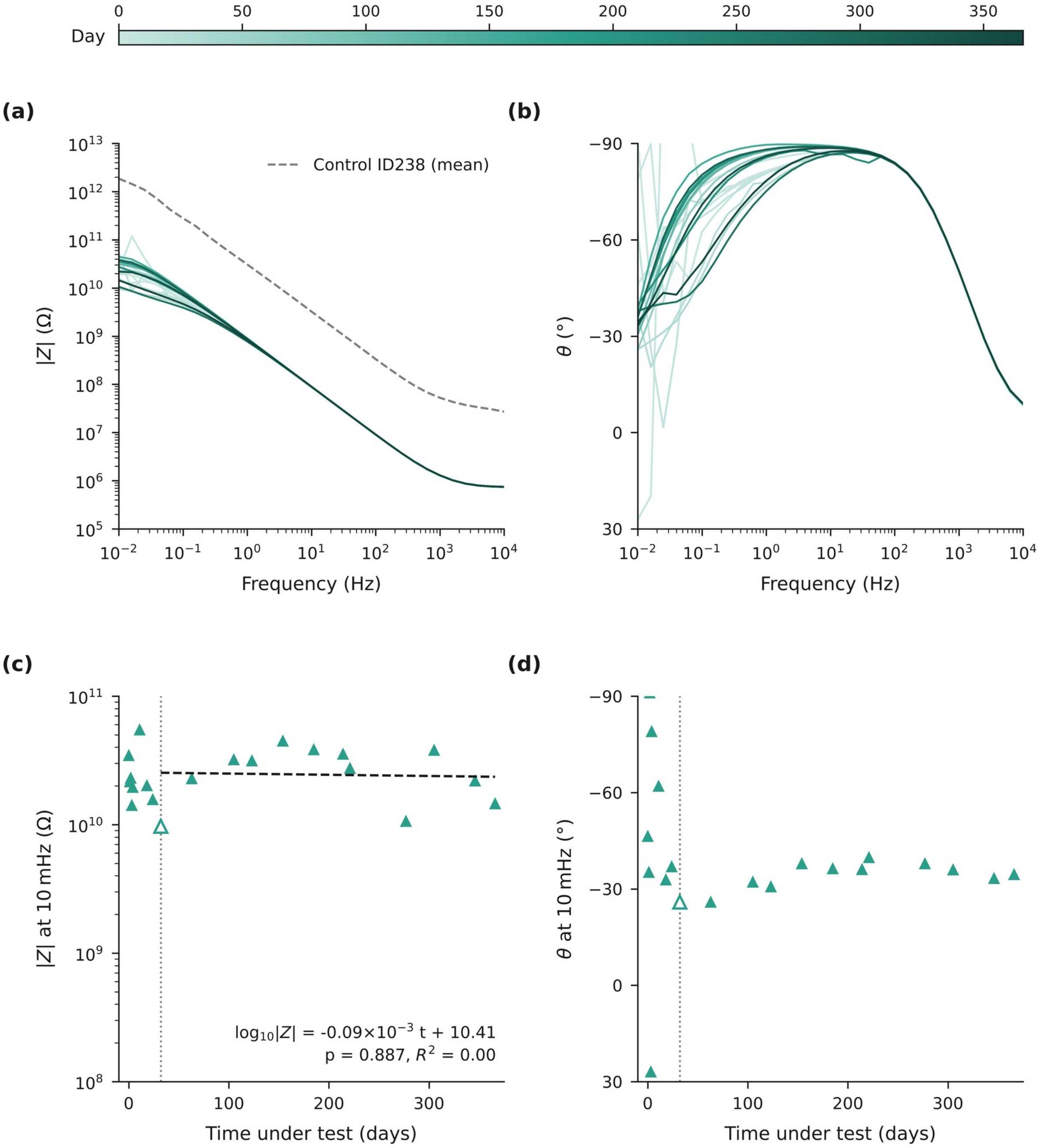


**Figure S47.** ID225 (FC, $SiN_x$; die W5_1.2).

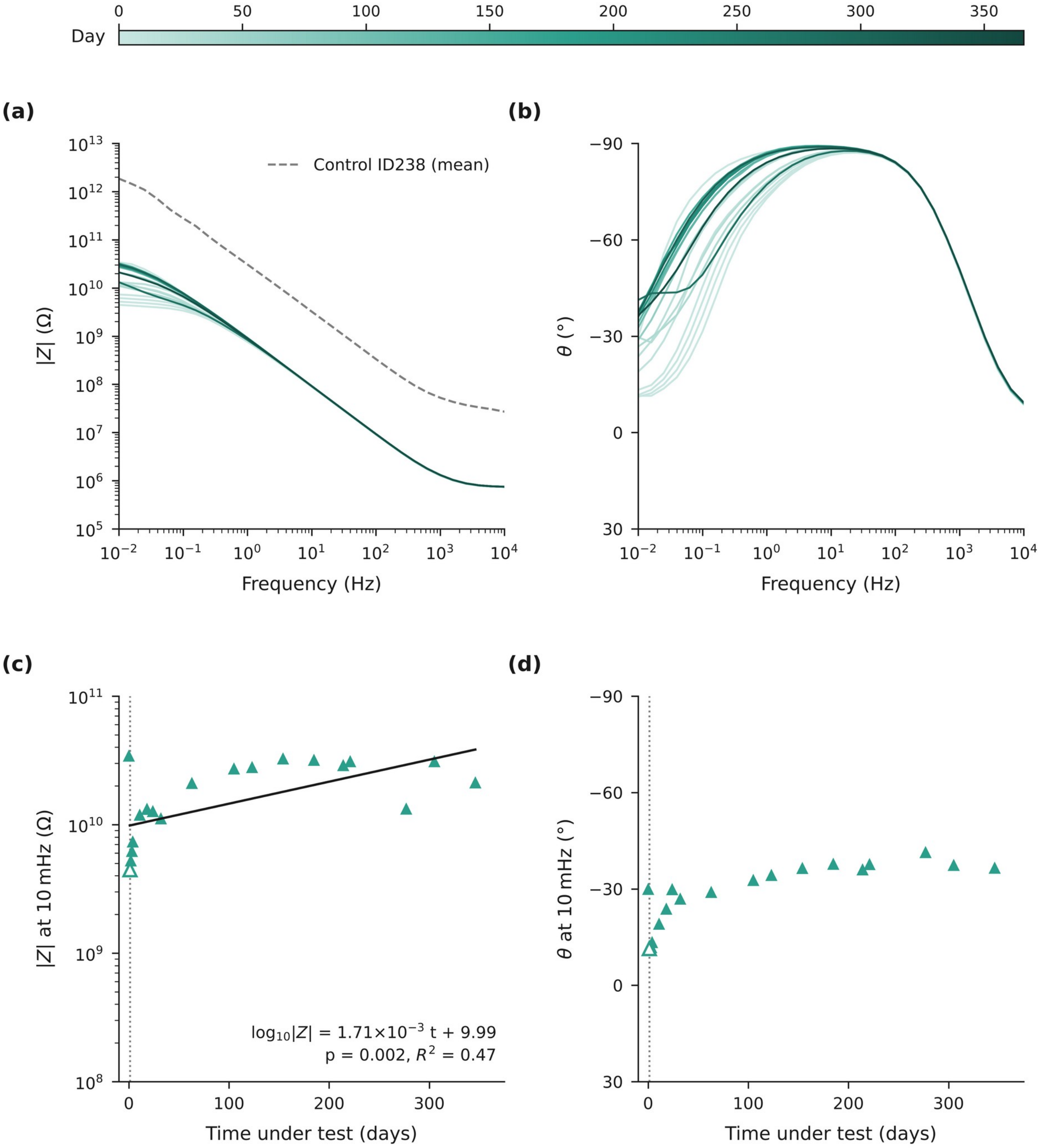


**Figure S48.** ID226 (FC, $SiN_x$; die W5_1.5).

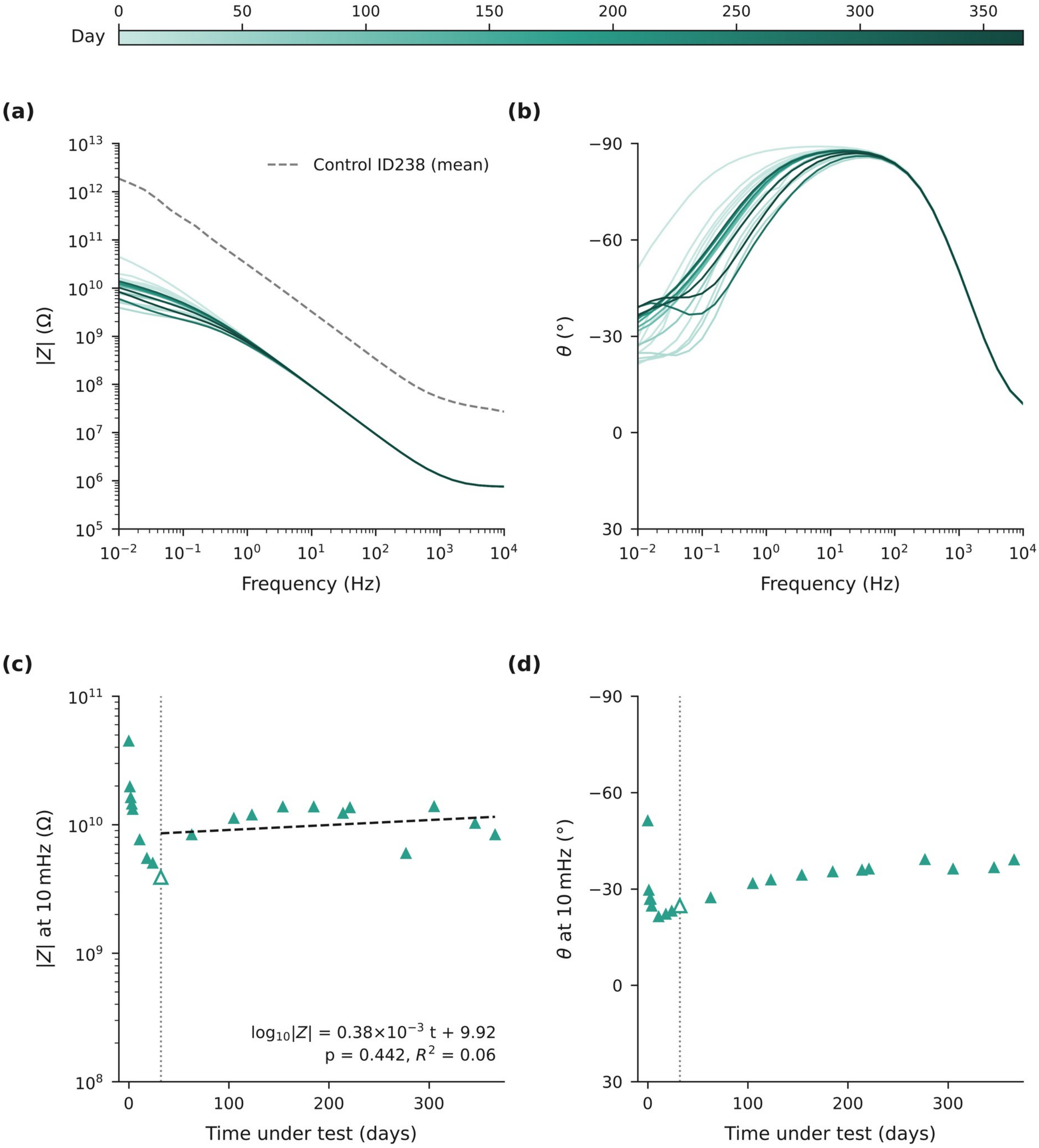


**Figure S49.** ID227 (FC, $SiN_x$; die W5_1.6).

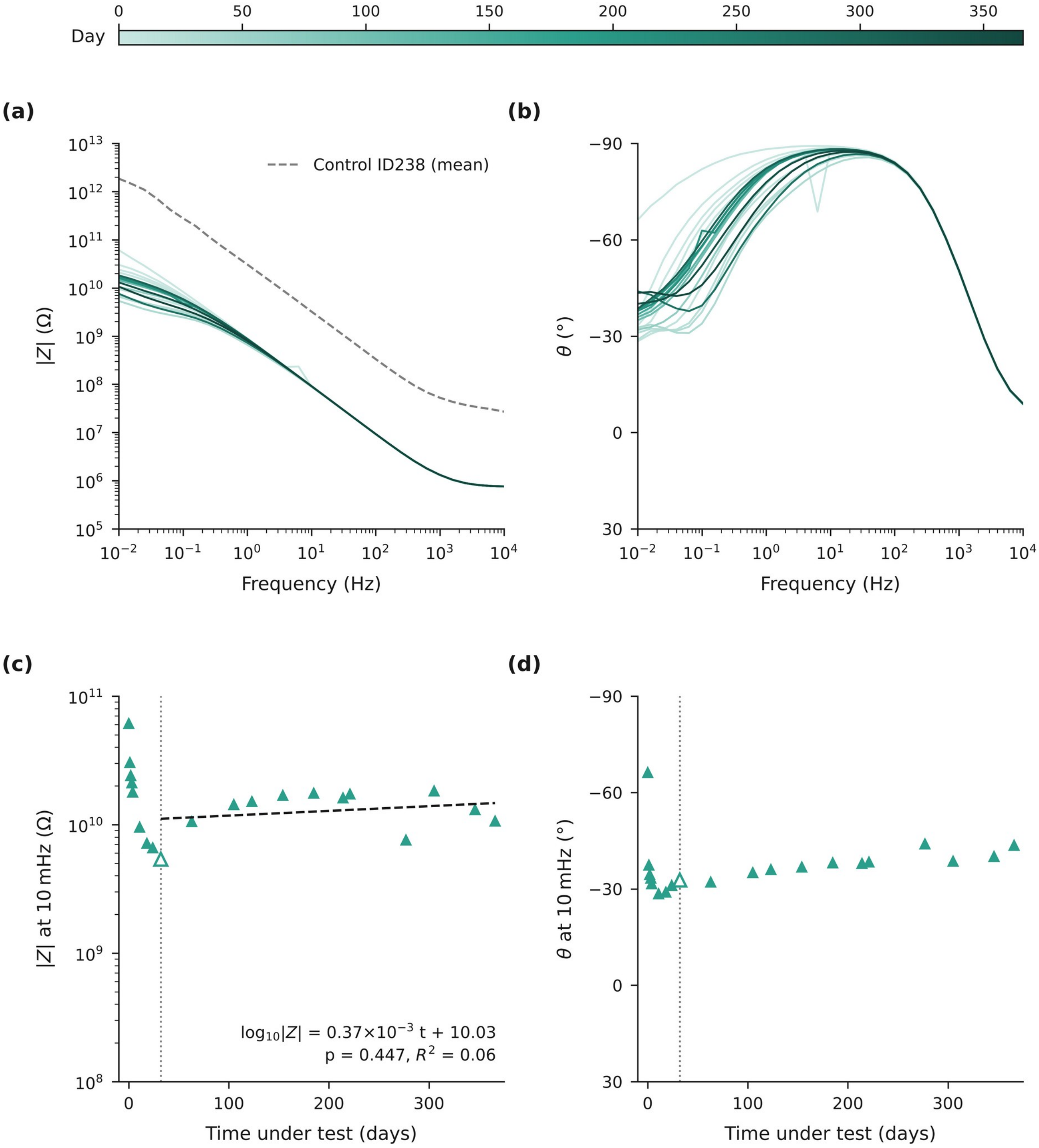


**Figure S50.** ID228 (FC, $SiN_x$; die W5_1.7).

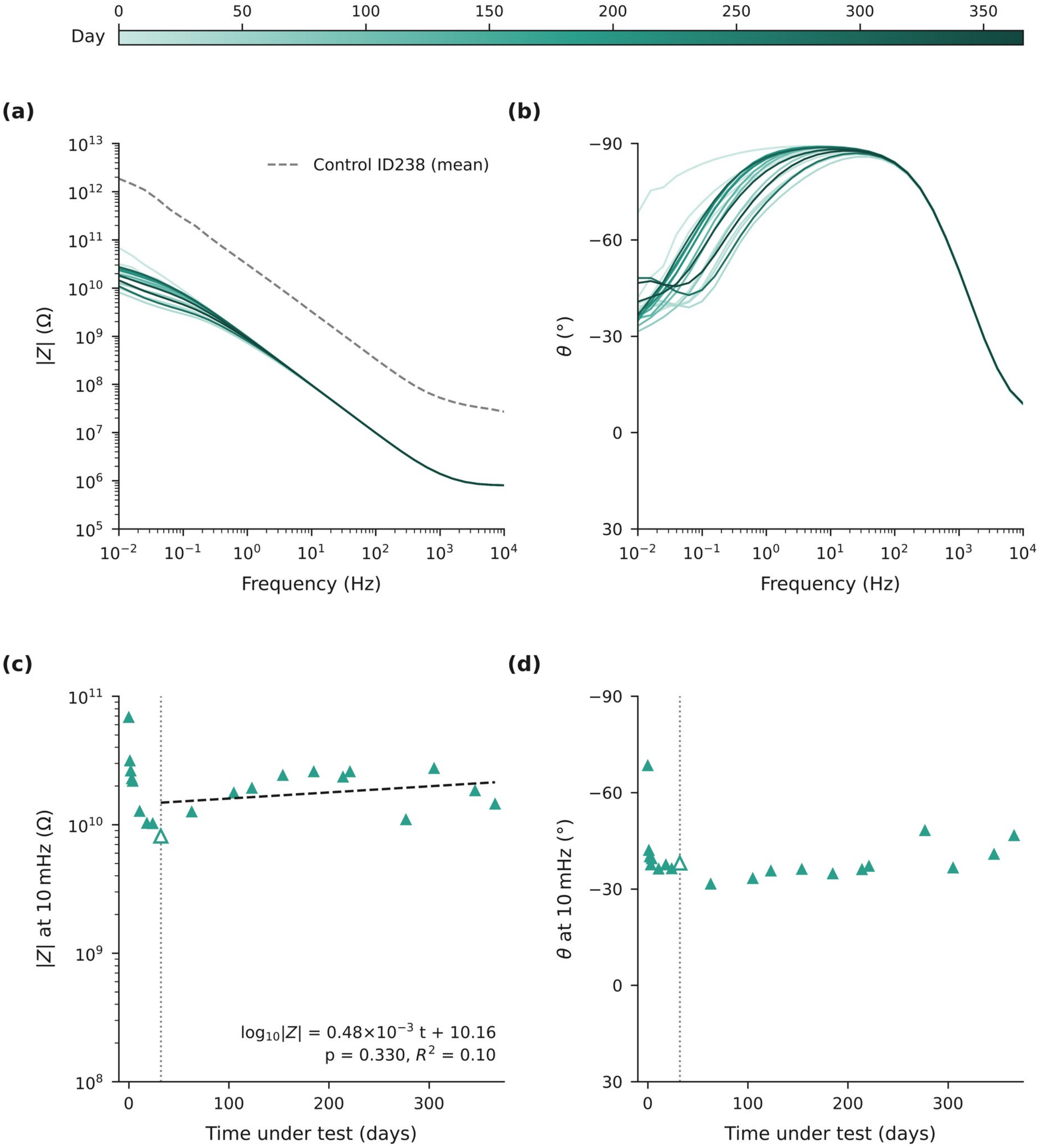


**Figure S51.** ID229 (FC, $SiN_x$; die W5_1.11).

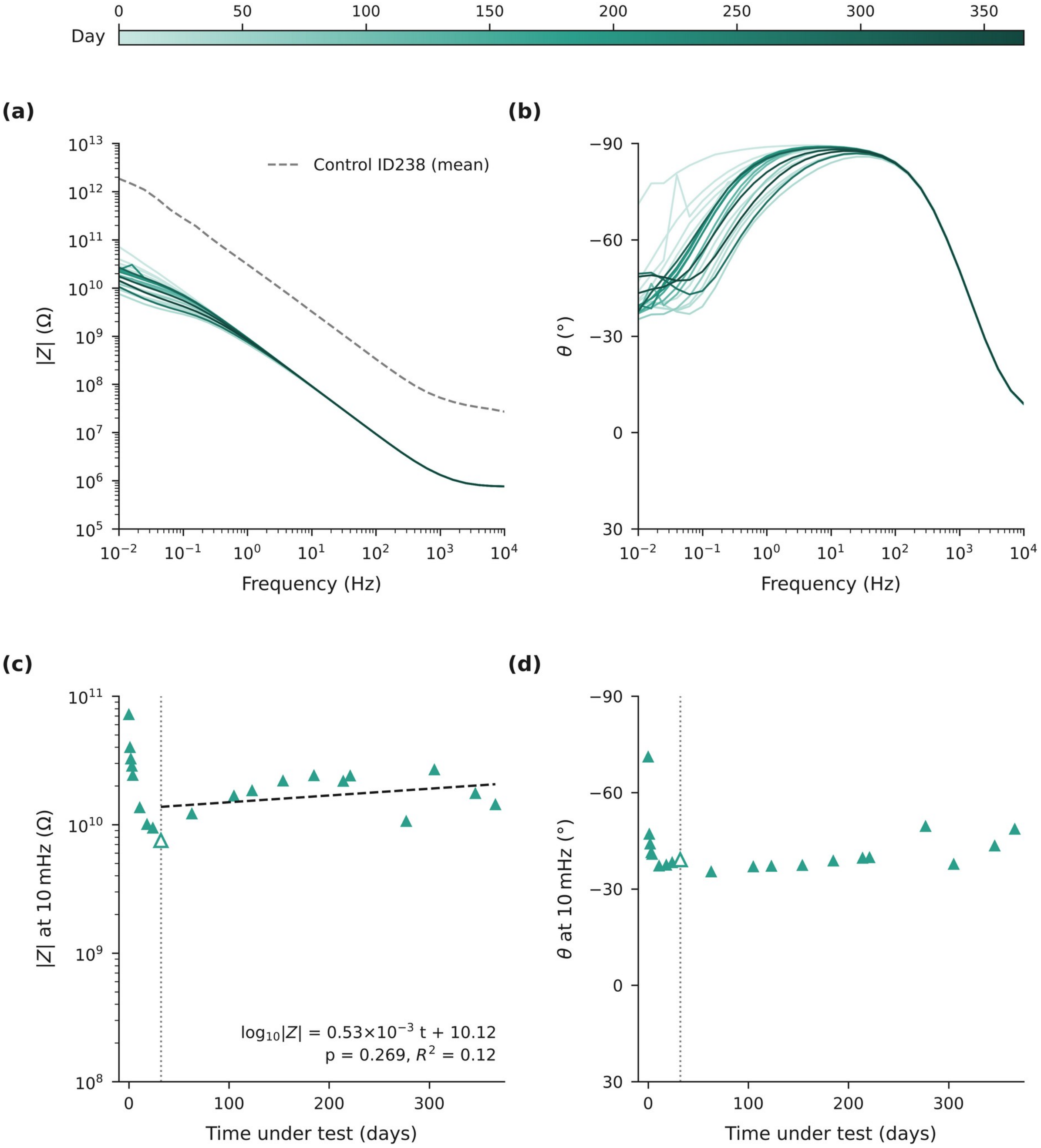


**Figure S52.** ID230 (FC, $SiN_x$; die W5_1.12).

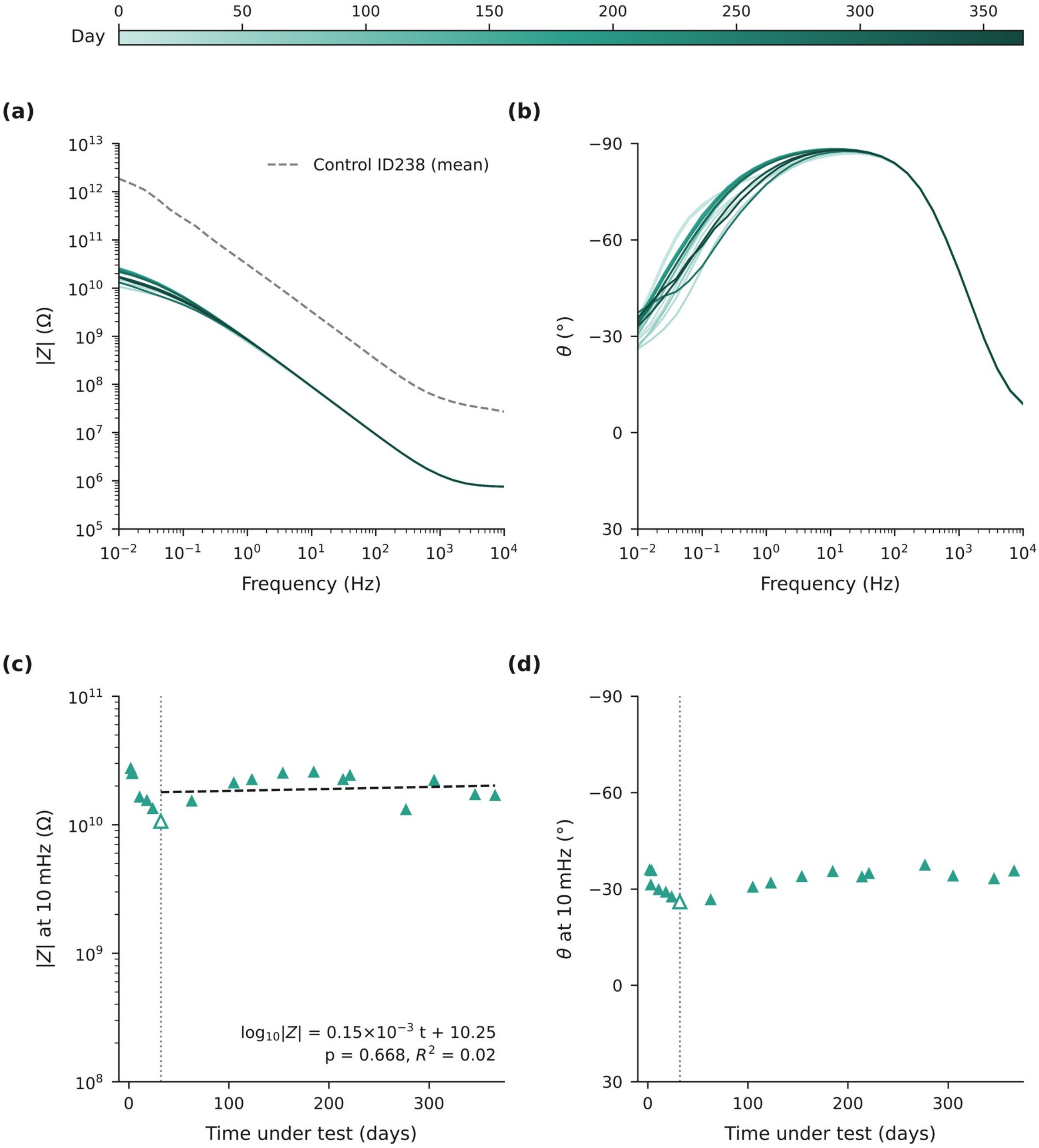


**Figure S53.** ID231 (FC, $SiN_x$; die W5_1.1). Replacement device (from day 2).

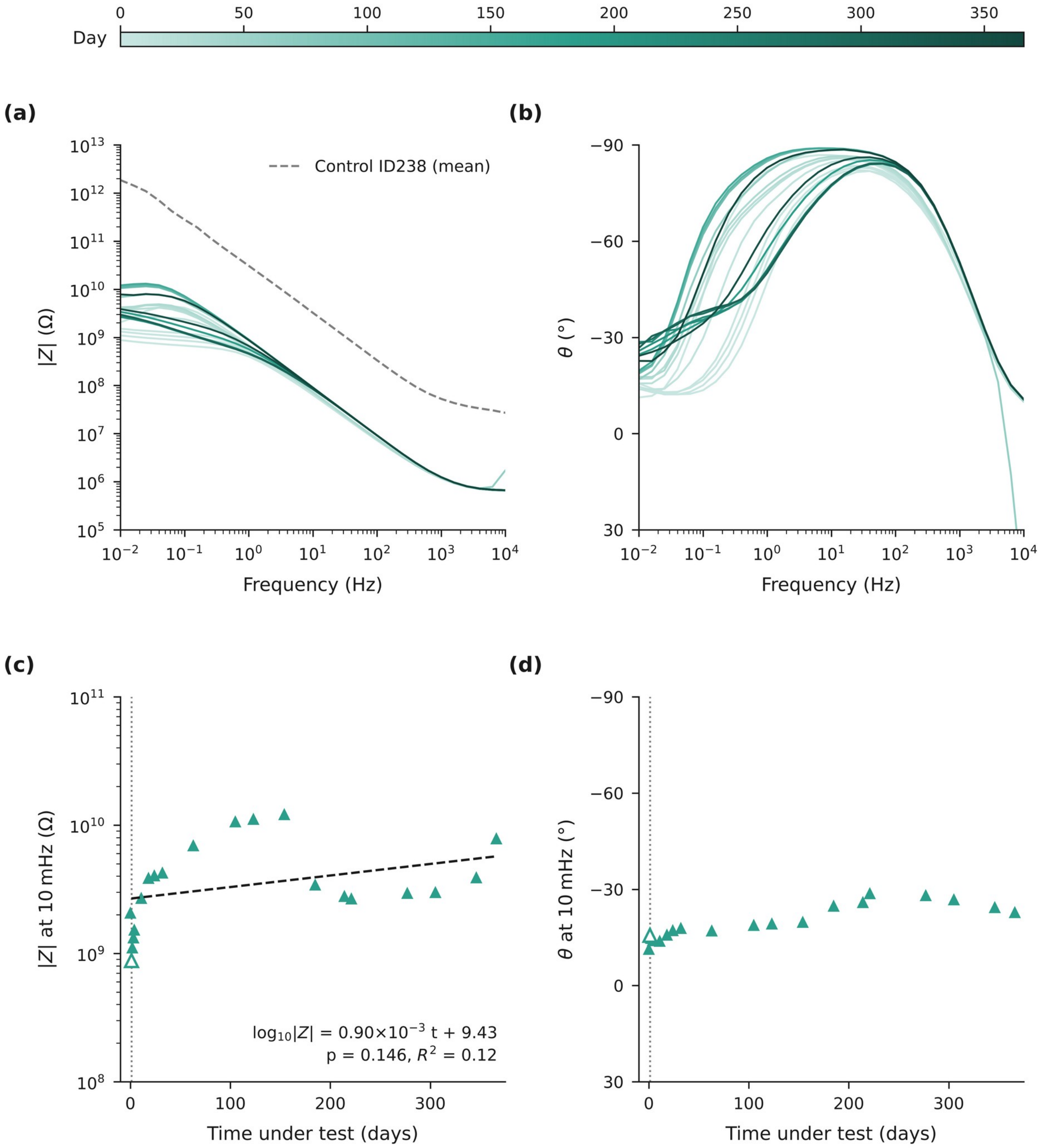


**Figure S54.** ID232 (FC, $SiN_x$; die W5_2.1).

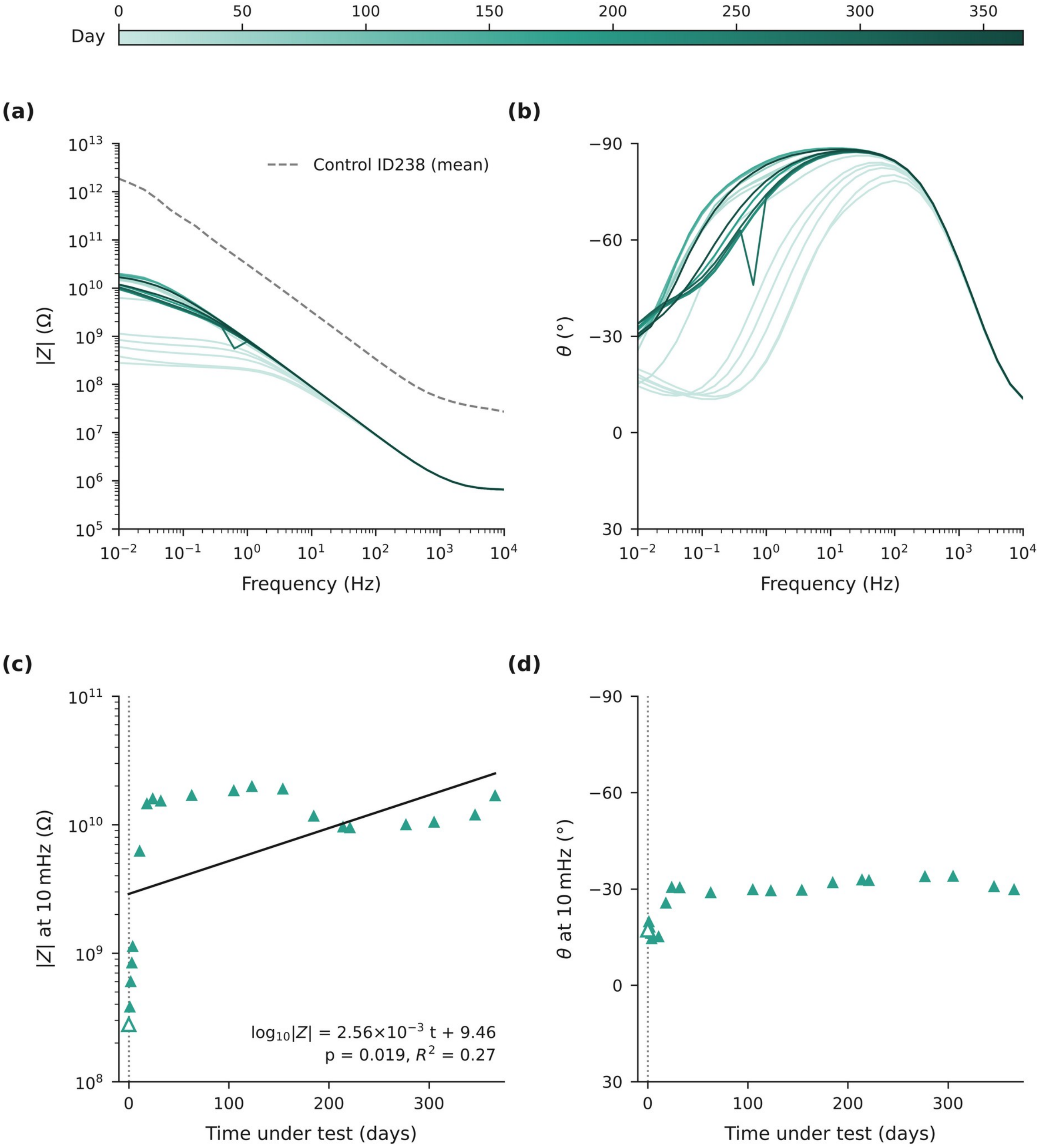


**Figure S55.** ID233 (FC, $SiN_x$; die W5_2.5).

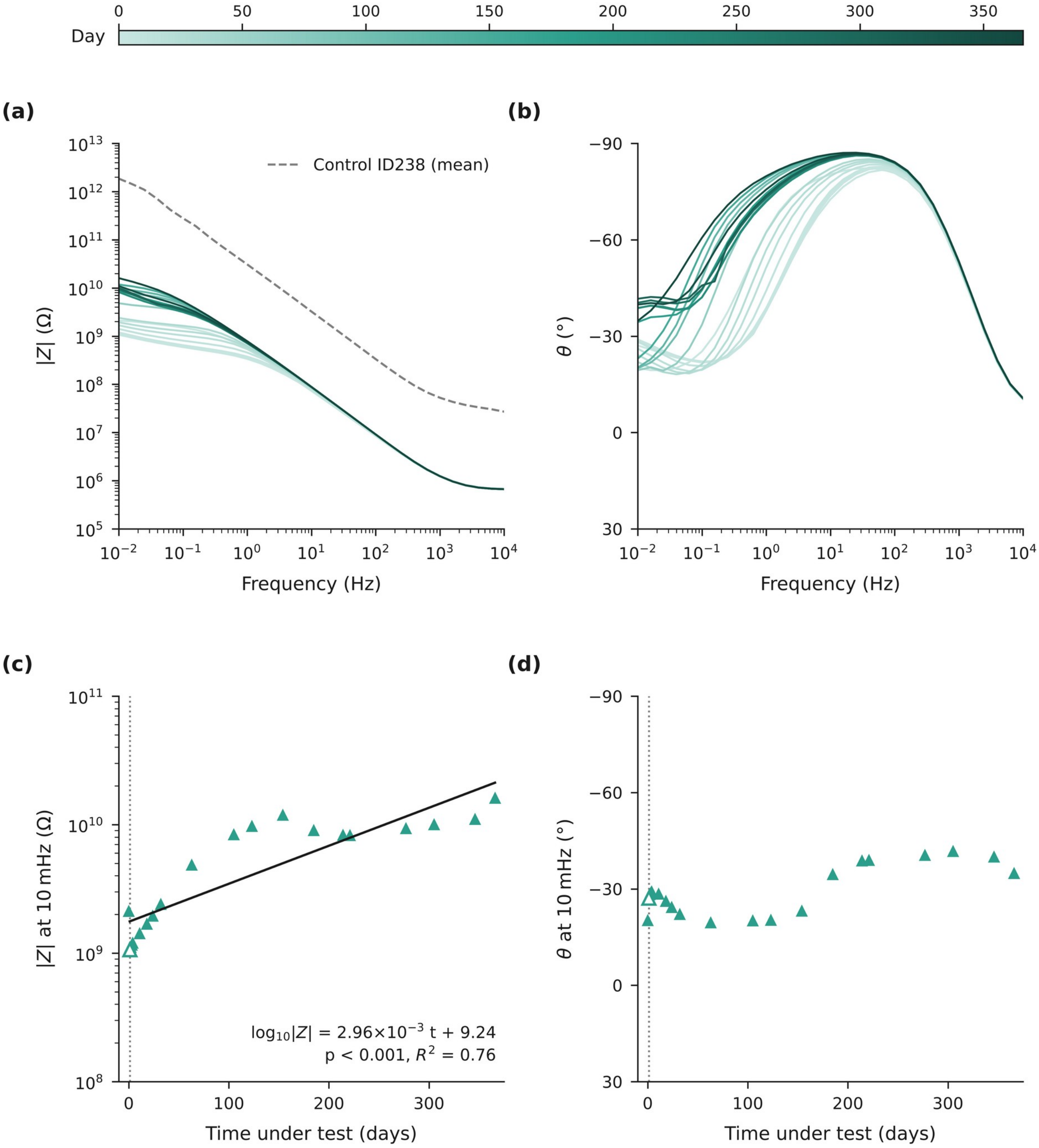


**Figure S56.** ID234 (FC, $SiN_x$; die W5_2.8).

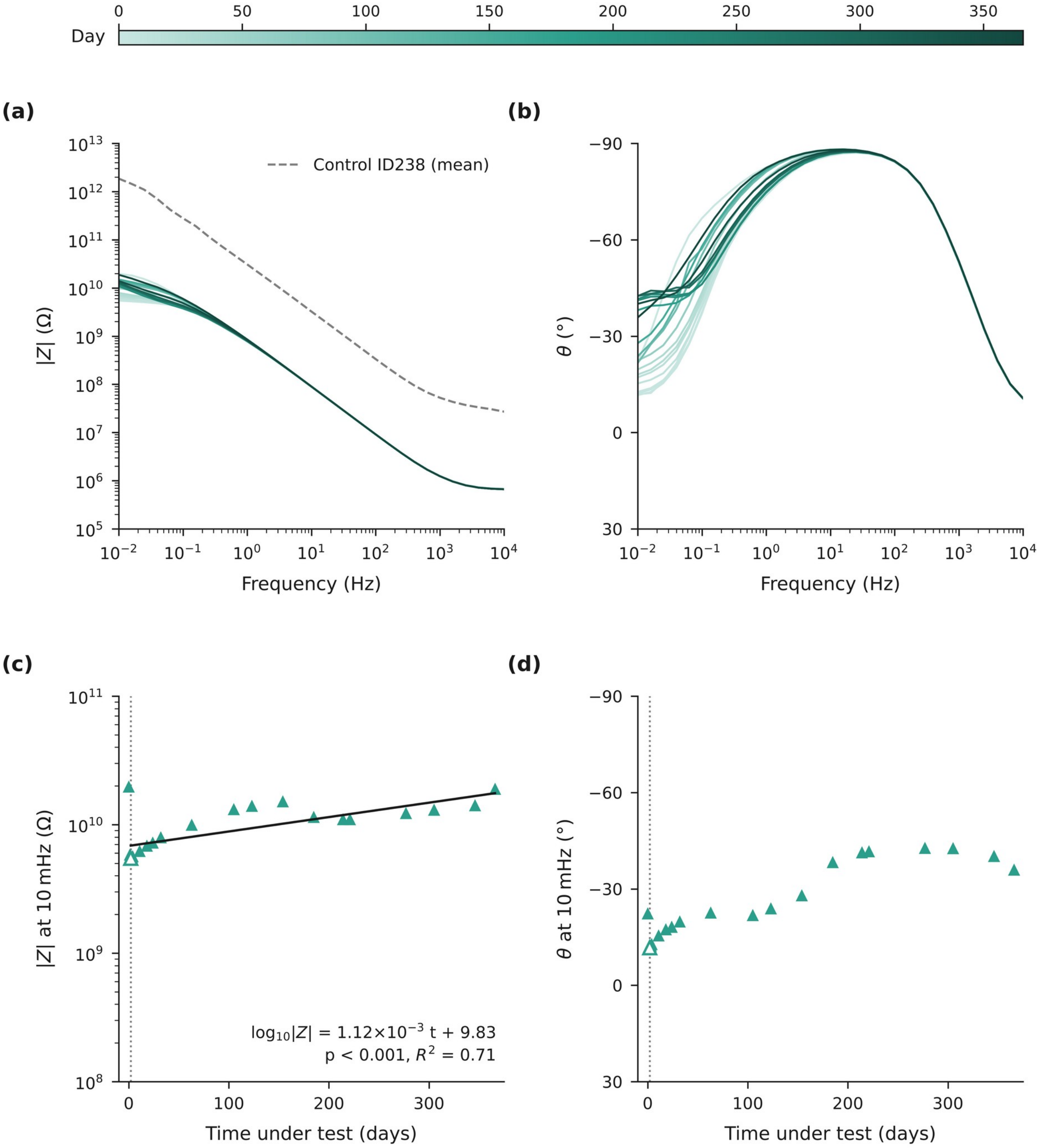


**Figure S57.** ID235 (FC, $SiN_x$; die W5_2.9).

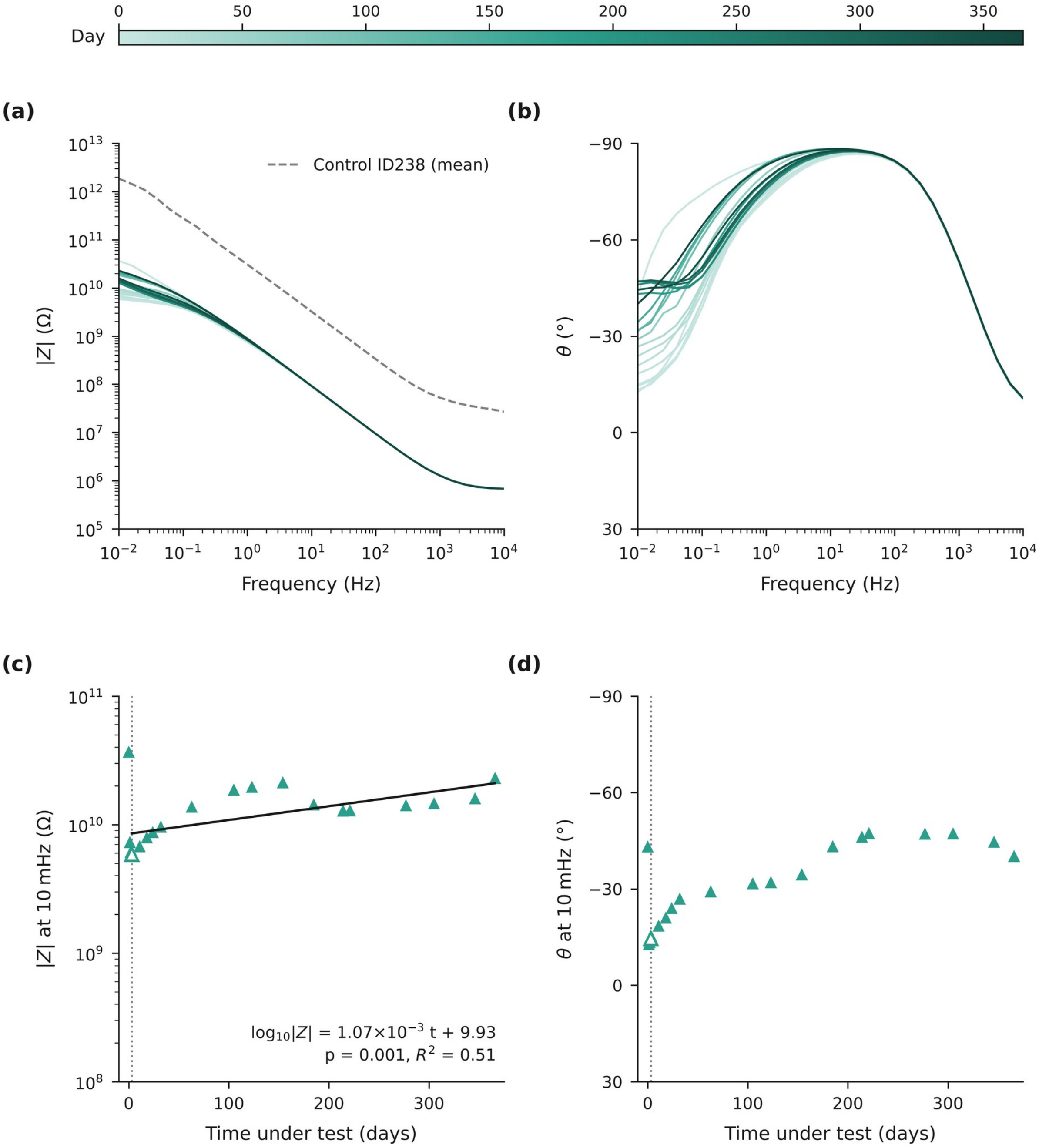


**Figure S58.** ID236 (FC, $SiN_x$; die W5_2.10).

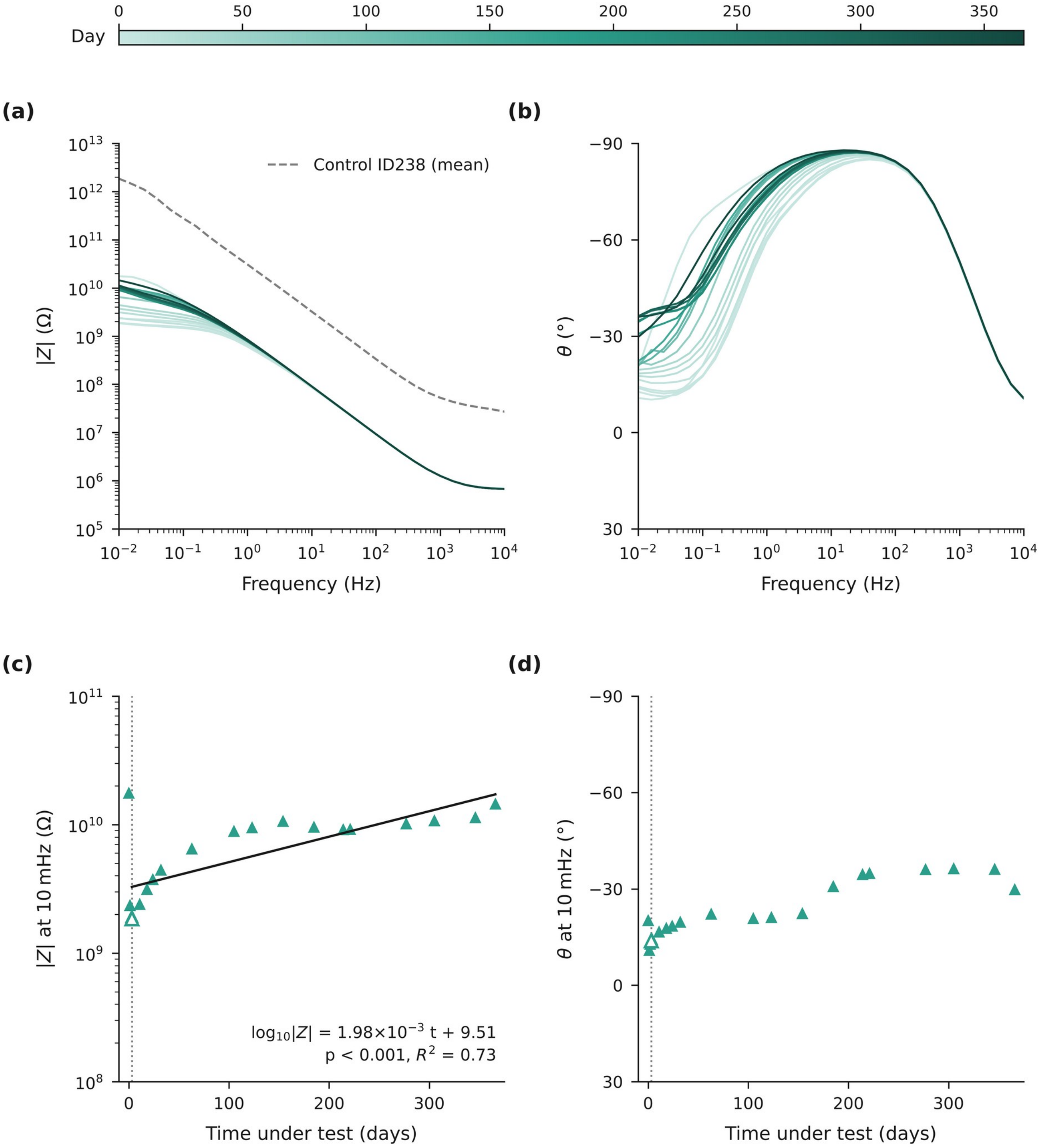


**Figure S59.** ID237 (FC, $SiN_x$; die W5_2.11).

### S11. $^1H$ NMR composition of MED-6015

Methods are given in section 2.9 of the main text. Spectra were recorded at the UCL Department of Chemistry NMR facility (Bruker Avance NEO 700, zg30, 8 scans, D1 = 1 s, acquisition time 4 s, 298 K, $CDCl_3$ with TMS) and processed by the facility (exponential line broadening 0.3 Hz, manual phasing). Table S15 uses the facility integrals. For one delivery (lot 94478, May 2021) the processed spectra were re-integrated independently with a linear baseline, including the $^{29}Si$ satellites of the Si–H resonance and excluding TMS; this gave r = 1.35, against 1.28 from the facility integrals, which shows the size of the integration uncertainty.

Assignments (figure S60). δ 0.07 ppm: $(CH_3)_2SiO$ (D units), with $^{13}C$ satellites at ±59 Hz. δ 0.09–0.19 ppm (Part B): methyl groups of $CH_3HSiO$ units and of D units next to them, resolved into several sequence-dependent peaks. δ 4.65–4.72 ppm (Part B): Si–H, two main environments at 4.697 and 4.681 ppm, each with $^{29}Si$ satellites ($^1J$ = 240–241 Hz). δ 5.7–6.3 ppm: $Si–CH=CH_2$. Two vinyl populations were present. Sharp doublets of doublets at 6.25 (=CH), 6.06 ($H_{cis}$) and 5.81 ppm ($H_{trans}$) ($J_{trans}$ = 20.4 Hz, $J_{cis}$ = 14.8 Hz, $J_{gem}$ = 3.8 Hz) come from a mobile, low-molecular-weight vinylsilane present in both parts. Broad resonances centred at 5.99 and 5.88 ppm come from less mobile vinyl groups. In Part A, a broad methyl resonance at 0.13 ppm accompanies the broad vinyl signal. In the re-integrated Part A spectrum, the broad vinyl component was 78% of the vinyl integral. Minor signals at 0.42, 0.9, 1.25, 1.56 (water), 3.5–3.9 and 7.26 ppm ($CHCl_3$) were not used.

The two vinyl populations suggest that most of the vinyl in Part A is attached to species of restricted mobility, for example a vinyl-functional resin or long, entangled chains, while a minor fraction belongs to a small additive such as a cure moderator. We have not identified these components, and the analysis does not depend on them: r uses the total vinyl integral.

**Table S15.** Composition of uncured MED-6015 from $^1H$ NMR (facility integrals). Vinyl contents are groups per 100 siloxane units; MeHSiO is the percentage of Part B siloxane units carrying Si–H; r is the Si–H to vinyl ratio for a 10:1 (A:B) mix by mass.

| Delivery (lot) | Received | Measured | Part A vinyl | Part B MeHSiO (%) | Part B vinyl | r |
| --- | --- | --- | --- | --- | --- | --- |
| 94478 | May 2021 | Jun 2022 | 2.28 | 27.9 | 0.20 | 1.28 |
| 94478 | Dec 2021 | Jun 2022 | 2.45 | 31.2 | 0.19 | 1.34 |
| 98151 | not recorded | Jun 2022 | 2.46 | 31.2 | 0.19 | 1.33 |
| not recorded | — | Jun 2022 | 2.38 | 29.3 | 0.23 | 1.29 |
| 88132 (devices) | Aug 2019 | Jun 2023 | contaminated* | 32.0 | 0.20 | — |
| Mean ± SD (first four) | | | 2.39 ± 0.08 | 29.9 ± 1.6 | 0.20 ± 0.02 | 1.31 ± 0.03 |

* The Part A sample from lot 88132 showed Si–H at 4.69 ppm with $^{29}Si$ satellites identical to Part B (integral 2.73 per 286.7 methyl), and a slightly lower vinyl content (2.0 per 100 units), consistent with about 15% Part B in that tube. It was excluded. Its Part B composition agrees with the other lots.

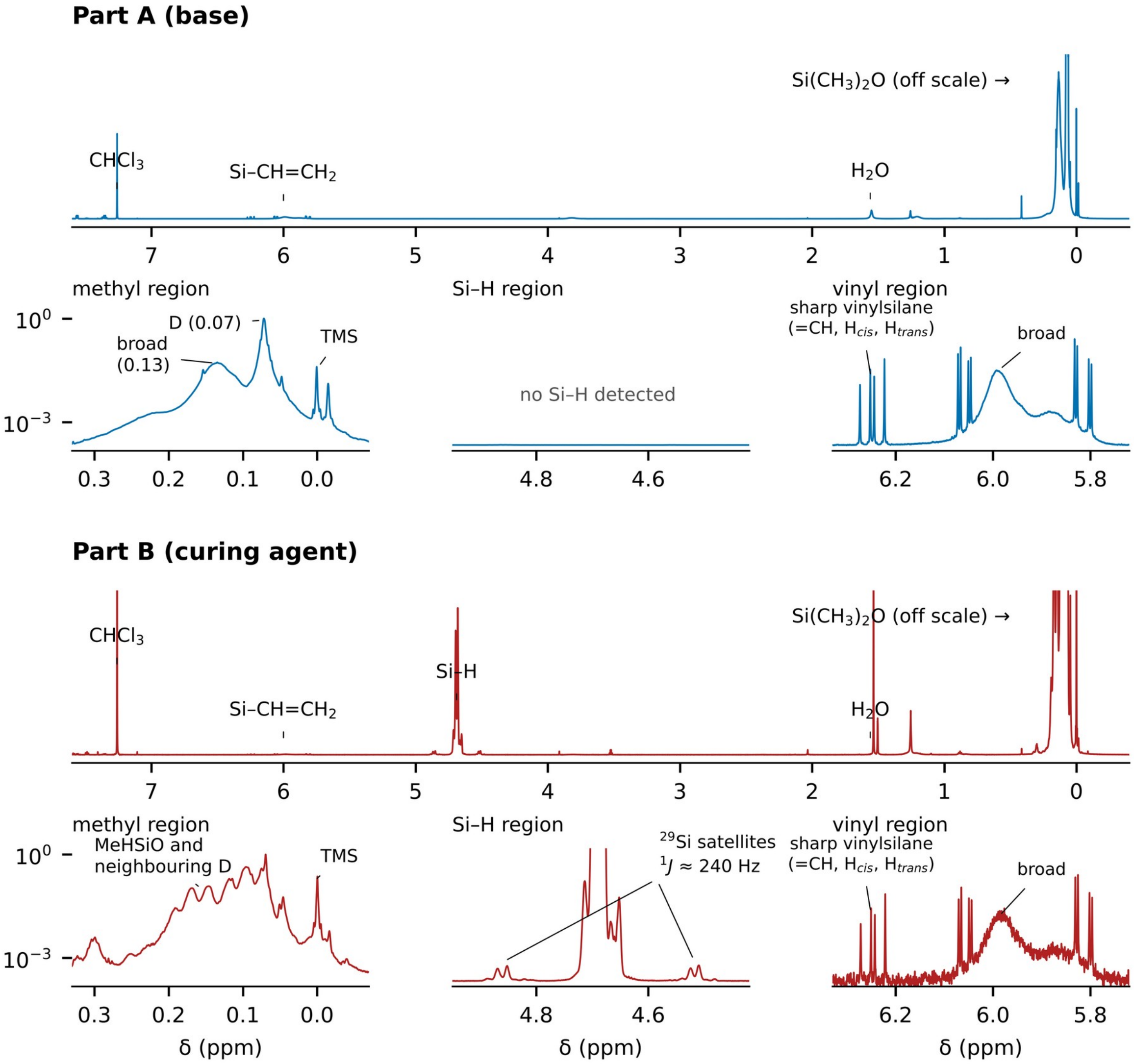


**Figure S60.** $^1H$ NMR spectra (700 MHz, $CDCl_3$) of uncured MED-6015 Part A (top) and Part B (bottom), lot 94478 (May 2021). Lower panels expand the methyl region (logarithmic intensity), the Si–H region and the vinyl region. Intensities are normalised to the largest methyl peak; chemical shift δ in ppm.

### S12. Resistive paths between bond pads

Section 4.6 of the main text estimates the leakage between neighbouring bond pads from the interfacial sheet resistance. Figure S61 shows the two geometries used. When the gap $s$ between pads is much smaller than the length $W$ of their facing edges, current flows almost straight across the gap and $R \approx R_{\text{sheet}}\, s/W$. When the gap is wider than the pads, as for the 140 µm pads at 0.55 mm pitch on the 4.3-year test chips, current spreads over the surrounding interface; treating each pad as a disc of equivalent radius $r$ on a uniform resistive sheet, with centres a distance $D$ apart, gives $R \approx (R_{\text{sheet}}/\pi)\ \text{arcosh}(D/2r)$. In both cases the path lies at the silicone–passivation interface. Conduction through the bulk silicone is neglected: a 0.5 mm layer with the resistivity in section S9 corresponds to a sheet resistance several times higher than that of the interface.

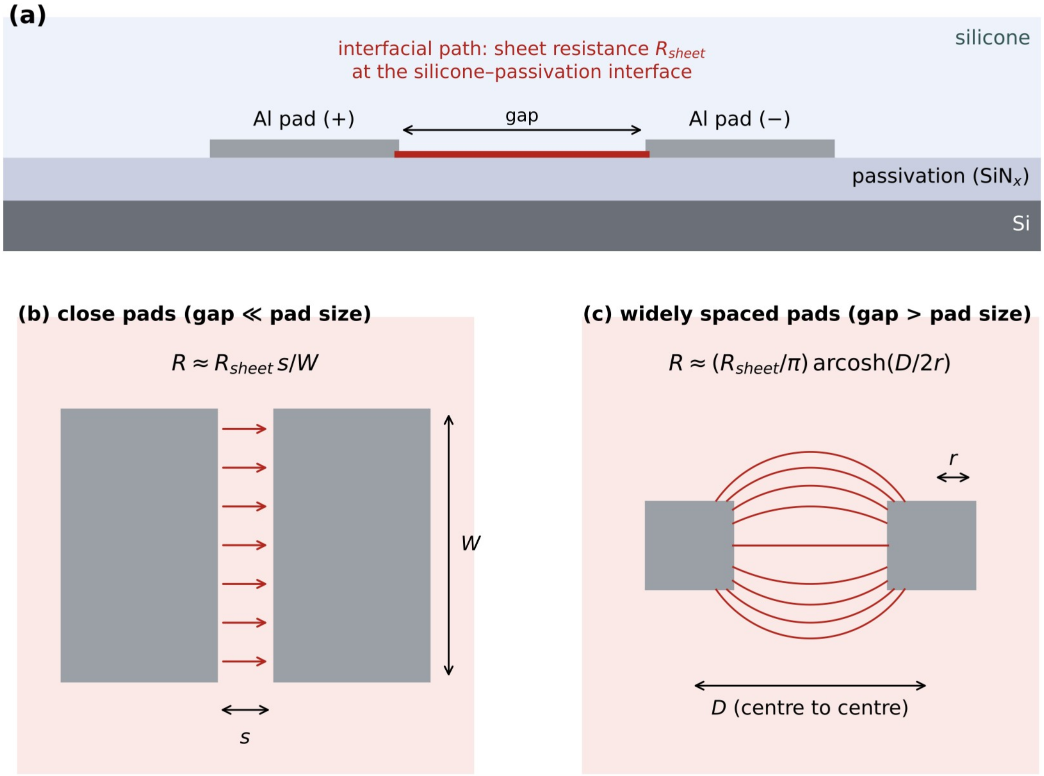


**Figure S61.** Resistive paths between bond pads under silicone. (a) Cross-section: conduction between two unpassivated aluminium pads along the silicone–passivation interface, characterised by the interfacial sheet resistance $R_{\text{sheet}}$. (b) Plan view of closely spaced pads (gap $s$ much smaller than the pad size): $R \approx R_{\text{sheet}}\, s/W$. (c) Plan view of widely spaced pads (gap larger than the pads): $R \approx (R_{\text{sheet}}/\pi)\ \text{arcosh}(D/2r)$, where $D$ is the centre-to-centre distance and $r$ the equivalent pad radius.

### References


Donaldson N, Lamont C, Shah Idil A, Mentink M and Perkins T 2018 Apparatus to investigate the insulation impedance and accelerated life-testing of neural interfaces *J. Neural Eng.* **15** 066034

Evertsson J et al 2015 The thickness of native oxides on aluminum alloys and single crystals *Appl. Surf. Sci.* **349** 826–32

Jorcin J-B, Orazem M E, Pébère N and Tribollet B 2006 CPE analysis by local electrochemical impedance spectroscopy *Electrochim. Acta* **51** 1473–9

Mazurek P, Vudayagiri S and Skov A L 2019 How to tailor flexible silicone elastomers with mechanical integrity: a tutorial review *Chem. Soc. Rev.* **48** 1448–64

Riggs P, Parker S, Braden M and Kalachandra S 1997 Influence of additives on the water uptake of hydrosilanized silicone rubbers *Biomaterials* **18** 721–6

Shah Idil A 2025 Multi-anchored membranes: a theory of silicone encapsulation of ICs for implantable neuroprostheses *PhD Thesis* University College London
